# Rapid radiation, gene flow, and the origins of chromosomal rearrangements in howler monkey genomes

**DOI:** 10.64898/2026.12.08.772353

**Authors:** Katherine McVay, Bide Chen, Luana Portela, Jeferson Lucas Sousa Freitas, Dashiell J. Massey, Erick Figueroa-Ildefonso, Ellie E Armstrong, Bernard Y Kim, Alcides Pissinatti, Victor Yunes Guimarães, João Valsecchi, Fernando Araujo Perini, Cauê Monticelli, Rodrigo Hidalgo Friciello Teixeira, Lilian Silva Catenacci, Lígia Souza Lima Silveira da Mota, Luiz Lehmann Coutinho, Peter H. Sudmant, Amely Branquinho Martins, Liliana Cortés-Ortiz, Patrícia Domingues de Freitas, Amy Goldberg

## Abstract

Despite the growing availability of genomic data for primates, most genera are represented by a single genome and platyrrhine lineages have been historically underrepresented. This approach limits our understanding of genetic and phenotypic variation; for example, howler monkeys (genus *Alouatta*) display a particularly variable karyotype and occupy an especially wide geographic range for a primate genus. Here, we generated six long-read draft assemblies and short-read whole-genome resequencing data for 88 individuals from four howler lineages, and combined these with published data to elucidate the shared evolutionary history of the genus. Chromosome painting studies have been useful in identifying adjacent chromosome segments; however, they lack a mechanistic interpretation. Instead, we use genomic sequence data to distinguish chromosome fusions from interchromosomal duplications, and find an ancestral fusion that remains below cytogenetic identification thresholds. Further, we found that South American howler species radiated rapidly, resulting in substantial incomplete lineage sorting, as well as gene flow between *A. caraya* and the ancestor of the *A. belzebul* group. Next, we resolved the structure of two duplicated genes tied to diet and color vision, and found that six of 77 males have more than two copies of the opsin gene. Unlike in catarrhines, each howler duplicate carries its own regulatory region. Finally, we quantified the importance of using multiple species per genus to infer genus-wide gene loss and amino acid substitutions. We found that most gene losses inferred from one howler genome do not recur in the others, and that losses recur less consistently than substitutions in four other mammalian clades, emphasizing the need for more comprehensive sampling within genera.

## Introduction

Recent large-scale efforts have dramatically expanded the landscape of primate genomics (Kuderna et al. 2023; Shao et al. 2023), enabling studies of genome structure (Mao et al. 2024; Yoo et al. 2025), selection, and human disease biology (Gao et al. 2023). However, with exceptions such as the apes (Yoo et al. 2025), most comparative analyses prioritize phylogenetic breadth, sampling only one or two species per genus. This approach informs questions on deep evolutionary timescales, but is poorly suited to resolving evolutionary processes that operate within a genus, such as chromosomal rearrangement, introgression, and lineage-specific adaptation. Studying these more recent events requires sampling multiple closely related species and many individuals per species to capture the extent of intrageneric and intraspecific variation. Platyrrhines have been especially understudied, and as a result, some of the most striking genomic variation among primates remains poorly characterized at the sequence level.

Howler monkeys (genus *Alouatta*) exemplify this range of within-genus evolutionary processes. Diploid chromosome numbers vary from 44 to 58 across the genus, some of the most extensive karyotype diversity within Platyrrhini (de Oliveira et al. 2002; Steinberg et al. 2014; Steinberg et al. 2008). Howlers are also the most folivorous platyrrhine, a phenotypic and genetic convergence with catarrhine colobines, both using a duplication of RNASE1 (Milton 1998; Janiak et al. 2019). Similarly, they are the only platyrrhine species with routine trichromacy in both sexes, owing to a duplication of the X-linked opsin gene, convergent with catarrhines (Jacobs et al. 1996; Dulai et al. 1999).

The taxonomy of *Alouatta* has undergone extensive revision, with ongoing debate over species delimitation and the validity of several taxa. Rylands & Mittermeier (2024) recognize 16 taxa within the genus, including 11 monotypic species, although alternative taxonomic arrangements have been proposed based on morphological, cytogenetic, and molecular evidence (e.g., Groves 2001, 2005; Cortés-Ortiz et al. 2015; Povill et al. 2025; Batista et al. 2026). Traditionally, howler monkeys have been classified into species groups or complexes based on morphological similarities and inferred phylogenetic relationships (Hershkovitz 1949; Bonvicino et al. 1995; Gregorin 2006; Cortés-Ortiz et al. 2015). Within the South American lineages, these groupings include the *A. seniculus* group (*A. arctoidea*, *A. nigerrima*, *A. seniculus*, *A. macconnelli*, *A. juara*, *A. puruensis*, and *A. sara*), the *A. belzebul* group (*A. belzebul*, *A. discolor*, and *A.* ululata), and the *A. guariba* and *A. caraya* groups (Gregorin 2006; Cortés-Ortiz et al. 2015; IUCN 2026). For continuity with the original sample identifications, we retain the label *A. discolor* for the Tapajós–Xingu lineage, referred to as *A. tapajozensis* by Batista et al. (2026). We likewise retain the label *A. puruensis*, although Batista et al. (2026) treated *A. puruensis* as a junior synonym of *A. juara*. The genus also includes *A. pigra*, in Mesoamerica, and *A. palliata*, which ranges from southern Mexico to the Pacific lowlands of Colombia, Ecuador and Peru; the latter comprises several geographically differentiated subspecies, although their taxonomic validity remains subject to debate (Cortés-Ortiz et al. 2003, 2015; Ruiz-García et al. 2017; Rylands & Mittermeier 2024).

Building on the recent HiFi genome of *A. macconnelli* (Liu et al. 2026), here we present six de novo long-read assemblies from four howler monkey groups, combined with whole-genome resequencing of 88 individuals. We use these data to reconstruct the history and sequence-level origins of chromosomal rearrangements across the genus, resolve phylogenetic relationships complicated by ancient introgression, and determine the architecture of two phenotypically important tandem gene arrays. Finally, we test how reliably a single genome represents its genus for inference of gene loss and private amino acid substitutions. Most of what is known about these features of the genus comes from methods that cannot resolve them at the sequence level. Chromosome painting shows which human chromosomes are joined in each howler karyotype, but not whether a join is a fusion or a copied segment, or how the break was repaired (de Oliveira et al. 2002; Steinberg et al. 2008, 2014). Similarly, published phylogenies disagree on how the South American species are related (Bonvicino et al. 2001; de Oliveira et al. 2002; Cortés-Ortiz et al. 2003; Povill et al. 2025; Batista et al. 2026; da Silva et al. 2026), and cannot distinguish a rapid radiation from gene flow between species. Finally, the opsin duplication, and a duplicated pancreatic ribonuclease gene (RNASE1) proposed to aid leaf digestion as in colobines (Zhang et al. 2002; Zhang 2006; Janiak et al. 2019), lie in tandem arrays that are hard to assemble (Alkan et al. 2011; Vollger et al. 2019), so their structure in howlers is unknown.

## Results and Discussion

### Genomes and sampling

We generated six de novo genome assemblies using PromethION long-read sequencing and polishing with PacBio HiFi reads. Five of the individuals were wild born. Reference individuals were selected to cover four South American species groups: *A. seniculus* (represented by an *A. puruensis* individual), *A. belzebul* (represented by two *A. discolor* and one *A. ululata* individuals), *A. guariba,* and *A. caraya.* These contig-level assemblies have contig N50 values from 9.8 to 19.8 Mb, L50 values from 44 to 74, and BUSCO completeness of 94.4–95.2% (Methods; SI Appendix, Table S1). We also analyzed the recently published HiFi assembly of *A. macconnelli* (Liu et al. 2026; contig N50: 113 Mb). To assess within-species variation, we performed whole-genome resequencing of 88 individuals from these same four species groups to an average depth of 9.9× (Fig. 1) and analyzed these samples together with previously published samples (Kuderna et al. 2023).

**Fig. 1.**
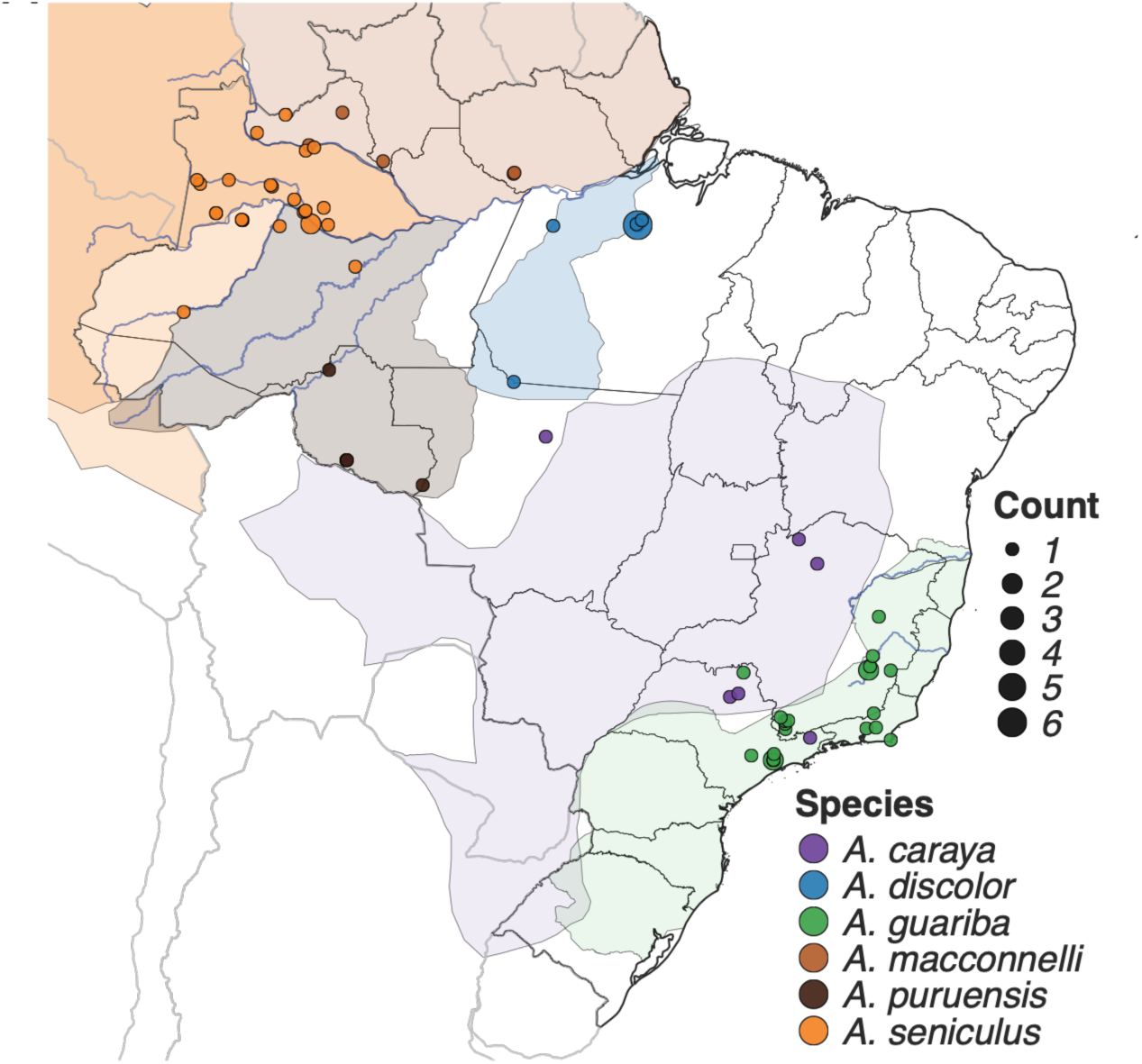
Sampling locations of six *Alouatta* species across South America. Shaded polygons show IUCN species ranges; points mark sequenced individuals, sized by sample count and colored by species.

### Karyotype evolution

Howler diploid chromosome numbers range from 2n = 44 to 58 (Steinberg et al. 2008, 2014), and their chromosome evolution has been inferred from associations between human (HSA) chromosome-painting probes (Consigliere et al. 1996; de Oliveira et al. 2002). However, painting cannot determine whether an association is a fusion, a remnant of an older junction, or a duplication, or whether similar associations in different lineages descend from one rearrangement. We therefore used genomic data to test the presence, origin, and evolution of large structural rearrangements.

We identified genomic associations by aligning each howler monkey genome to the human and marmoset telomere-to-telomere assemblies, looking for single howler monkey contigs that map contiguously to two reference chromosomes (Methods) (Nurk et al. 2022; Hebbar et al. 2026). These are candidates for rearrangements such as chromosomal fusions or larger-scale duplications. We further analyzed twenty-seven of these associations that had a second line of support for the same rearrangement from either a second howler assembly, an outgroup genome, or a cytogenetic report (SI Appendix, Table S2). We classified 13 as rearrangements, including two ancestral eutherian associations, nine fusions, one reciprocal translocation, and the X2 sex-chromosome association, and 14 as duplicated segments (SI Appendix, Table S2; Fig. 2).

**Fig. 2.**
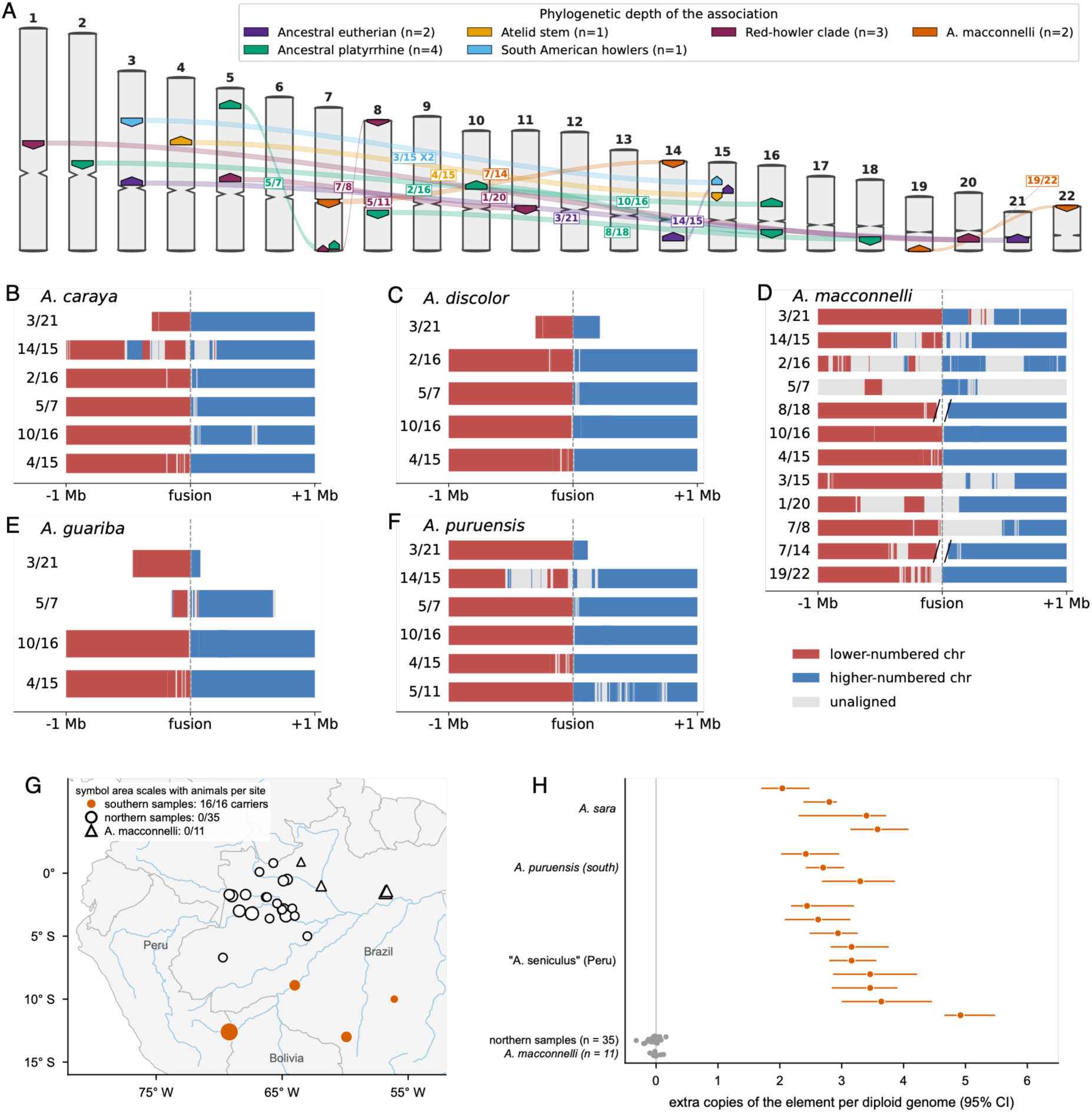
Chromosomal rearrangements and a lineage-specific composite amplification in howler genomes. (A) The 13 rearrangements, drawn on the human chromosomes they join and colored by the node at which each arose. The ideogram is a composite across the *Alouatta* assemblies. (B–F) Sequence support in each assembly, plotting 1 Mb on either side of each junction on the contig that carries it, colored by the human chromosome to which each block aligns. A bar is drawn only where both parental segments are detected on one contig, so the number of bars reflects assembly contiguity, not karyotype. (G) Sampling localities of red howlers screened for the composite amplification. All 16 of the southern samples carry the additional sequence, and it was not detected in any northern sample or in *A. macconnelli*. (H) Extra copies of the amplified sequence per diploid genome in each carrier (median and 95% interval across windows), with non-carriers shown in gray.

### Chromosomal rearrangements

Based on the presence of the rearrangements across 12 primate genomes, including multiple outgroup species, and prior literature (de Oliveira et al. 2012; Stanyon et al. 2008), we placed each rearrangement at the node where it arose on the phylogenetic tree (Fig. 2A). At the platyrrhine root, parsimony reconstructed the same ancestral karyotype as painting: six associations (HSA 2/16, 3/21, 5/7, 8/18, 10/16 and 14/15) and splits of eight human chromosomes (HSA 1, 2, 3, 7, 8, 10, 15 and 16) (Methods) (Neusser et al. 2001; Stanyon et al. 2008). Howler assemblies that share a rearrangement place its junction at the same position (8 of 8 primary junctions assembled in two or more howlers, exact base pair match for 6; Fig. 2B–F; SI Appendix, Table S3).

Specifically, HSA 3/21 and 14/15 are ancestral eutherian associations (Froenicke 2005), split by fission in catarrhines and hominoids respectively, rather than platyrrhine fusions. HSA 2/16, 5/7, 8/18 and 10/16 are ancestral platyrrhine, and 4/15 arose on the atelid stem (Neusser et al. 2001; Stanyon et al. 2008). Six rearrangements arose within *Alouatta*. Five of them are assembled across whole chromosome arms only in *A. macconnelli*. We dated them incorporating published painting records across our phylogeny. We inferred that HSA 1/20 and 7/8 arose in the red howlers, HSA 19/22 and 7/14 in *A. macconnelli*, and HSA 3/15 (the X2 sex chromosome) in the South American howlers (Consigliere et al. 1996; de Oliveira et al. 2002). The sixth rearrangement, HSA 5/11, is a reciprocal translocation present in *A. puruensis* but not *A. macconnelli* and painted in *A. arctoidea* and *A. sara*, so it arose within the *A. seniculus* group after *A. macconnelli* diverged.

We next compared our sequence-based inference of association with prior cytogenetic painting reports. Cytogenetic painting and sequence agree where they interrogate the same events, yet they differ in resolution, leading us to reinterpret multiple previously published associations. The *A. macconnelli* assembly detected 20 of the 23 associations previously painted in that species (SI Appendix, Fig. S1) (de Oliveira et al. 2002; Steinberg et al. 2014), using the highly contiguous assembly of Liu et al. (2026). Two painting studies of *A. caraya* agree on 11 associations (Steinberg et al. 2014; Fan et al. 2015). Our *A. caraya* assembly recovered five of them (HSA 3/21, 4/15, 5/7, 10/16, 14/15). Of the other six, two were found only in *A. macconnelli* (HSA 3/15, 8/18), two are only small duplicated segments, and two were not detected (de Oliveira et al. 2002; Stanyon et al. 2011).

Notably, HSA 2/16 was not detected by chromosome painting in howler and owl monkeys, which was scored as loss of the shared platyrrhine association (de Oliveira et al. 2012). However, in every howler assembly the contig containing 16q starts with about 1.5–1.6 Mb of chromosome 2 sequence, and 16q begins at the same position as in *Saimiri*, *Aotus* and *Pithecia*. That is, we identified a historical fusion shared with other platyrrhines followed by a howler-specific fission nearby, making the association length below painting thresholds of ∼3–10 Mb (de Oliveira et al. 2012; Wienberg & Stanyon 1998). The fission junction is identical in all seven howler assemblies and absent from every outgroup, which retain the ancestral association, suggesting the fission occurred on the *Alouatta* stem (Fig. 2A).

We leveraged the inferred associations across outgroups and howlers to study the evolutionary history of ancient fusion events previously reported in the literature at the sequence level to understand mechanisms generating karyotype variation in platyrrhines. Often, shared prior fusion sites show remodeling and lineage-specific further structural change. For example, we inferred that the ancestral platyrrhine HSA 5/7 fusion joined chromosome ends. *Aotus* places the terminal megabase of 5q within 12–17 kb of the first megabase of 7p. In marmosets, the junction has become the chromosome 2 centromere, 2.6 Mb of duplicated sequence and alpha satellite without a telomeric array (Hebbar et al. 2026). The ancestral HSA 5/7 chromosome was also rearranged in each family. In atelids, an inversion breaks HSA 5 at the same position (160.87 Mb) in *Ateles* and every howler, so it probably occurred once, in their common ancestor; painting had detected it only indirectly, from a shift in centromere position (de Oliveira et al. 2005). Cebids and *Pithecia* also carry inversions of this chromosome, but their HSA 5 breaks lie elsewhere (157.57 and 150.6 Mb), most simply explained by independent inversions. The same chromosome carries one of the two oldest duplicated segments (SI Appendix, Table S2), a block at HSA 5 position 157.66 Mb, shared by *Ateles* and every howler, that contains a 46 kb copy of an HSA 1 arm end. Only the *A. puruensis* assembly attaches the HSA 1 segment to this block, and no reads span that attachment, while the other four assemblies show HSA 5 unbroken here. We therefore list it as a possible rearrangement but do not count it.

Similarly, HSA 10/16 chromosome shows repeated evolution in three platyrrhine families (de Oliveira et al. 2012; Dumas & Mazzoleni 2017). In marmosets, the arm boundary established by painting is the centromere (Richard et al. 2000). Every HSA 10/16 breakpoint detected in howlers instead derives from a later 36 Mb inversion, read directly as two base-pair junctions identical in all seven howler assemblies, so the derived form is an inversion, not the centromere repositioning that arm ratios cannot exclude (Chiatante et al. 2017).

Origin and sharing of these arrangements have implications for inferred phylogenies. Pitheciids carry a similar alternating arrangement, previously proposed to unite them with atelids if the breakpoints were identical (de Oliveira et al. 2012; Dumas & Mazzoleni 2017). However, we found that the breakpoints are not shared. The *Pithecia* and atelid breakpoints lie approximately 50 kb apart on HSA 10, where the *Pithecia* junction holds a 4.7 kb copy spanning the atelid breakpoint, and 1.2 Mb apart on HSA 16. In comparison, within Atelidae the same ends agree to 14 bp and 0 bp despite 13–20 Myr of divergence (Perelman et al. 2011; dos Reis et al. 2018; Kumar et al. 2022). Therefore, these offsets may indicate independent events in *Pithecia* and atelids, and HSA 10/16 alone does not support an Atelidae-Pitheciidae grouping as a clade.

### Junction architecture and rearrangement mechanisms

We next considered the sequence at the junctions between the two associated chromosomes to infer potential rearrangement mechanisms. Resolved junctions showed two architectures: simple joins with at most a few inserted base pairs, and kilobase-scale insertions (SI Appendix, Table S3). The 13 rearrangements have 18 junctions. Ten were assembled in at least one howler genome, and seven of these could be resolved to the base pair. Four of the seven are simple joins with at most a few inserted bases, including both products of the HSA 5/11 translocation in A. puruensis, and one end each of the HSA 10/16 and 5/7 inversions (exact breakpoints in SI Appendix, Table S3). They carry no shared repeat, telomeric array (Mudry et al. 2007) or excess microhomology (Ruiz-Herrera et al. 2008). The other three base pair-level resolved rearrangements hold kilobase-scale insertions. First, HSA 4/15 contained a ∼2 kb insertion containing a 478 bp copy of nearby sequence next to a LINE-1 element. Second, HSA 10/16 contained 14 kb of a provirus and other transposable elements. Finally, HSA 2/16 contained a unit of pericentromeric sequence.

Next, combining the contiguity of the published *A. macconnelli* assembly (Liu et al. 2026) with painting data, we reconstructed its karyotype (SI Appendix, Fig. S2). Combined with painting, the reconstructed karyotype, 21 autosome pairs plus X1 and X2 (2n = 46), matches the reported number aside from one to three microchromosomes (2n = 47–49; Steinberg et al. 2014), which assemblies routinely miss (Sassi et al. 2026). Starting from the atelid ancestor (2n = 62), 12 fusions and four fissions account for the A. macconnelli number (2n = 46) (de Oliveira et al. 2002; de Oliveira et al. 2005).

Species-level joins that can be typed are mostly end-to-end or tandem, with one centric pair and two interior joins (HSA 1/20 and 3/15). All four fissions identified within *Alouatta* (one on the stem, three in *A. macconnelli*) broke within 1.5 Mb of an existing centromere; the HSA 19 split is seen in only one assembly. In contrast, the five older fissions on the atelid stem lie 11–91 Mb from the centromere in marmoset. This pattern is consistent with rapid centromere repositioning in primates (Ventura et al. 2007; Rocchi et al. 2012).

### Duplications

Finally, unlike cytogenetics, sequence analysis can also help differentiate chromosomal fusions from interchromosomal duplications based on whether the joined segment is still present at its original location. When the smaller joined segment contributed less than 2 Mb of aligned sequence, the same assembly usually also carried it at its original location (19 of 28 instances), which we identify as a duplication. Conversely, larger segments never had original sequence remaining (0 of 12). Fourteen copied segments had a second line of support, either another howler assembly, an outgroup genome, or a painting report. Thirteen are 118–274 kb long and one (HSA 1/5) is 46 kb.

All but two duplications (HSA 1/5 and 3/12, shared with *Ateles*) arose within genus *Alouatta*, from sequence that is single-copy in marmoset rather than from the duplicon families that seed most ape duplications (Jiang et al. 2007), though this is biased by our ability to detect regions in euchromatin (Bailey & Eichler 2006). All are below painting resolution, although painting has reported associations between the same chromosome pairs for two of them (HSA 1/5, 4/11). Each copy was present in every sample of the species carrying it that we could test (98 samples from four species with population data), except HSA 8/10, which ranged among *A. caraya* samples from absent in one to about twice the usual depth (SI Appendix, Supplementary Text). Most duplicated genes carry frameshifts or premature stop codons, but some copies retain intact open reading frames, such as *ZNF621* in all seven assemblies (SI Appendix, Table S4).

The duplicated segments were usually not joined cleanly. Of 58 distinct junctions of the copied segments, 19 (33%) contain a short inserted copy of sequence from nearby or elsewhere in the genome (a templated insertion), and only 4 (7%) are clean, blunt joins, compared with 6–14% and 41–50% in simulated random joins. Templated insertions are consistent with template switching during replication (Lee et al. 2007; Hastings et al. 2009), and blunt joins with end-joining. Thus, the junctions we could resolve are consistent with homology-independent repair rather than recombination between duplicated sequences. However, because junctions flanked by long homologous sequence are the hardest to assemble, the junctions we resolved are likely biased toward joins without homology, and rearrangements arising by non-allelic homologous recombination may be among those we could not resolve (Stankiewicz & Lupski 2002).

### A lineage-specific composite amplification in southern red howlers

One of the defining karyotype features of certain howler lineages is microchromosomes, small supernumerary (B) chromosomes present in variable numbers (Yunis et al. 1976; Lima & Seuánez 1991). We therefore screened our assemblies and population samples for amplified sequences that may indicate the presence of microchromosomes.

One red howler (*A. seniculus* group) lineage carries extra sequence that no other sampled howler has. Long reads from the *A. puruensis* 2397 sample showed 16.6 Mb of reference sequence in extra copies. Population screening identified an ∼8.4 Mb component of this sequence, homologous to at least eight human chromosomes, in all 16 samples of a southern lineage (samples labeled *A. sara*, southern *A. puruensis* and *A. seniculus* from Madre de Dios, Peru), though in none of 35 northern *seniculus*-group samples or 11 *A. macconnelli* (Fig. 2G, H). Carriers have 2.0–4.9 extra copies of this component, adding 17–41 Mb per diploid genome (about 30 Mb in 2397), and 56 of the 58 junctions involving it were found in no other genome examined.

The location of this sequence within the genome is unresolved. We found no junction joining it to unique chromosomal sequence, but the copies do not assemble into a single molecule, so an amplification at a chromosome end or in heterochromatin and a supernumerary chromosome both remain possible (Makunin et al. 2016; Vujošević et al. 2018; Sassi et al. 2026). Three *A. sara* rescued from the lower Purus basin near Rio Branco, Acre, carried five (two females) or seven (one male) B chromosomes in conventional karyotypes (Povill et al. 2023). This southern lineage appears to correspond to a red howler lineage that was recently delimited from genome-wide data (Batista et al. 2026). About 8.4 Mb of sequence in extra copies (17–41 Mb per diploid genome) thus distinguishes this lineage from all other sampled red howlers, providing a structural character not used in those analyses. The amplified sequence overlaps 61 genes, 19 of them in the southern-only component, with no significant functional enrichment and none of the genes found repeatedly on other mammalian B chromosomes (SI Appendix, Table S5).

### Phylogenomics and gene flow

Morphological and genetic studies of genus *Alouatta* have produced multiple conflicting phylogenies (Bonvicino et al. 2001; Cortés-Ortiz et al. 2003). To estimate the species tree, we first inferred gene trees for 10,374 single-copy loci, using the short-read resequencing dataset (with multiple individuals per species) in addition to the six genome assemblies. The species tree, estimated with ASTRAL-IV (Methods), places the *A. belzebul* complex as sister to a clade of *A. caraya* and the *seniculus* group (*A. puruensis*, *A. seniculus*, and *A. macconnelli*), with *A. guariba* as the outgroup, although these three lineages diverged rapidly, producing substantial gene tree discordance (Zhang, Nielsen & Mirarab 2025; Zhang & Mirarab 2022). We recovered the same tree topology when including the previously published draft genome for a Mesoamerican howler monkey, *A. palliata* (n=7,818 gene trees), which is a sister group to the South American howler monkeys we sequenced (Fig. 3A) (Zoonomia Consortium 2020). This species tree differs from some previous reports using mitochondrial and multilocus data, which have grouped *A. discolor* with *A. guariba* (Bonvicino et al. 2001; Cortés-Ortiz et al. 2003; Steinberg et al. 2014; da Silva et al. 2026). In our gene trees, this is the least frequent of the three resolutions (28% of quartets, against 39% for the species tree and 33% for *A. guariba* with *A. caraya* and the *seniculus* group).

**Fig. 3.**
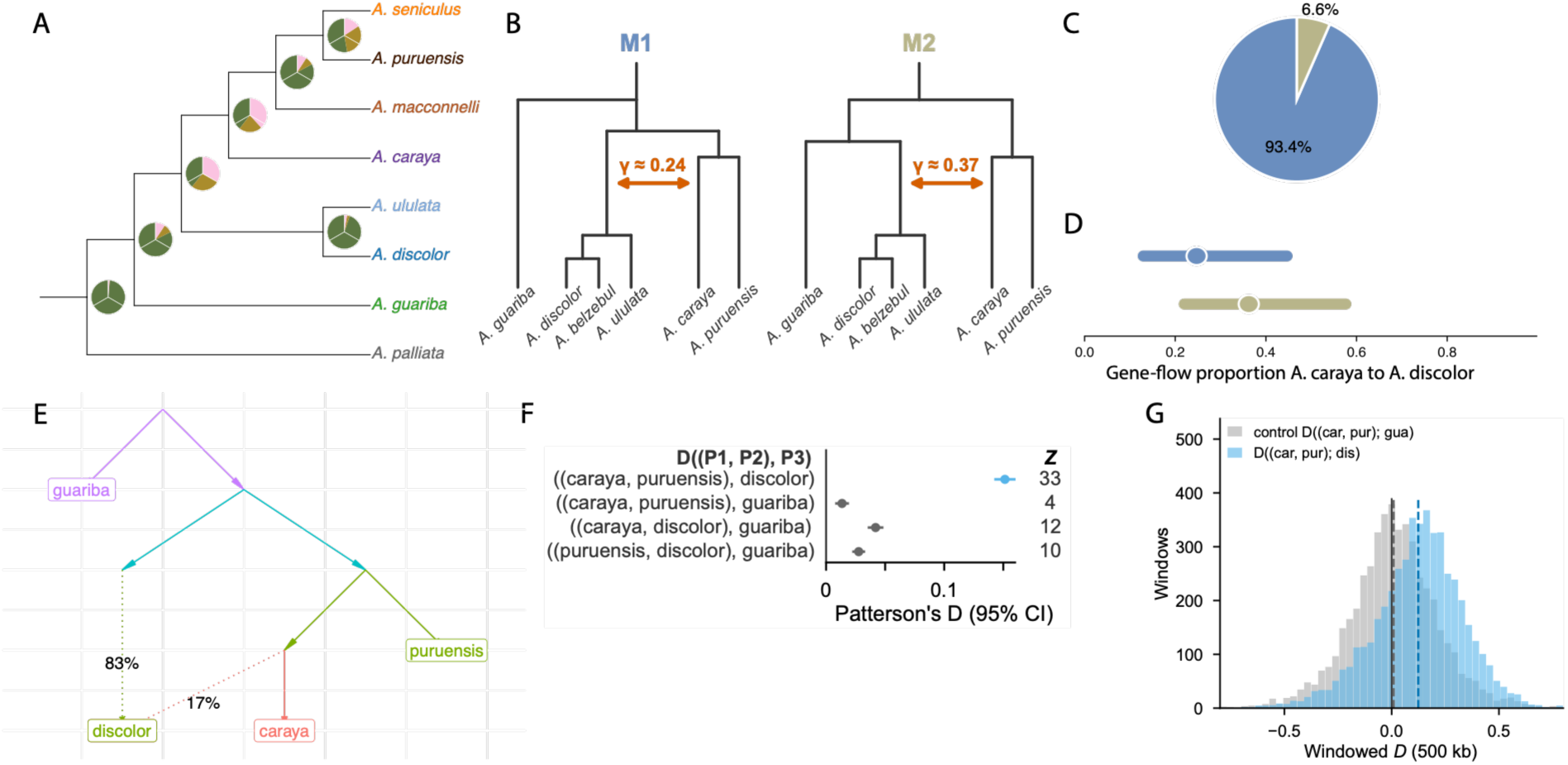
Phylogenomics of *Alouatta*, including ancient gene flow between *A. caraya* and the ancestor of the *A. belzebul* group. (A) ASTRAL-IV species tree from 7,818 gene trees; pie charts show quartet support for the species tree in dark green, the next most common gene tree in pink, and all other gene trees in brown. (B) The two phylogenies compared by approximate Bayesian computation, each with a pulse of gene flow between *A. caraya* and the stem of the *A. belzebul* group; γ, posterior median admixture proportion. (C) Posterior probabilities of the two backbones. (D) Posterior median and interquartile range of γ under each backbone. (E) qpGraph admixture graph. The reversed admixture edge fits equally well, so the direction of gene flow is not resolved. (F) Patterson’s D for every population trio consistent with the species tree, with 95% confidence intervals and Z scores. (G) D in 500-kb windows for the *caraya*–*discolor* test (blue) and the comparison D((caraya, seniculus); guariba) (gray).

Although ASTRAL-IV assigned a local posterior probability of 1.0 at each node, we found support for *A. caraya* being sister to either the *seniculus* group or the *A. belzebul* complex (39.6% and 38.2% of quartets in the 7,818 gene trees that include *A. palliata*; Fig. 3A; SI Appendix, Fig. S3 A and B) (Sayyari & Mirarab 2016). This pervasive discordance could be due to incomplete lineage sorting (ILS) arising from rapid species radiation; the internal branch separating these species is only 0.10 coalescent units, among the shortest in the tree (Maddison 1997; Degnan & Rosenberg 2009). Alternatively, it could be the result of gene flow. Therefore, we tested the hypothesis that post-speciation gene flow occurred between *A. caraya* and the *A. belzebul* species complex.

Multiple analyses supported gene flow over ILS alone (Fig. 3). First, D-statistics on the population data supported significant excess allele sharing between *A. caraya* and *A. discolor* (Fig. 3F-G; D((*A. caraya*, *seniculus* group); *A. discolor*) = 0.15, Z = 33, where positive D indicates excess allele sharing between the first and third taxa; SI Appendix, Fig. S3C) (Green et al. 2010; Durand et al. 2011). There was also potential support for a smaller excess shared by *A. guariba* with *A. caraya* and the *seniculus* group, assigned by f-branch (Malinsky et al. 2018) to their ancestral branch (f = 0.023). *A. discolor* and *A. ululata* share the excess equally (D = 0.15 for each, Z ≈ 32; D between them −0.01, Z = −2.6), as does the second *A. discolor* assembly. The gene flow therefore probably happened before the A. belzebul complex split. A five-species test (D-FOIL; Pease and Hahn 2015) placed the exchange on the stem of the complex rather than with any single species (DFO = 0.095, DIL = 0.096, Z = 31; DFI and DOL near zero), but could not tell its direction. Second, the discordant-count and branch-length tests (DCT/BLT, Suvorov et al. 2022) rejected ILS alone; of 10,374 gene trees rooted with *A. guariba*, 38.9% supported ((*A. caraya*, *A. discolor*), *A. seniculus*) against 21.4% for ((*A. discolor*, *A. seniculus*), *A. caraya*) (p < 10⁻¹⁰), and *caraya*-*discolor* discordant gene trees had shorter external branches (branch-length test, p = 0.005) and 73% longer internal branches (median; p < 10⁻¹⁰). Third, approximate Bayesian computation over both proposed phylogenetic models rejected models without gene flow (Fig. 3B-D) and placed the pulse on the stem of the complex but did not resolve its direction; one-way and reciprocal gene flow were not differentiable (Methods). An admixture graph fitted with qpGraph likewise required a caraya–discolor edge (9–17% of ancestry across fits; Fig. 3E); qpGraph must draw the edge in one direction, but the reversed edge fits equally well.

In sum, our results support a rapid radiation of South American howler monkeys, with post-divergence gene flow between *A. caraya* and the ancestor of the *A. belzebul* group, consistent with natural hybridization documented between other howler species (Aguiar et al. 2007; Cortés-Ortiz et al. 2015).

### Phenotypically relevant tandem gene arrays resolved by long reads

Despite their importance for multiple primate phenotypic traits, tandem duplications remain difficult to study using most available genomic datasets for primates (Alkan et al. 2011; Vollger et al. 2019). Howler monkeys contain two classic primate tandem duplications: (1) pancreatic ribonuclease as a likely adaptation to folivory, and (2) the X-linked L/M opsin for routine trichromacy of both sexes (Janiak et al. 2019; Jacobs et al. 1996). In catarrhine L/M opsins, the two gene types are known to be homogenized by gene conversion except near the spectral-tuning sites (Ibbotson et al. 1992; Deeb et al. 1994; Zhou & Li 1996). For RNASE1, however, the role of gene conversion is disputed: it was inferred for colobines by Schienman et al. (2006) and Zhang (2006) but not detected by Yu et al. (2010), and it remained untested in howlers, for which only PCR amplicons of the two copies were available (Janiak et al. 2019). Because duplicated copies are nearly identical, these loci typically collapse in standard assemblies and short-read resequencing data. Using long-read sequencing, we resolved the origin and evolution of both gene arrays.

### Tandem duplication and convergent adaptation of RNase1

Perhaps the most extensively studied molecular adaptation to folivory in primates is the duplication and functional divergence of the pancreatic ribonuclease gene (RNASE1), which has occurred independently in howler monkeys and colobines (Zhang et al. 2002; Zhang 2006; Janiak et al. 2019). In both lineages, one copy, termed RNASE1B, has acquired parallel amino acid substitutions that reduce the protein’s isoelectric point and net positive charge, consistent with a shift from the ancestral immunological function to a derived role in digesting microbial RNA produced during fermentation (Zhang 2003; Zhang 2006; Janiak et al. 2019).

Although Janiak et al. (2019) demonstrated that howler monkeys have two copies of RNASE1 with the same parallel mutations as colobines, their PCR-amplicon and linked-read data could not resolve the genomic architecture and timing of the event. For example, in colobines, whether the duplication occurred once or independently in African and Asian lineages has been debated (Zhang 2006; Schienman et al. 2006; Xu et al. 2009; Zhang 2009; Yu et al. 2010). We tested the analogous question in howler monkeys using long reads.

We first confirmed Janiak et al. (2019)’s observation that the duplicated RNASE1B in howler monkeys shares three identical amino acid substitutions with colobine RNASE1B. All howler genomes tested have two copies of RNASE1, with one copy containing all three canonical mutations associated with folivory (R4Q, K6E, R39W, mature-peptide numbering). The substitutions replace positively charged residues with neutral or negatively charged ones, reducing the isoelectric point of the protein. In colobines, the charge-reduced RNASE1B is most active at the lower pH of the foregut (Zhang et al. 2002). The howler substitutions are consistent with a comparable shift, although howlers are instead hindgut fermenters and this hypothesis has not been tested biochemically in howlers.

Next, we reconstructed the genomic architecture of the duplications in both howlers and colobines. Whereas only RNASE1 was duplicated in colobines, the howler duplication encompasses both RNASE1 and the neighboring gene RNASE6. The ancestral RNASE6(+)-RNASE1(-) locus underwent a direct tandem duplication, yielding a four-gene cluster present in all howler genomes and absent from the spider monkey *Ateles*, which carries one copy of each gene (Fig. 4A; SI Appendix, Fig. S4). We found an additional inversion internal to the duplication in all long-read howler assemblies except for *A. guariba*. This inversion, which reverses the orientation of RNASE6 and RNASE1 in the proximal unit (a 12.7 kb block) and deletes 5.2 kb and 3.35 kb at its two ends (8.6 kb in total), is flanked by identical junction sequences, suggesting it arose once. Under our species tree, it arose after the *A. guariba* lineage diverged, although sorting of an ancestral polymorphism cannot be excluded because the branch joining the belzebul complex to the caraya/seniculus clade is short (0.09 coalescent units; SI Appendix), even though the polytomy test rejects a true trifurcation. Long reads from each sample’s own library span both inversion junctions in *A. puruensis*, *A. discolor* and *A. caraya*, and the direct-tandem junctions in *A. guariba*, confirming that neither arrangement is an artifact of de novo assembly. Consistent with the direct tandem repeat in *A. guariba* being ancestral, short-read sequencing of an outgroup, the Mesoamerican *A. palliata*, was not consistent with an inversion (no read pairs spanning inversion junctions; retention of the 4.8 kb segment deleted in other howlers).

**Fig. 4.**
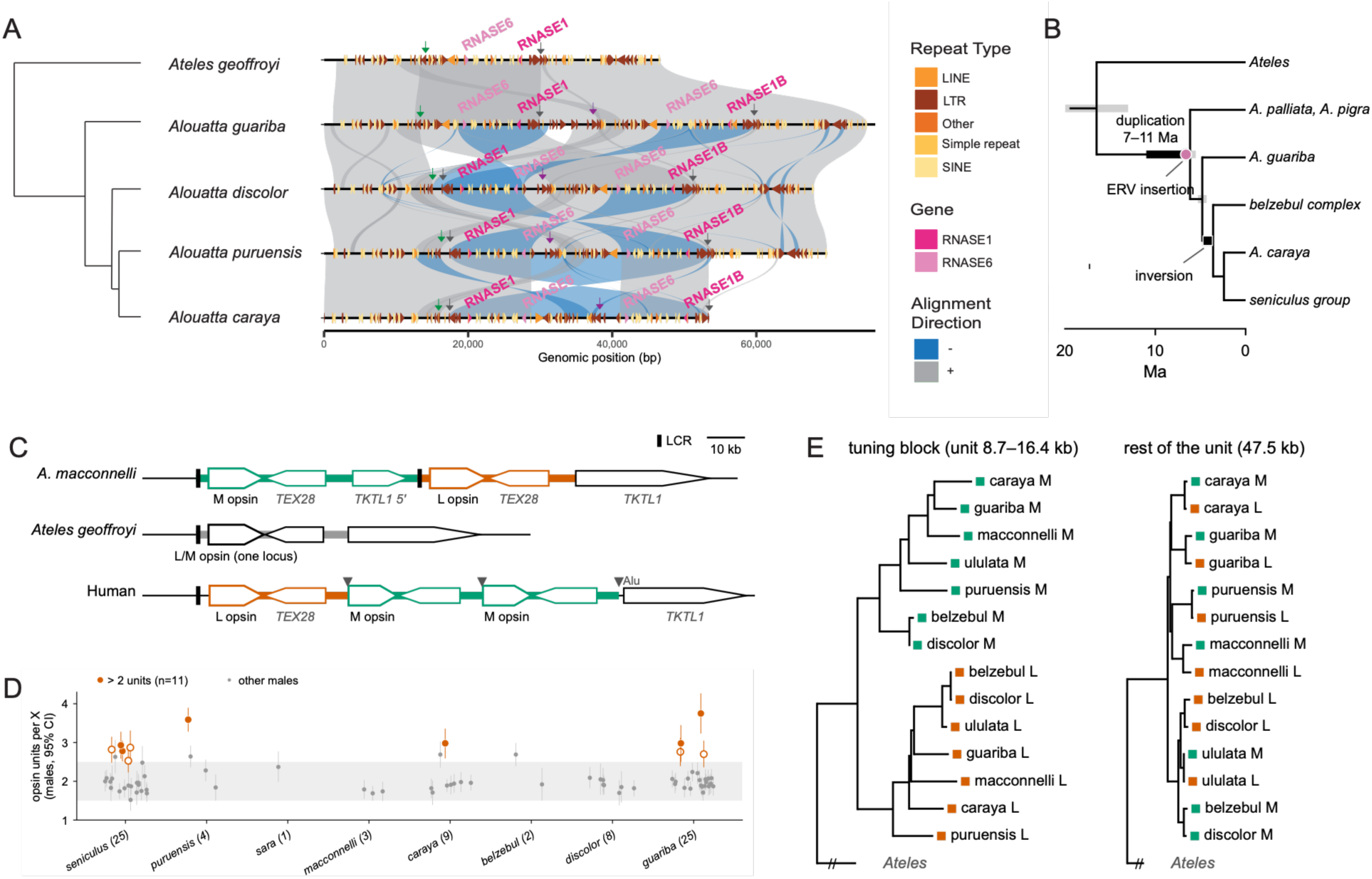
Tandem gene arrays resolved by long reads. (A) The RNASE6–RNASE1 region in *Ateles* and four howlers shows a direct tandem duplication shared by all howlers, followed by an inversion of one unit, which, under the species tree, arose after *A. guariba* diverged. (B) The duplication, ERV insertion and inversion placed on the species tree. (C) The L/M opsin array in *A. macconnelli*, the single-copy locus of *Ateles* and the human array; howler units carry their own locus control region (LCR), unlike the human array. (D) Opsin units per X chromosome in 77 males estimated from read depth; filled circles mark males well-supported to carry more than two units and open circles additional candidates with mixed support. (E) Gene trees of the M and L copies: across the spectral-tuning block, copies group by opsin type, and across the rest of the unit, by sample, as expected under gene conversion.

Shared breakpoints of the duplication across *Alouatta* support a single origin in the genus. Annotation of the breakpoint regions using RepeatMasker showed that the duplication junction joins the interior of an MER89 element (an ERV1-class LTR retrotransposon) to the 3’ end of an L1 element, with no inserted sequence and no more overlap between the two sides than expected by chance; the parental sequences share no homology, which excludes non-allelic homologous recombination. Such blunt joins are typical of non-homologous end joining, although replication-based repair cannot be excluded from a single junction (Storer et al. 2021; Stankiewicz & Lupski 2002; Hastings et al. 2009). In further support of a single origin of the duplication, an 8 kb endogenous retrovirus, whose 3’ LTR is the element AloPal-5.2062, inserted into the proximal unit after the duplication. This insertion is shared by all seven howler genomes with low divergence from its consensus (1.8–2.6%) and is absent from *Ateles* outgroups. Together with the presence of both copies in Mesoamerican *A. palliata* and *A. pigra* (Janiak et al. 2019), it supports a single ancestral duplication that predates the *Alouatta* radiation.

We also found that the two howler copies have undergone substantial gene conversion (Chen et al. 2007; Teshima & Innan 2004). Paralog divergence along the duplicated unit fell from 1.8–3.8% in the flanking sequence of the duplicated unit (the background) to 0.1–0.5% across about 1 kb centered on RNASE6, in every howler genome and including at synonymous sites, consistent with gene conversion. RNASE1, about 7 kb away, is mostly as divergent as the background: only a short stretch at its 3’ end is homogenized (0.7%), whereas its 5’ half, which carries the three charge-altering substitutions, is as divergent as the flanking sequence. All paralog-fixed differences between RNASE1A and RNASE1B (six substitutions and a one-codon indel) lie within precursor codons 32–67 (mature residues 4–39) and include the three charge-altering substitutions. RNASE6 copies group by genome in *A. guariba*, *A. macconnelli* and *A. puruensis*, so conversion continued after these lineages split. These patterns support recurrent gene conversion with retention of paralog-specific functional differences, consistent with selection maintaining specialization, as proposed for colobine RNASE1/1B (Schienman et al. 2006; Zhang 2006). Both RNASE6 copies are intact in every howler genome and homogenized by conversion; the multiple copies could be maintained by selection on dosage or neutrally.

Finally, we estimated the date of the RNASE1 duplication in howler monkeys. Given the evidence for a shared origin, the duplication postdates the split from *Ateles*, which carries one copy, and predates the split between Mesoamerican and South American howlers, both of which carry two copies (Janiak et al. 2019). To estimate the age of the duplication, we considered nucleotide divergence in 500-bp windows surrounding the duplication. Considering only windows with low evidence for gene conversion (8/27 windows), we estimated that divergence between the copies was ∼0.56 (95% CI 0.46–0.66) of the howler–*Ateles* divergence, placing the duplication at roughly 7–11 Ma (Fig. 4B), assuming an *Ateles*–*Alouatta* split of 13–20 Ma (Perelman et al. 2011; dos Reis et al. 2018; Kumar et al. 2022).

### The L/M opsin array and its variation in copy number

Routine trichromacy relies on duplication of the X-linked L/M opsin gene and has evolved independently in catarrhines and howler monkeys. Howler monkeys are the only platyrrhines in which both sexes carry separate L and M opsin genes (Jacobs et al. 1996), but the howler duplication has been studied only by PCR, and its structure and subsequent evolution have not been resolved (Kainz et al. 1998; Dulai et al. 1999).

The *A. macconnelli* assembly (Liu et al. 2026) resolved the array as two head-to-tail units of 61.2 and 61.6 kb, the first carrying the M opsin and the second the L opsin (Fig. 4C; SI Appendix, Fig. S5). Each unit contains the locus control region, the opsin gene, TEX28, and the first six exons of TKTL1 (Dulai et al. 1999; Silveira et al. 2014). In contrast, *Ateles* and marmoset carry a single copy (in *Ateles*, a 60.1 kb segment homologous to one howler unit). The duplication junction in howler monkeys joins unique sequence upstream of the opsin gene to an L1 element in TKTL1 with no inserted sequence and no more overlap between the two sides than expected by chance; such blunt joins are typical of non-homologous end joining, although replication-based repair cannot be excluded from a single junction. The identical junction was present in reads of the Mesoamerican *A. palliata* and of all South American howler species tested, and absent from *Ateles* and marmoset, so we suggest that the duplication occurred once on the *Alouatta* stem.

Our draft assemblies collapse the array to a single unit, so we analyzed reads directly, in addition to the higher-quality *A. macconnelli* genome. Likewise, in a broader set of primate assemblies, we found that most primate assemblies not built from HiFi or telomere-to-telomere data also collapse the region (only 2 of 24 resolve both copies, against 14 of 14 T2T, HiFi or clone-based assemblies; SI Appendix, Fig. S6), usually without any visible gap, and the single surviving gene sometimes mixes L-type and M-type residues at the tuning sites (3 of 18 assemblies that retain a single gene).

Similar to the RNASE1 duplication, we found extensive gene conversion with islands of divergence at putatively functional sites. In trees built from the M and L copies separated in each sample’s long reads, the tuning block (intron 1 to exon 5) grouped sequences by L/M type, whereas sequences across the rest of the unit clustered by sample (Fig. 4E). One exception was the tree for the two *A. discolor* samples, whose near-identical copies paired across the two samples by type, as expected for two samples of one species. The type-grouped block ended at codon 285, the last tuning site at which L and M differ, in every species. These patterns support recurrent gene conversion with retention of the L/M difference at the tuning sites (Ibbotson et al. 1992; Deeb et al. 1994; Zhou and Li 1996; Winderickx et al. 1993), as observed for the RNASE1 charge sites.

The catarrhine and howler duplications differ in structure. The human unit, for instance, is 38.4 kb long, carries neither the locus control region nor TKTL1, ends in Alu elements, and shares no breakpoint with the howler unit (Vollrath et al. 1988; Nathans et al. 1986a; Dulai et al. 1999). Further, the catarrhine arrays begin with the L gene rather than the M gene (Vollrath et al. 1988; Nathans et al. 1986b). In humans, extra copies within a species are usually copies of the later gene in the array, mostly M (Nathans et al. 1986b; Drummond-Borg et al. 1989; Neitz and Neitz 1995; Sjoberg et al. 1998). Howler L and M copies differ at the three principal tuning sites, 180, 277 and 285, by the same residues as the catarrhine genes (Neitz et al. 1991), and both arrays are homogenized outside these sites (Ibbotson et al. 1992; Deeb et al. 1994). Conversion has homogenized the units too recently (0.1–1.4 Ma in different lineages) for copy divergence to date the duplication, but the shared junction places it on the *Alouatta* stem, between the *Ateles* split (13–20 Ma) and the Mesoamerican-South American split (5.5–6.8 Ma; Cortés-Ortiz et al. 2003; Kuderna et al. 2023).

Interestingly, because each howler unit carries its own regulatory region (Dulai et al. 1999), the proposed human pattern that only the first two genes of an array are expressed (Winderickx et al. 1992; Hayashi et al. 1999; but see Sjoberg et al. 1998) may not apply (Wang et al. 1992; Smallwood et al. 2002). Therefore, we further tested for within-species copy number variation, which has been reported in humans and several catarrhines (Drummond-Borg et al. 1989; Ibbotson et al. 1992; Neitz and Neitz 1995; Onishi et al. 2002). We estimated opsin copy number in 151 samples, 38 of them published by Batista et al. (2026) (SI Appendix). Six of the 77 males (8%; 95% CI 3–16%) have three or four copies on their single X chromosome: estimates of 2.8–3.8 copies, each with a lower 95% bound above 2.5. Each of the six also has at least one additional line of support from an excess of reads spanning the junction between copies, an excess of L over M reads, or copy-specific variants. They come from four species: *A. puruensis* (n=1), *A. seniculus* (n=2), *A. guariba* (n=2), and *A. caraya* (n=1) (Fig. 4D). As in humans, the extra copies are of the later gene in the array, but here that gene is L (long-wavelength): L reads outnumber M reads in all six males, significantly in five. Two copies remain the usual state in every species, and no howler X had only one. Without long reads spanning the entire array, these counts await confirmation by droplet digital PCR or targeted long read sequencing.

Together, the RNASE1 and opsin examples suggest that convergent duplications in catarrhines and howlers, which took different structural routes, have retained the same functional differences despite ongoing gene conversion.

### Robustness of gene loss and private mutation inference from a single reference genome

Comparative studies of primate phenotypes often rely on a single reference genome per genus, potentially missing within-genus variation and misidentifying evolutionary events that are either too young to be shared genus-wide or too ancient to be genus-specific (Sharma et al. 2018; Hecker et al. 2019). Specifically, lineage-specific gene losses, gene-family expansions, and amino acid substitutions are routinely inferred from a single assembled genome, and such calls can be artifacts (Albalat & Canestro 2016; Sharma et al. 2018). Gene absences seen in one species are more than ten times more often false than absences shared with relatives (Deutekom et al. 2019), and older assemblies produce many false losses and gains (Rhie et al. 2021; Kim et al. 2022; Ko et al. 2022). We asked what fraction of the variation discovered in one howler assembly is shared across the genus, and whether unshared calls represent assembly errors or true biological differences among individuals. (The *A. caraya* assembly was excluded from this analysis because of an excess of frameshifts; see Methods.)

We identified a mean of ∼680 candidate gene losses (174 to 996; Fig. 5A), 120 genes with extra copies, and ∼59,000 amino acid substitutions relative to the outgroup for each howler assembly. While substitutions tended to be shared across assemblies—81% of substitutions were found in a second assembly and 75% in all five—gene losses and expansions were not. Specifically, only 25% of gene losses were found in a second assembly and 11% in all five. Likewise, 50% of expansions were found in a second assembly and only 20% in all five (Fig. 5C-E).

**Fig. 5.**
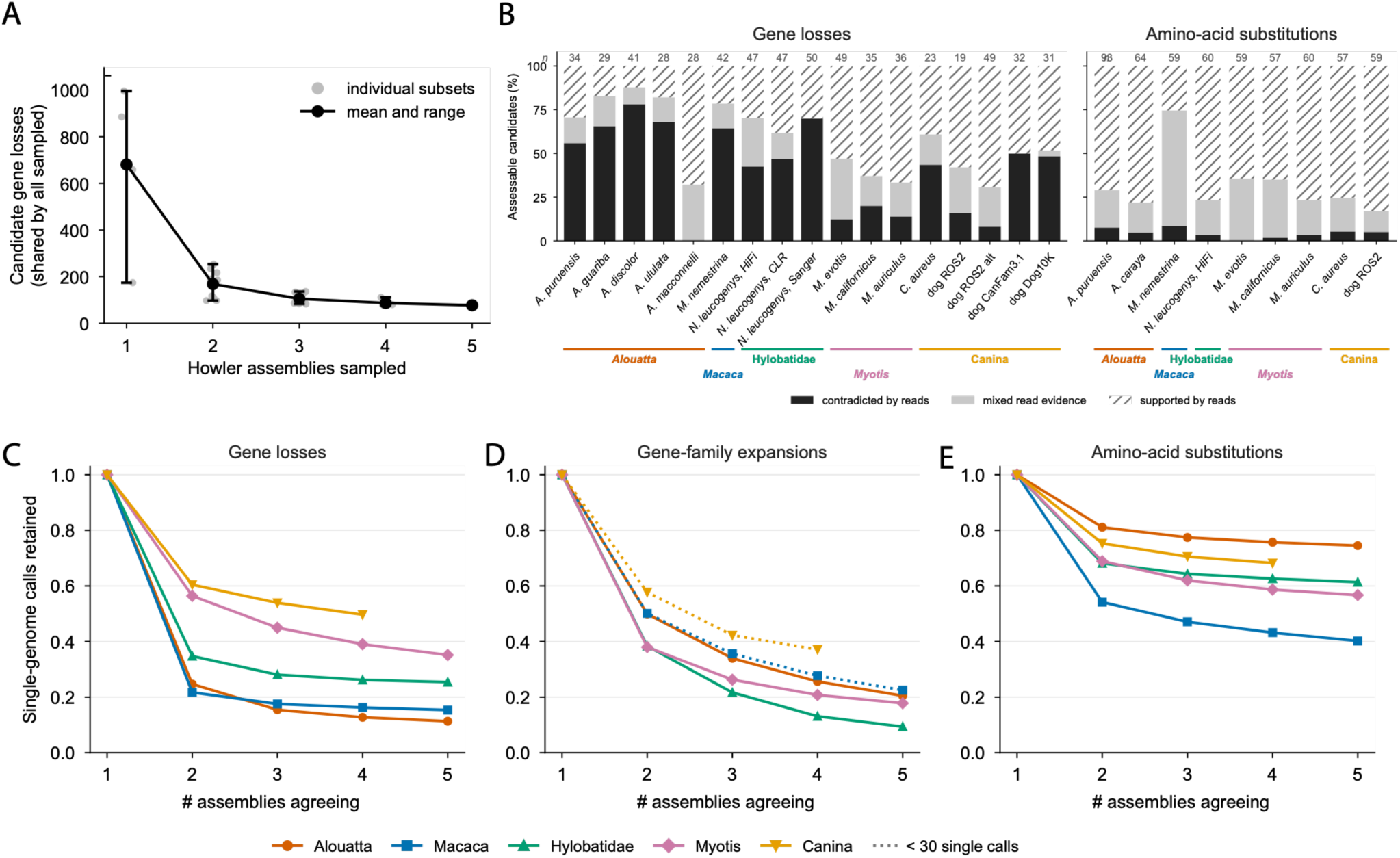
Most gene losses inferred from a single howler genome are not shared across the genus, and much of the difference is assembly error. (A) Candidate gene losses shared by all assemblies in each subset of the five howler assemblies; points are subsets, the line the mean and range. (B) Read evidence for assembly-private calls. Randomly sampled gene losses (left) and amino-acid substitutions (right), tested against the assembled sample’s own long reads. Bars show the share of assessable candidates (n, at least three spanning reads) that the reads contradict (≤ 30% carry the call), support (≥ 70%) or leave mixed. Bars are assemblies (17 assemblies of 13 samples for losses); *A. caraya*, excluded from the gene-loss panels on base accuracy, is shown for comparison. Private gene losses are more often contradicted by reads in Nanopore than in HiFi-based assemblies, whereas private substitutions are predominantly supported or mixed. (C–E) Fraction of single-genome calls retained as more assemblies must agree, for gene losses, gene-family expansions and amino-acid substitutions in five mammalian clades; dotted lines mark combinations with fewer than 30 single-genome calls.

We validated these candidate variants by reference to the long reads used for assembly, finding that gene losses that did not recur across assemblies were a mixture of assembly errors and genuine differences, whereas substitutions that did not recur were mostly genuine (Fig. 5B). For example, in *A. puruensis* the individual’s own reads contradicted 19 of 34 testable gene-disrupting mutations found only in its assembly. Instead, only 3 of 122 reads had the mutation, far fewer than the half expected even at a heterozygous site. Assuming the testable mutations are roughly representative, this implies that roughly 170 of its 305 single-assembly losses are assembly errors (95% CI 120–217; at least 54 if only cases individually inconsistent with heterozygosity are counted). Using this approach, the reads also confirmed 10 of these 34, and contradicted 1 of 59 testable losses shared by all five howler assemblies (SI Appendix, Table S6). For substitutions found only in this assembly, raw reads contradicted 7 of 93, confirmed 66, and showed both alleles at 20, consistent with heterozygous sites.

To assess the generality of this pattern, we tested four other mammalian clades (macaques, gibbons, *Myotis* bats, and canids), each represented by multiple assemblies of comparable or higher quality than our howler assemblies (SI Appendix, Table S7). In every group, amino acid substitutions found in one genome were much more often found again in the others than gene losses or gene-family expansions were (Fig. 5C–E). For example, 54–81% of substitutions were also found in a second assembly, against 22–60% of losses and 38–50% of expansions; across all five assemblies the figures were 40–75%, 11–50% and 9–20%. Loss recurrence is also far below what branch lengths predict for fixed differences (0.31 of expectation in howlers, against 1.01 for the two telomere-to-telomere macaque genomes), whereas substitution recurrence matches it (SI Appendix, Table S8).

We used long reads from the assembled samples (17 assemblies of thirteen samples for losses and nine assemblies for substitutions, across the five clades) to estimate error rates. An individuals’ own long reads contradicted up to 78% of the gene-disrupting mutations found in only one assembly, but at most 4% of those shared across a group (SI Appendix, Table S6). Conversely, reads confirmed 12–69% of the single-assembly gene-disrupting mutations (Fig. 5B). Substitutions were rarely contradicted either way (0–9% single-assembly; 1 of 572 shared). Calls found in one assembly are therefore a mix of errors and real differences, whereas calls shared across assemblies are almost always real. In the published TOGA2 calls for 57 mammal genera with four or more assemblies, a median of only 15% (strict; 52 genera with enough calls) and 7% (lenient) of single-genome losses survived comparison of four assemblies (lost in at least one and intact in none; Malovichko et al. 2026; SI Appendix, Table S6).

Thus, losses on which several assemblies agree are reliable: in the four other clades, which each include a near-complete genome, a loss called by one assembly was confirmed by that genome 17–60% of the time, and a loss called by four agreeing assemblies 94–99% of the time (three in canids; SI Appendix, Fig. S7 and Table S6). Applying this to howlers leaves a set of 77 gene losses shared by all five assemblies, dramatically reducing the number of howler-specific deletions compared to those previously reported by Liu et al. (2026). In 25 of these, the same gene-disrupting mutation is also found in our second *A. discolor* assembly, which was not part of this comparison, and is absent from both *Ateles* outgroups. Nineteen of these losses are also found in reads of the Mesoamerican *A. palliata*, so they likely arose on the Alouatta stem. Eleven of the 19 are also called lost (4) or possibly lost (7) by released TOGA2 calls in the *A. macconnelli* genome (Kirilenko et al. 2023; Malovichko et al. 2026) and are not contradicted by the *A. puruensis* reads. These 11 genes are ASIP, B4GALNT2, C16orf86, CASP10, CES5A, CFAP107, PAPLN, RFX8, SMIM27, SPINT4 and XAF1 (SI Appendix, Table S9). Of these genes, only ASIP is lost as a whole gene. Though difficult to resolve in short-read data, nine *A. palliata* reads cross the deletion junction, so the deletion appears to predate the split between Mesoamerican and South American howlers. This confirms the loss of ASIP reported for howlers by Liu et al. (2026) and places it on the *Alouatta* stem. Interestingly, with gibbons (Nakayama and Ishida 2006), howlers are one of two primate lineages known to lack ASIP.

## Conclusions

Most primate comparative genomics samples one or two genomes per genus, an approach poorly suited to evolutionary processes that unfold within a genus. Here, we assembled several genomes within a single genus to elucidate the evolutionary history of South American *Alouatta*, combined with population resequence data.

Chromosome painting has shaped our view of howler karyotype evolution for three decades (Consigliere et al. 1996; de Oliveira et al. 2002; Steinberg et al. 2014), but painting cannot resolve association type and mechanism. Here, we used multiple *Alouatta* genome assemblies to distinguish between a fusion, duplicated segment, or a remnant of an older junction, and identify new interchromosomal associations. Where junctions were resolved, both rearrangements and duplications, including the *RNASE1* and L/M opsin arrays, were joined without long homologous sequences, consistent with end joining or template switching during replication.

Just over half of the associations we resolved are interchromosomal duplications below cytogenetic resolution, and we found that HSA 2/16, long scored as lost in howlers (de Oliveira et al. 2012), persists as a remnant cut by a later fission. All four fissions within *Alouatta* lie within 1.5 Mb of the centromere of the corresponding unbroken chromosome (one, in HSA 19, is a single-assembly candidate), in contrast to guenons, where most fissions required neocentromere formation (Jensen et al. 2026). The five older fissions on the atelid stem lie 11–91 Mb from the marmoset centromere, but given the rapid centromere repositioning documented across primates (Ventura et al. 2007; Rocchi et al. 2012), we cannot tell whether they broke at the centromere present at the time. Because our drafts break in the pericentromeric and satellite sequence where these changes concentrate, our catalog is likely incomplete, and precise localization of these fissions and of the southern red howler amplification awaits complete assemblies.

We found that the two classic howler duplications converged on catarrhine function through different architectures. In the opsin array, gene conversion homogenized the copies across most of the repeat but not the spectral-tuning block (Ibbotson et al. 1992; Zhou & Li 1996); in the RNASE array, it acted mainly around RNASE6, while RNASE1 kept its charge-altering differences. Because each opsin copy has its own regulatory region, the extra L copies found on 8% of male X chromosomes may be expressed.

More broadly, our findings underscore the need for denser within-clade sampling to improve the accuracy and interpretation of phylogenies, duplication histories, gene losses, and private substitutions. The inferred rapid radiation produced extensive ILS, which, coupled with gene flow, likely contributes to the conflicting phylogenies reported for the genus. The same sampling demonstrates that inference of private gene loss and taxon-specific substitutions depends on the genome used to represent the taxon. Gene losses inferred from a single assembly recur poorly across congeneric assemblies in howlers and in four other mammalian clades, extending the observation that single-genome absences are disproportionately false (Deutekom et al. 2019) from gene families to individual loci. As population-scale long-read datasets accumulate for primates, sampling multiple genomes per genus should become the default for inferring lineage-specific evolution.

## Materials and Methods

### Ethics, permits and sample provenance

No animal was captured, handled or euthanized specifically for this study. Blood and tissue were obtained during routine veterinary procedures on captive and rescued animals, during unrelated field programs (including wildlife rescue during dam construction), or postmortem following natural death, in accordance with the recommendations of the American Society of Primatologists. Samples were obtained from Brazilian zoological and biological collections at the National Institute of Amazonian Research (INPA-MAM), Mamirauá Institute for Sustainable Development, Federal University of Mato Grosso, Cuiabá Campus (UFMT), Federal University of Amazonas (UFAM), Federal University of Rondônia (UNIR), Federal University of São Carlos (UFSCar), Federal University of Piauí (UFPI), Federal University of Minas Gerais (UFMG), São Paulo State University (UNESP), Quinzinho de Barros Municipal Zoological Park (PZMQB), Rio de Janeiro Primatology Center (CPRJ), and National Center for Research and Conservation of Primates and Xenarthrans (CPB). Sampling was approved by the Ethics Committee on the Use of Animals of the Federal University of São Carlos (CEUA/UFSCar 6618060320). Collection was authorized by the Brazilian Ministry of Environment and Climate Change through SISBIO licenses 7143, 13507, 16591, 29092, 42111, 49643, 54570, 60528, 71555 and 76096, and access to genetic heritage was registered in SISGEN (AF14F2E; A411359 for the long-read samples) under Brazilian Law 13.123/2015. All sequenced species are listed in CITES Appendix II. Short-read sequencing was performed in Brazil. DNA for long-read sequencing was extracted in Brazil and exported to Duke University under CITES export permit 21BR036069/DF, stamp number 1454247, and remaining material was destroyed after sequencing. Samples are listed with their source institution and permit in SI Appendix, Table S10. Samples of known origin were assigned to species by locality (SI Appendix, Table S10); for captive animals of unknown origin, including the *A. puruensis* assembly, assignment was based on phylogenetic placement, which was consistent with locality-based assignments and previous studies. Published genomes were used under the terms of their original releases.

### Samples, sequencing and assembly

Six samples (*A. puruensis*, *A. guariba*, *A. caraya*, *A. ululata* and two *A. discolor*) were sequenced with Oxford Nanopore PromethION (about 14–25×) and PacBio HiFi (3.7–8.7×). Nanopore reads were assembled with Flye (Kolmogorov et al. 2019), purged of haplotigs (Guan et al. 2020) and polished with Nanopore reads (medaka; https://github.com/nanoporetech/medaka) and HiFi reads (DeepVariant; Poplin et al. 2018), and genes were annotated by transfer from marmoset with Liftoff (Shumate & Salzberg 2021). We also analyzed the published HiFi assembly of *A. macconnelli* (Liu et al. 2026). We resequenced 88 samples (Illumina, mean 9.9×) and analyzed them with 35 published genomes (Kuderna et al. 2023; SI Methods 2; Table S10) and, for the opsin and amplification screens only, 51 more (Batista et al. 2026), calling variants against *Ateles geoffroyi* with GATK4 (Van der Auwera & O’Connor 2020) after removing relatives, duplicate samples and sex-linked scaffolds. Details are in SI Appendix, Supplementary Methods 1–2 and Tables S1, S7 and S10.

### Chromosomal associations

Assemblies of the howlers and outgroups were aligned with minimap2 (Li 2018) to the human and marmoset telomere-to-telomere genomes (Nurk et al. 2022; Hebbar et al. 2026). An association was called when one contig aligned continuously to two reference chromosomes, and entered the catalog when supported by a second howler assembly, an outgroup genome or a painting report, or when outgroups showed it to be derived. An association was classed as a duplication when the smaller tract was also intact at its home locus in the same assembly. Events were dated by parsimony across 12 primate genomes on the species tree. Junctions were located in the marmoset frame, classified by their sequence (blunt, microhomology, templated or untemplated insertion, repeat-mediated) against synthetic random joins, and validated by agreement between assemblies or by spanning long reads. Fissions within 1.5 Mb of the centromere of an unbroken genome were called centromeric (Jensen et al. 2026). Details are in SI Appendix, Supplementary Methods 3, and evidence for each association in each assembly is in Dataset S1.

### Southern red howler amplification

Amplified segments were identified from long-read depth in *A. puruensis* 2397 relative to the other assembled samples, and their junctions were identified from long reads. In the population sample, copy number was estimated from short-read depth relative to matched control windows, with bootstrap confidence intervals (SI Appendix, Supplementary Methods 4).

### Phylogenomics and gene flow

Gene trees for 10,374 single-copy loci were inferred from per-sample consensus sequences with IQ-TREE (Wong et al. 2026), and species trees were estimated with ASTRAL-IV (Zhang, Nielsen & Mirarab 2025), both with and without *A. palliata*. Gene flow was tested with Patterson’s D (Green et al. 2010; Durand et al. 2011) on population allele frequencies and on genotypes called from the assemblies, with f-branch statistics (Malinsky et al. 2018), with D-FOIL (Pease & Hahn 2015), with discordant-count and branch-length tests (Suvorov et al. 2022), and with admixture graphs in ADMIXTOOLS 2 (Maier et al. 2023). Demographic models simulated with msprime (Baumdicker et al. 2022) were compared in successive rounds by random-forest approximate Bayesian computation (Pudlo et al. 2016). Details are in SI Appendix, Supplementary Methods 5.

### Tandem duplications

Genes were located in the assemblies with miniprot (Li 2023), and duplication and inversion junctions were validated with each sample’s own long reads and, in *A. palliata*, with short reads. Gene conversion was assessed from divergence between paralogs along aligned units, and the RNASE1 duplication dated from windows least affected by conversion relative to the howler– *Ateles* split. Opsin copies were separated in each sample’s long reads at diagnostic sites for gene trees. Opsin array copy number in short-read genomes was estimated from depth relative to X-linked flanks, and expanded arrays were confirmed by a second line of evidence (junction reads, L:M read ratio or copy-specific variants). Details are in SI Appendix, Supplementary Methods 6, and opsin copy-number calls for each sample are in Dataset S2.

### Gene loss, expansion and substitution

Human MANE Select proteins (Morales et al. 2022) were projected onto each assembly with miniprot (Li 2023) to call gene losses (frameshift, premature stop, or low identity or coverage), expansions, and amino acid substitutions relative to an outgroup. Assemblies with excess frameshifts in conserved genes, including *A. caraya*, were excluded. Recurrence was measured as the mean number of calls shared by two assemblies, or by all five, divided by the mean number per assembly, in *Alouatta*, *Macaca*, gibbons, *Myotis* and canids. Shared losses were checked against each sample’s long reads, an independent assembly, *A.* palliata reads, and released TOGA2 calls (Kirilenko et al. 2023; Malovichko et al. 2026). Details are in SI Appendix, Supplementary Methods 7, and per-gene calls and read evidence are in Dataset S3.

## Data availability

Long reads (BioProject PRJNA1404690), resequencing reads (PRJNA1459536) and assemblies (GCA_059577375.1, GCA_059577395.1, GCA_059577405.1, GCA_059577435.1, GCA_059577445.1, GCA_059577455.1) are at NCBI. Published data are listed in SI Appendix, Table S7. Code is available at https://github.com/agoldberglab/Howler_draft_assemblies.

## Acknowledgement

The authors thank Parque Zoológico Municipal Quinzinho de Barros (PZMQB, Sorocaba Zoo, SP, Brazil) and its team of veterinarians for their assistance in the collection of biological material for prior work. We also thank biologist Fernando Magnani for providing biological samples from the Bosque e Zoológico Municipal Doutor Fábio Barreto (Ribeirão Preto Zoo, SP, Brazil) for prior work. PDF thanks Fundação de Amparo à Pesquisa do Estado de São Paulo (FAPESP, grants 2025/15587 and 2021/10639-5) and Conselho Nacional de Desenvolvimento Científico e Tecnológico (CNPq, research productivity grant 309113/2025-3). LP was supported by the Coordenação de Aperfeiçoamento de Pessoal de Nível Superior (CAPES), Finance Code 001. FAP thanks CNPq for a research productivity grant (311224/2025-3). JLSF thanks FAPESP for fellowship 2024/07871-1. This work was supported by NIH National Human Genome Research Institute award R01HG013017 to PHS and NIH NIGMS award R35GM133481 to AG.

## Statement on use of AI

Claude Opus 5 and 5.5 were used to improve code and write code, and to edit and provide feedback on author-written code and manuscript text. The authors reviewed and verified all code, edits, and feedback. The authors take full responsibility for the content of this article.

## References

1. Aguiar LM, Mellek DM, Abreu KC, Boscarato TG, Bernardi IP, Miranda JMD, Passos FC (2007) Sympatry between Alouatta caraya and Alouatta clamitans and the rediscovery of free-ranging potential hybrids in Southern Brazil. Primates 48:245–248. doi:10.1007/s10329-007-0039-0

2. Albalat R, Cañestro C (2016) Evolution by gene loss. Nature Reviews Genetics 17:379–391. doi:10.1038/nrg.2016.39

3. Alkan C, Coe BP, Eichler EE (2011) Genome structural variation discovery and genotyping. Nature Reviews Genetics 12:363–376. doi:10.1038/nrg2958

4. Bailey JA, Eichler EE (2006) Primate segmental duplications: crucibles of evolution, diversity and disease. Nature Reviews Genetics 7:552–564. doi:10.1038/nrg1895

5. Batista R, Semedo TBF, Beck RMD, Bittencourt PS, Ceríaco LMP, et al., Boubli JP (2026) Genome-wide analyses reveal recent diversification and hidden diversity in Amazonian howler monkeys, including two new species. Communications Biology. doi:10.1038/s42003-026-11187-8

6. Baumdicker F, Bisschop G, Goldstein D, Gower G, Ragsdale AP, Tsambos G, Zhu S, Eldon B, Ellerman EC, Galloway JG et al. (2022) Efficient ancestry and mutation simulation with msprime 1.0. Genetics 220:iyab229. doi:10.1093/genetics/iyab229

7. Bonvicino CR, Fernandes MEB, Seuánez HN (1995) Morphological analysis of Alouatta seniculus species group (Primates, Cebidae). A comparison with biochemical and karyological data. Human Evolution 10:169–176. doi:10.1007/BF02437539

8. Bonvicino CR, Lemos B, Seuánez HN (2001) Molecular phylogenetics of howler monkeys (Alouatta, Platyrrhini). Chromosoma 110:241–246. doi:10.1007/s004120000128

9. Chang HHY, Pannunzio NR, Adachi N, Lieber MR (2017) Non-homologous DNA end joining and alternative pathways to double-strand break repair. Nature Reviews Molecular Cell Biology 18:495–506. doi:10.1038/nrm.2017.48

10. Chen JM, Cooper DN, Chuzhanova N, Férec C, Patrinos GP (2007) Gene conversion: mechanisms, evolution and human disease. Nature Reviews Genetics 8:762–775. doi:10.1038/nrg2193

11. Chiatante G, Capozzi O, Svartman M, Perelman P, Centrone L, Romanenko SS, Ishida T, Valeri M, Roelke-Parker ME, Stanyon R (2017) Centromere repositioning explains fundamental number variability in the New World monkey genus Saimiri. Chromosoma 126:519–529. doi:10.1007/s00412-016-0619-0

12. Consigliere S, Stanyon R, Koehler U, Agoramoorthy G, Wienberg J (1996) Chromosome painting defines genomic rearrangements between red howler monkey subspecies. Chromosome Research 4:264–270. doi:10.1007/BF02263675

13. Cortés-Ortiz L, Agostini I, Aguiar LM, Kelaita M, Silva FE, Bicca-Marques JC (2015) Hybridization in Howler Monkeys: Current Understanding and Future Directions. In: Kowalewski MM, Garber PA, Cortés-Ortiz L, Urbani B, Youlatos D (eds) Howler Monkeys: Adaptive Radiation, Systematics, and Morphology. Springer, New York, pp. 107–131. doi:10.1007/978-1-4939-1957-4_5

14. Cortés-Ortiz L, Bermingham E, Rico C, Rodríguez-Luna E, Sampaio I, Ruiz-García M (2003) Molecular systematics and biogeography of the Neotropical monkey genus, Alouatta. Molecular Phylogenetics and Evolution 26:64–81. doi:10.1016/s1055-7903(02)00308-1

15. da Silva DF, de Sousa RPC, Bessa-Silva A, Gomes GFE, Vallinoto M, Sampaio I (2026) Revisiting the relationships among howler monkeys through molecular phylogenetic analysis (Primates; Atelidae; Alouatta). Primates 67:225–237. doi:10.1007/s10329-025-01233-0

16. de Oliveira EHC, Neusser M, Figueiredo WB, Nagamachi C, Pieczarka JC, Sbalqueiro IJ, Wienberg J, Müller S (2002) The phylogeny of howler monkeys (Alouatta, Platyrrhini): reconstruction by multicolor cross-species chromosome painting. Chromosome Research 10:669–683. doi:10.1023/a:1021520529952

17. de Oliveira EHC, Neusser M, Müller S (2012) Chromosome evolution in New World monkeys (Platyrrhini). Cytogenetic and Genome Research 137:259–272. doi:10.1159/000339296

18. de Oliveira EHC, Neusser M, Pieczarka JC, Nagamachi C, Sbalqueiro IJ, Müller S (2005) Phylogenetic inferences of Atelinae (Platyrrhini) based on multi-directional chromosome painting in Brachyteles arachnoides, Ateles paniscus paniscus and Ateles b. marginatus. Cytogenetic and Genome Research 108:183–190. doi:10.1159/000080814

19. Deeb SS, Jorgensen AL, Battisti L, Iwasaki L, Motulsky AG (1994) Sequence divergence of the red and green visual pigments in great apes and humans. Proceedings of the National Academy of Sciences USA 91:7262–7266. doi:10.1073/pnas.91.15.7262

20. Degnan JH, Rosenberg NA (2009) Gene tree discordance, phylogenetic inference and the multispecies coalescent. Trends in Ecology and Evolution 24:332–340. doi:10.1016/j.tree.2009.01.009

21. Deutekom ES, Vosseberg J, van Dam TJP, Snel B (2019) Measuring the impact of gene prediction on gene loss estimates in Eukaryotes by quantifying falsely inferred absences. PLOS Computational Biology 15:e1007301. doi:10.1371/journal.pcbi.1007301

22. dos Reis M, Gunnell GF, Barba-Montoya J, Wilkins A, Yang Z, Yoder AD (2018) Using Phylogenomic Data to Explore the Effects of Relaxed Clocks and Calibration Strategies on Divergence Time Estimation: Primates as a Test Case. Systematic Biology 67:594–615. doi:10.1093/sysbio/syy001

23. Drummond-Borg M, Deeb SS, Motulsky AG (1989) Molecular patterns of X chromosome-linked color vision genes among 134 men of European ancestry. Proceedings of the National Academy of Sciences USA 86:983–987. doi:10.1073/pnas.86.3.983

24. Dulai KS, von Dornum M, Mollon JD, Hunt DM (1999) The evolution of trichromatic color vision by opsin gene duplication in New World and Old World primates. Genome Research 9:629–638. doi:10.1101/gr.9.7.629

25. Dumas F, Mazzoleni S (2017) Neotropical primate evolution and phylogenetic reconstruction using chromosomal data. European Zoological Journal 84:1–18. doi:10.1080/11250003.2016.1260655

26. Durand EY, Patterson N, Reich D, Slatkin M (2011) Testing for ancient admixture between closely related populations. Molecular Biology and Evolution 28:2239–2252. doi:10.1093/molbev/msr048

27. Fan X, Supiwong W, Weise A, Mrasek K, Kosyakova N, Tanomtong A, Pinthong K, Trifonov VA, Cioffi MdB, Grothmann P et al. (2015) Comprehensive characterization of evolutionary conserved breakpoints in four New World Monkey karyotypes compared to Chlorocebus aethiops and Homo sapiens. Heliyon 1:e00042. doi:10.1016/j.heliyon.2015.e00042

28. Froenicke L (2005) Origins of primate chromosomes - as delineated by Zoo-FISH and alignments of human and mouse draft genome sequences. Cytogenetic and Genome Research 108:122–138. doi:10.1159/000080810

29. Gao H, Hamp T, Ede J, Schraiber JG, McRae J, Singer-Berk M, Yang Y, Dietrich ASD, Fiziev PP, Kuderna LFK et al. (2023) The landscape of tolerated genetic variation in humans and primates. Science 380:eabn8153. doi:10.1126/science.abn8197

30. Green RE, Krause J, Briggs AW et al. (2010) A draft sequence of the Neandertal genome. Science 328:710–722. doi:10.1126/science.1188021

31. Gregorin R (2006) Taxonomia e variação geográfica das espécies do gênero Alouatta Lacépède (Primates, Atelidae) no Brasil. Revista Brasileira de Zoologia 23:64–144. doi:10.1590/S0101-81752006000100005

32. Groves CP (2001) Primate Taxonomy. Smithsonian Institution Press, Washington, DC.

33. Groves CP (2005) Order Primates. In: Wilson DE, Reeder DM (eds) Mammal Species of the World: A Taxonomic and Geographic Reference, 3rd edn. Johns Hopkins University Press, Baltimore, pp 111–184.

34. Guan D, McCarthy SA, Wood J, Howe K, Wang Y, Durbin R (2020) Identifying and removing haplotypic duplication in primary genome assemblies. Bioinformatics 36:2896–2898. doi:10.1093/bioinformatics/btaa025

35. Hastings PJ, Ira G, Lupski JR (2009) A microhomology-mediated break-induced replication model for the origin of human copy number variation. PLoS Genetics 5:e1000327. doi:10.1371/journal.pgen.1000327

36. Hayashi T, Motulsky AG, Deeb SS (1999) Position of a green-red hybrid gene in the visual pigment array determines colour-vision phenotype. Nature Genetics 22:90–93. doi:10.1038/8798

37. Hebbar P, Potapova T, Loucks H, Ray K, Rodrigues MF, Ryabov F, Malukiewicz J, Yoo D, Gomes de Lima L, Haber A et al. (2026) A complete genome for the common marmoset. Cell 189:4891–4908.e12. doi:10.1016/j.cell.2026.07.017

38. Hecker N, Sharma V, Hiller M (2019) Convergent gene losses illuminate metabolic and physiological changes in herbivores and carnivores. Proceedings of the National Academy of Sciences USA 116:3036–3041. doi:10.1073/pnas.1818504116

39. Hershkovitz P (1949) Mammals of northern Colombia. Preliminary report no. 4: Monkeys (Primates), with taxonomic revisions of some forms. Proceedings of the United States National Museum 98:323–427.

40. Ibbotson RE, Hunt DM, Bowmaker JK, Mollon JD (1992) Sequence divergence and copy number of the middle- and long-wave photopigment genes in Old World monkeys. Proceedings of the Royal Society B 247:145–154. doi:10.1098/rspb.1992.0021

41. IUCN (2026) The IUCN Red List of Threatened Species. Version 2026-1. https://www.iucnredlist.org (accessed 11 November 2026).

42. Jacobs GH, Neitz M, Deegan JF, Neitz J (1996) Trichromatic colour vision in New World monkeys. Nature 382:156–158. doi:10.1038/382156a0

43. Janiak MC, Burrell AS, Orkin JD, Disotell TR (2019) Duplication and parallel evolution of the pancreatic ribonuclease gene (RNASE1) in folivorous non-colobine primates, the howler monkeys (Alouatta spp.). Scientific Reports 9:20366. doi:10.1038/s41598-019-56941-7

44. Jensen A, Syarifa A, Pichon J, Strada M, Combe F, Bed’hom B, Ponger L, Gerbault-Seureau M, Escudé C, Guschanski K (2026) Karyotypic evolution in a diverse primate clade and the role of chromosomal fissions as barriers to gene flow. bioRxiv. doi:10.64898/2026.09.14.751345

45. Jiang Z, Tang H, Ventura M, Cardone MF, Marques-Bonet T, She X, Pevzner PA, Eichler EE (2007) Ancestral reconstruction of segmental duplications reveals punctuated cores of human genome evolution. Nature Genetics 39:1361–1368. doi:10.1038/ng.2007.9

46. Kainz PM, Neitz J, Neitz M (1998) Recent evolution of uniform trichromacy in a New World monkey. Vision Research 38:3315–3320. doi:10.1016/S0042-6989(98)00078-9

47. Kim J, Lee C, Ko BJ, Yoo DA, Won S, Phillippy AM, Fedrigo O, Zhang G, Howe K, Wood J et al. (2022) False gene and chromosome losses in genome assemblies caused by GC content variation and repeats. Genome Biology 23:204. doi:10.1186/s13059-022-02765-0

48. Kirilenko BM, Munegowda C, Osipova E, Jebb D, Sharma V, Blumer M et al. (2023) Integrating gene annotation with orthology inference at scale. Science 380:eabn3107. doi:10.1126/science.abn3107

49. Ko BJ, Lee C, Kim J, Rhie A, Yoo DA, Howe K, Wood J, Cho S, Brown S, Formenti G et al. (2022) Widespread false gene gains caused by duplication errors in genome assemblies. Genome Biology 23:205. doi:10.1186/s13059-022-02764-1

50. Kolmogorov M, Yuan J, Lin Y, Pevzner PA (2019) Assembly of long, error-prone reads using repeat graphs. Nature Biotechnology 37:540–546. doi:10.1038/s41587-019-0072-8

51. Kuderna LFK, Gao H, Janiak MC, Kuhlwilm M, Orkin JD, Bataillon T, et al., Marques-Bonet T (2023) A global catalog of whole-genome diversity from 233 primate species. Science 380:906–913. doi:10.1126/science.abn7829

52. Kumar S, Suleski M, Craig JM, Kasprowicz AE, Sanderford M, Li M, Stecher G, Hedges SB (2022) TimeTree 5: An expanded resource for species divergence times. Molecular Biology and Evolution 39:msac174. doi:10.1093/molbev/msac174

53. Lee JA, Carvalho CMB, Lupski JR (2007) A DNA replication mechanism for generating nonrecurrent rearrangements associated with genomic disorders. Cell 131:1235–1247. doi:10.1016/j.cell.2007.11.037

54. Li H (2018) Minimap2: pairwise alignment for nucleotide sequences. Bioinformatics 34:3094–3100. doi:10.1093/bioinformatics/bty191

55. Li H (2023) Protein-to-genome alignment with miniprot. Bioinformatics 39:btad014. doi:10.1093/bioinformatics/btad014

56. Lima MM, Seuánez HN (1991) Chromosome studies in the red howler monkey, Alouatta seniculus stramineus (Platyrrhini, Primates): description of an X1X2Y1Y2/X1X1X2X2 sex-chromosome system and karyological comparisons with other subspecies. Cytogenetics and Cell Genetics 57:151–156. doi:10.1159/000133135

57. Liu N, Zhang X, Zhang JJ, Chen YX, Zhuang XL, Wang S, Lu YZ, Cooper DN, Chen W, Luo MT et al. (2026) The howler monkey genome provides new insights into the distinctive howling and folivorous adaptations of New World monkeys. Genome Biology 27:312. doi:10.1186/s13059-026-04197-6

58. Maddison WP (1997) Gene trees in species trees. Systematic Biology 46:523–536. doi:10.1093/sysbio/46.3.523

59. Maier R, Flegontov P, Flegontova O, Işıldak U, Changmai P, Reich D (2023) On the limits of fitting complex models of population history to f-statistics. eLife 12:e85492. doi:10.7554/elife.85492

60. Makunin AI, Kichigin IG, Larkin DM, O’Brien PCM, Ferguson-Smith MA, Yang F, Proskuryakova AA, Vorobieva NV, Chernyaeva EN, O’Brien SJ et al. (2016) Contrasting origin of B chromosomes in two cervids (Siberian roe deer and grey brocket deer) unravelled by chromosome-specific DNA sequencing. BMC Genomics 17:618. doi:10.1186/s12864-016-2933-6

61. Malinsky M, Svardal H, Tyers AM, Miska EA, Genner MJ, Turner GF, Durbin R (2018) Whole-genome sequences of Malawi cichlids reveal multiple radiations interconnected by gene flow. Nature Ecology & Evolution 2:1940–1955. doi:10.1038/s41559-018-0717-x

62. Malovichko YV, Bein B, Gonzales-Irribarren A, Leushkin E, Hilgers L, Stephen A, Yi X, Albertini M, Stadager T, Zumpt M et al. (2026) Accurate, comprehensive gene annotation and ortholog identification across thousands of vertebrate genomes with TOGA2. bioRxiv preprint. doi:10.64898/2026.06.30.735536

63. Mao Y, Harvey WT, Porubsky D, Munson KM, Hoekzema K, Lewis AP, Audano PA, Rozanski A, Yang X, Zhang S et al. (2024) Structurally divergent and recurrently mutated regions of primate genomes. Cell 187:1547–1562.e13. doi:10.1016/j.cell.2024.01.052

64. McVey M, Lee SE (2008) MMEJ repair of double-strand breaks (director’s cut): deleted sequences and alternative endings. Trends in Genetics 24:529–538. doi:10.1016/j.tig.2008.08.007

65. Milton K (1998) Physiological Ecology of Howlers (Alouatta): Energetic and Digestive Considerations and Comparison with the Colobinae. International Journal of Primatology 19:513–548. doi:10.1023/a:1020364523213

66. Morales J, Pujar S, Loveland JE, Astashyn A, Bennett R, Berry A, Cox E, Davidson C, Ermolaeva O, Farrell CM et al. (2022) A joint NCBI and EMBL-EBI transcript set for clinical genomics and research. Nature 604:310–315. doi:10.1038/s41586-022-04558-8

67. Mudry MD, Nieves M, Bolzán AD (2007) Chromosomal localization of the telomeric (TTAGGG)n sequence in eight species of New World primates (Neotropical primates, Platyrrhini). Cytogenetic and Genome Research 119:221–224. doi:10.1159/000112064

68. Nakayama K, Ishida T (2006) Alu-mediated 100-kb deletion in the primate genome: the loss of the agouti signaling protein gene in the lesser apes. Genome Research 16:485–490. doi:10.1101/gr.4763906

69. Nathans J, Thomas D, Hogness DS (1986a) Molecular genetics of human color vision: the genes encoding blue, green, and red pigments. Science 232:193–202. doi:10.1126/science.2937147

70. Nathans J, Piantanida TP, Eddy RL, Shows TB, Hogness DS (1986b) Molecular genetics of inherited variation in human color vision. Science 232:203–210. doi:10.1126/science.3485310

71. Neitz M, Neitz J (1995) Numbers and ratios of visual pigment genes for normal red-green color vision. Science 267:1013–1016. doi:10.1126/science.7863325

72. Neitz M, Neitz J, Jacobs GH (1991) Spectral tuning of pigments underlying red-green color vision. Science 252:971–974. doi:10.1126/science.1903559

73. Neusser M, Stanyon R, Bigoni F, Wienberg J, Müller S (2001) Molecular cytotaxonomy of New World monkeys (Platyrrhini) - comparative analysis of five species by multi-color chromosome painting gives evidence for a classification of Callimico goeldii within the family of Callitrichidae. Cytogenetics and Cell Genetics 94:206–215. doi:10.1159/000048818

74. Nurk S, Koren S, Rhie A, Rautiainen M, Bzikadze AV, Mikheenko A, Vollger MR, Altemose N, Uralsky L, Gershman A et al. (2022) The complete sequence of a human genome. Science 376:44–53. doi:10.1126/science.abj6987

75. Onishi A, Koike S, Ida-Hosonuma M, et al., Yamamori T (2002) Variations in long- and middle-wavelength-sensitive opsin gene loci in crab-eating monkeys. Vision Research 42:281–292. doi:10.1016/S0042-6989(01)00293-0

76. Pease JB, Hahn MW (2015) Detection and polarization of introgression in a five-taxon phylogeny. Systematic Biology 64:651–662. doi:10.1093/sysbio/syv023

77. Perelman P, Johnson WE, Roos C, Seuánez HN, Horvath JE, Moreira MAM, Kessing B, Pontius J, Roelke M, Rumpler Y et al. (2011) A Molecular Phylogeny of Living Primates. PLoS Genetics 7:e1001342. doi:10.1371/journal.pgen.1001342

78. Poplin R, Chang PC, Alexander D et al. (2018) A universal SNP and small-indel variant caller using deep neural networks. Nature Biotechnology 36:983–987. doi:10.1038/nbt.4235

79. Povill C, Ribeiro MCS, do Carmo ECO, D’Andrea PS, Bonvicino CR (2023) Mitochondrial DNA and karyotype data reveal new records of Alouatta sara Elliot, 1910 (Atelidae, Alouattinae) in the Western Amazon, Brazil. Mammalia 87:619–626. doi:10.1515/mammalia-2023-0049

80. Povill C, Nascimento FF, Arantes LS, Driller M, Sullivan JK, Perini FA, de Abreu FVS, de Oliveira RL, de Melo FR, Bueno C et al. (2025) Unveiling the evolutionary history of cis-Andean Alouatta (Atelidae, Alouattinae) through mitochondrial genomes. American Journal of Primatology 87:e70043. doi:10.1002/ajp.70043

81. Pudlo P, Marin JM, Estoup A, Cornuet JM, Gautier M, Robert CP (2016) Reliable ABC model choice via random forests. Bioinformatics 32:859–866. doi:10.1093/bioinformatics/btv684

82. Rhie A, McCarthy SA, Fedrigo O, Damas J, Formenti G, Koren S, Uliano-Silva M, Chow W, Fungtammasan A, Kim J et al. (2021) Towards complete and error-free genome assemblies of all vertebrate species. Nature 592:737–746. doi:10.1038/s41586-021-03451-0

83. Richard F, Lombard M, Dutrillaux B (2000) Phylogenetic origin of human chromosomes 7, 16, and 19 and their homologs in placental mammals. Genome Research 10:644–651. doi:10.1101/gr.10.5.644

84. Rocchi M, Archidiacono N, Schempp W, Capozzi O, Stanyon R (2012) Centromere repositioning in mammals. Heredity 108:59–67. doi:10.1038/hdy.2011.101

85. Ruiz-García M, Cerón A, Sánchez-Castillo S, Rueda-Zozaya P, Pinedo-Castro M, Gutierrez-Espeleta G et al. (2017) Phylogeography of the mantled howler monkey (Alouatta palliata; Atelidae, Primates) across its geographical range by means of mitochondrial genetic analyses and new insights about the phylogeny of Alouatta. Folia Primatologica 88:421–454. doi:10.1159/000480502

86. Ruiz-Herrera A, Nergadze SG, Santagostino M, Giulotto E (2008) Telomeric repeats far from the ends: mechanisms of origin and role in evolution. Cytogenetic and Genome Research 122:219–228. doi:10.1159/000167807

87. Rylands AB, Mittermeier RA (2024) Taxonomy and systematics of the Neotropical primates: a review and update. Frontiers in Conservation Science 5:1391303. doi:10.3389/fcosc.2024.1391303

88. Sassi FMC, Ezaz T, Liehr T, Xu L, Cioffi MB (2026) The role of cytogenetics in the chromosome-level genomic era. Scientific Reviews 1:15. doi:10.1038/s44573-026-00017-x

89. Sayyari E, Mirarab S (2016) Fast coalescent-based computation of local branch support from quartet frequencies. Molecular Biology and Evolution 33:1654–1668. doi:10.1093/molbev/msw079

90. Schienman JE, Holt RA, Auerbach MR, Stewart CB (2006) Duplication and divergence of 2 distinct pancreatic ribonuclease genes in leaf-eating African and Asian colobine monkeys. Molecular Biology and Evolution 23:1465–1479. doi:10.1093/molbev/msl025

91. Shao Y, Zhou L, Li F, Zhao L, Zhang BL, Shao F, Chen JW, Chen CY, Bi X, Zhuang XL et al. (2023) Phylogenomic analyses provide insights into primate evolution. Science 380:913–924. doi:10.1126/science.abn6919

92. Sharma V, Hecker N, Roscito JG, Foerster L, Langer BE, Hiller M (2018) A genomics approach reveals insights into the importance of gene losses for mammalian adaptations. Nature Communications 9:1215. doi:10.1038/s41467-018-03667-1

93. Shumate A, Salzberg SL (2021) Liftoff: accurate mapping of gene annotations. Bioinformatics 37:1639–1643. doi:10.1093/bioinformatics/btaa1016

94. Silveira LCL, Saito CA, da Silva Filho M, Kremers J, Bowmaker JK, Lee BB (2014) Alouatta trichromatic color vision: cone spectra and physiological responses studied with microspectrophotometry and single unit retinal electrophysiology. PLoS ONE 9:e113321. doi:10.1371/journal.pone.0113321

95. Sjoberg SA, Neitz M, Balding SD, Neitz J (1998) L-cone pigment genes expressed in normal colour vision. Vision Research 38:3213–3219. doi:10.1016/S0042-6989(97)00367-2

96. Smallwood PM, Wang Y, Nathans J (2002) Role of a locus control region in the mutually exclusive expression of human red and green cone pigment genes. Proceedings of the National Academy of Sciences USA 99:1008–1011. doi:10.1073/pnas.022629799

97. Stankiewicz P, Lupski JR (2002) Genome architecture, rearrangements and genomic disorders. Trends in Genetics 18:74–82. doi:10.1016/s0168-9525(02)02592-1

98. Stanyon R, Garofalo F, Steinberg ER, Capozzi O, Di Marco S, Nieves M, Archidiacono N, Mudry MD (2011) Chromosome painting in two genera of South American monkeys: species identification, conservation, and management. Cytogenetic and Genome Research 134:40–50. doi:10.1159/000324415

99. Stanyon R, Rocchi M, Capozzi O, Roberto R, Misceo D, Ventura M, Cardone MF, Bigoni F, Archidiacono N (2008) Primate chromosome evolution: ancestral karyotypes, marker order and neocentromeres. Chromosome Research 16:17–39. doi:10.1007/s10577-007-1209-z

100. Steinberg E, Nieves M, Mudry MD (2014) Multiple sex chromosome systems in howler monkeys (Platyrrhini, Alouatta). Comparative Cytogenetics 8:43–69. doi:10.3897/CompCytogen.v8i1.6716

101. Steinberg ER, Cortés-Ortiz L, Nieves M, Bolzán AD, García-Orduña F, Hermida-Lagunes J, Canales-Espinosa D, Mudry MD (2008) The karyotype of Alouatta pigra (Primates: Platyrrhini): mitotic and meiotic analyses. Cytogenetic and Genome Research 122:103–109. doi:10.1159/000163087

102. Storer J, Hubley R, Rosen J, Wheeler TJ, Smit AF (2021) The Dfam community resource of transposable element families, sequence models, and genome annotations. Mobile DNA 12:2. doi:10.1186/s13100-020-00230-y

103. Suvorov A, Kim BY, Wang J, Armstrong EE, Peede D, D’Agostino ERR, et al., Comeault AA (2022) Widespread introgression across a phylogeny of 155 Drosophila genomes. Current Biology 32:111–123.e5. doi:10.1016/j.cub.2021.10.052

104. Teshima KM, Innan H (2004) The effect of gene conversion on the divergence between duplicated genes. Genetics 166:1553–1560. doi:10.1534/genetics.166.3.1553

105. Van der Auwera GA, O’Connor BD (2020) Genomics in the Cloud: Using Docker, GATK, and WDL in Terra. O’Reilly Media, Sebastopol, CA.

106. Ventura M, Antonacci F, Cardone MF, Stanyon R, D’Addabbo P, Cellamare A, Sprague LJ, Eichler EE, Archidiacono N, Rocchi M (2007) Evolutionary formation of new centromeres in macaque. Science 316:243–246. doi:10.1126/science.1140615

107. Vollger MR, Dishuck PC, Sorensen M et al. (2019) Long-read sequence and assembly of segmental duplications. Nature Methods 16:88–94. doi:10.1038/s41592-018-0236-3

108. Vollrath D, Nathans J, Davis RW (1988) Tandem array of human visual pigment genes at Xq28. Science 240:1669–1672. doi:10.1126/science.2837827

109. Vujošević M, Rajičić M, Blagojević J (2018) B chromosomes in populations of mammals revisited. Genes 9:487. doi:10.3390/genes9100487

110. Wang Y, Macke JP, Merbs SL, Zack DJ, et al., Nathans J (1992) A locus control region adjacent to the human red and green visual pigment genes. Neuron 9:429–440. doi:10.1016/0896-6273(92)90181-C

111. Wienberg J, Stanyon R (1998) Comparative Chromosome Painting of Primate Genomes. ILAR Journal 39:77–91. doi:10.1093/ilar.39.2-3.77

112. Winderickx J, Battisti L, Hibiya Y, Motulsky AG, Deeb SS (1993) Haplotype diversity in the human red and green opsin genes: evidence for frequent sequence exchange in exon 3. Human Molecular Genetics 2:1413–1421. doi:10.1093/hmg/2.9.1413

113. Winderickx J, Battisti L, Motulsky AG, Deeb SS (1992) Selective expression of human X chromosome-linked green opsin genes. Proceedings of the National Academy of Sciences of the United States of America 89:9710–9714. doi:10.1073/pnas.89.20.9710

114. Wong TKF, Ly-Trong N, Ren H, Demotte P, Baños H, Roger AJ, Susko E, Bielow C, De Maio N, Goldman N et al. (2026) IQ-TREE 3: phylogenomic inference software using complex evolutionary models. Molecular Biology and Evolution 43:msag117. doi:10.1093/molbev/msag117

115. Xu L, Su Z, Gu Z, Gu X (2009) Evolution of RNases in leaf monkeys: being parallel gene duplications or parallel gene conversions is a problem of molecular phylogeny. Molecular Phylogenetics and Evolution 50:397–400. doi:10.1016/j.ympev.2008.11.003

116. Yoo D, Rhie A, Hebbar P, Antonacci F, Logsdon GA, Solar SJ, Antipov D, Pickett BD, Safonova Y, Montinaro F et al. (2025) Complete sequencing of ape genomes. Nature 641:401–418. doi:10.1038/s41586-025-08816-3

117. Yu L, Wang Xy, Jin W, Luan Pt, Ting N, Zhang Yp (2010) Adaptive evolution of digestive RNASE1 genes in leaf-eating monkeys revisited: new insights from ten additional colobines. Molecular Biology and Evolution 27:121–131. doi:10.1093/molbev/msp216

118. Yunis EJ, Torres de Caballero OM, Ramírez C, Ramírez ZE (1976) Chromosomal variations in the primate Alouatta seniculus seniculus. Folia Primatologica 25:215–224. doi:10.1159/000155714

119. Zhang C, Mirarab S (2022) Weighting by gene tree uncertainty improves accuracy of quartet-based species trees. Molecular Biology and Evolution 39:msac215. doi:10.1093/molbev/msac215

120. Zhang C, Nielsen R, Mirarab S (2025) ASTER: A Package for Large-Scale Phylogenomic Reconstructions. Molecular Biology and Evolution 42:msaf172. doi:10.1093/molbev/msaf172

121. Zhang J (2003) Parallel functional changes in the digestive RNases of ruminants and colobines by divergent amino acid substitutions. Molecular Biology and Evolution 20:1310–1317. doi:10.1093/molbev/msg143

122. Zhang J (2006) Parallel adaptive origins of digestive RNases in Asian and African leaf monkeys. Nature Genetics 38:819–823. doi:10.1038/ng1812

123. Zhang J (2009) Phylogenetic evidence for parallel adaptive origins of digestive RNases in Asian and African leaf monkeys: a response to Xu et al. (2009). Molecular Phylogenetics and Evolution 53:608–609. doi:10.1016/j.ympev.2009.07.003

124. Zhang J, Zhang Yp, Rosenberg HF (2002) Adaptive evolution of a duplicated pancreatic ribonuclease gene in a leaf-eating monkey. Nature Genetics 30:411–415. doi:10.1038/ng852

125. Zhou YH, Li WH (1996) Gene conversion and natural selection in the evolution of X-linked color vision genes in higher primates. Molecular Biology and Evolution 13:780–783. doi:10.1093/oxfordjournals.molbev.a025638

126. Zoonomia Consortium (2020) A comparative genomics multitool for scientific discovery and conservation. Nature 587:240–245. doi:10.1038/s41586-020-2876-6

