## Supplement for "Rapid radiation, gene flow, and the origins of chromosomal rearrangements in howler monkey genomes"

Corresponding authors: amygoldberg@mednet.ucla.edu; patdf@ufscar.br

### Supplementary Information Text

#### Supplementary Methods

##### 1. Samples, DNA extraction and sequencing

Sample collection followed the legal and ethical requirements of the Brazilian Ministry of Environment and Climate Change (MMA) under SISBIO licenses 7143, 13507, 16591, 29092, 42111, 49643, 54570, 60528, 71555 and 76096 and SISGEN registrations AF14F2E and A411359 (long-read samples), and was approved by the Ethics Committee on the Use of Animals of the Federal University of São Carlos (CEUA/UFSCar 6618060320). Veterinary procedures followed the recommendations of the American Society of Primatologists. All sequenced species are listed in CITES Appendix II. Short-read libraries were sequenced in Brazil; DNA for long-read sequencing was extracted in Brazil and exported to Duke University (USA) under CITES export permit 21BR036069, and remaining material was destroyed after sequencing. Samples were provided by institutions and researchers that keep animals in captivity for conservation and research, receive rescued animals for rehabilitation and release, or collected them during fieldwork, including rescue during dam construction (Table S10). Samples from captive animals were taken during routine veterinary procedures or after death; no animal was sampled specifically for this study. Peripheral blood (200–500 µl) was collected by venipuncture into EDTA tubes and stored at −20 °C; solid tissue (50–500 mg) was stored in absolute ethanol at −20 °C.

DNA was extracted with the MagMAX CORE Nucleic Acid Purification Kit (Thermo Fisher Scientific), with digestion adjusted by sample type, quantified with Qubit and checked on 0.8% agarose gels. For short-read sequencing of 88 samples, libraries were built with the Nextera DNA Library Prep Kit (Illumina) from 150 ng of DNA, quantified with the KAPA Library Quantification Kit (Roche) and sequenced on an Illumina NovaSeq 6000 (2 × 150 bp; PRJNA1459536). For the six assembled samples (*A. puruensis* 2397, *A. guariba* 3636, *A. caraya* F.xuxa, *A. discolor* NG1520, *A. discolor* 3273 and *A. ululata* AU1), we generated Oxford Nanopore PromethION reads (39.0–68.6 Gb per sample, about 14–25×; read N50 16.4–37.7 kb) and PacBio HiFi reads (10.4–23.7 Gb, 3.7–8.7×; read N50 11.1–19.4 kb) (BioProject PRJNA1404690; BioSamples SAMN54722294–SAMN54722299; SRA SRR38321360–SRR38321371). The *A. puruensis* 2397 sample is registered at NCBI as *A. seniculus*.

##### 2. Genome assembly, annotation and population data

Nanopore reads were basecalled with Guppy 6.2.1 in super-accuracy mode and assembled with Flye v2.9 (Kolmogorov et al. 2019). Haplotigs were removed with purge_dups (Guan et al. 2020), and assemblies were polished with Medaka and then with HiFi reads through DeepVariant calls and bcftools consensus (Poplin et al. 2018; Danecek et al. 2021). Contamination was screened with NCBI FCS (Astashyn et al. 2024). Completeness was assessed with BUSCO v5 against primates_odb10 (n = 13,780; Manni et al. 2021) and consensus accuracy with Merqury (Rhie et al. 2020) and Inspector v1.3.1 (Chen et al. 2021) using each sample's HiFi reads. Merqury QV (26.7–36.6) is limited by HiFi depth, because k-mer databases built from 3.7–8.7× coverage under-sample true k-mers. For *A. caraya* (3.7×), adding 12.7× of Illumina k-mers from two other *A. caraya* individuals (ERR10941973, ERR10972229) raised QV from 26.7 to 36.1. Genes were annotated by transferring the marmoset RefSeq annotation (mCalJa1.2.pat.X, GCF_011100555.1) with Liftoff v1.6.3 (Shumate & Salzberg 2021), giving ~21,400 protein-coding genes per assembly. Assembly statistics are in Table S1. We also analyzed the contig-level HiFi assembly of *A. macconnelli* (GWHJJGU00000000.1; 194 primary contigs, contig N50 113 Mb; Liu et al. 2026) and its HiFi reads (CRA043578). Outgroup assemblies are listed in Table S7.

Resequencing reads of 88 samples (mean 9.9×) and 36 published genomes (Kuderna et al. 2023; PRJEB59576; about 40×) were mapped with bwa-mem v0.7.17 (Li 2013) to *Ateles geoffroyi* (GCA_023783555.1; Shao et al. 2023). Variants were called with GATK 4.4.0.0 (Van der Auwera & O'Connor 2020): HaplotypeCaller per sample and contig set, GenomicsDBImport and joint GenotypeGVCFs across 127 samples, then hard filtering (QD < 2.0 || FS > 60.0 || SOR > 3.0 || MQ < 40.0 || MQRankSum < −12.5 || ReadPosRankSum < −8.0) and merging with bcftools concat. First-degree relatives (KING-robust kinship > 0.177; Manichaikul et al. 2010) were removed. Duplicate samples between our samples and published genomes were identified by a joint pileup (MAPQ ≥ 20, base quality ≥ 20) over 59 single-copy control windows, scored by pairwise expected read mismatch, and the lower-depth sample of each pair was removed. Three *A. pigra* genomes that are not analyzed in this study were also removed, as were sex-linked scaffolds identified with SATC from sex differences in read depth (Nursyifa et al. 2022). One sample (ERS12091834), whose reads carry a second, human-like haplotype at about half the depth at every coding site examined (MC1R, POMC, AGRP), consistent with contamination, was heterozygous at more than 20 times the rate of other samples and was excluded. We kept biallelic SNPs with depth 3–68 and no missing genotype in every sample and a minor allele count ≥ 2, leaving 103 samples.

Short reads of *A. palliata* (SRR9987985; Zoonomia Consortium 2020; 2 × 250 bp, about 31×) were used for targeted genotyping, and 51 further published genomes (PRJEB104390; Batista et al. 2026) only for the opsin copy-number and amplification screens.

#### 3. Chromosomal associations, rearrangements and duplications

**Alignment.** Each howler and outgroup assembly was aligned with minimap2 2.30 (Li 2018; -x asm20) to the human T2T-CHM13v2.0 (GCA_009914755.4; Nurk et al. 2022) and marmoset calJac240 (GCF_049354715.1; Hebbar et al. 2026) genomes. The assemblies *Ateles hybridus* (GCA_916098195.1), *Saimiri boliviensis* (GCF_048565385.1), *Aotus nancymaae* (GCF_000952055.2), *Pithecia pithecia* (GCA_028551515.1; DNA Zoo, Dudchenko et al. 2017), marmoset calJac4 (GCF_009663435.1; Yang et al. 2021) and *Macaca mulatta* T2T (GCF_049350105.2) were used as outgroups. The *A. macconnelli* assembly was aligned whole at base level (-c --eqx); the other howler assemblies were aligned to it in 5 Mb chunks.

**Calling and admission.** An association was called when one contig contained aligned blocks of ≥ 50 kb from two distinct reference chromosomes, each supplying ≥ 5% of the contig's aligned bases. Unplaced scaffolds were excluded. As a negative control, 40 chromosome pairs drawn at random from the autosome pairs not reported as associated (seed 20260910) were scored in the four nanopore assemblies of *A. caraya*, *A. discolor* 3273, *A. guariba* and *A. puruensis* in the human frame; 7 passed in at least one assembly and only 2, both later shown to be duplicated segments, in more than one, indicating that false positives are expected. Associations entered the catalog when supported by a second line of evidence: a second howler assembly, an outgroup genome or a painting report. A single-species association also entered when outgroups showed it to be derived. Joins through a third chromosome were excluded. One association that meets these criteria, HSA 2/4, was withheld because its only assembled join is questionable (Supplementary Text). The catalog (13 rearrangements and 14 duplications) is in Table S2, and the evidence for each association in Dataset S1.

**Painting records.** Painted associations were taken from Table 3 of Steinberg et al. (2014); rows with an empty chromosome label were read as a second piece of the segment above, so that segment was split in that taxon. The table lists 77 associations across eight taxa; its *A. macconnelli* column reports the multicolor painting of de Oliveira et al. (2002) and lists 23 associations. Entries were checked against the paper's own text: HSA 3/21 was removed from *A. pigra* and *A. palliata*, and HSA 3/15 from *A. pigra*. For *A. caraya*, Table 3 was compared with the independent map of Fan et al. (2015); the two agree on 11 associations (HSA 1/5, 2/20, 3/15, 3/21, 4/15, 4/16, 5/7, 8/18, 9/22, 10/16 and 14/15). A painted association was scored as detected when one contig contained ≥ 100 kb of both human chromosomes, and at arm scale when it contained ≥ 1 Mb of both. The 100 kb floor replaced the 5% contig-fraction rule, which fails on the long *A. macconnelli* contigs. Each painted association was classed as the same event, re-typed, recovered with an unreadable junction, a duplicated or mosaic join, or not recovered (Fig. S1).

**Rearrangement or duplication.** The human interval of the smaller tract was searched on every other contig of the same assembly (≥ 50% coverage). The home locus (the segment's original position) was tested for continuity across the interval, and copies were aligned to measure identity ($1 - NM$). Two copies aligning at > 99% identity were treated as haplotypes of one locus; lower identity indicated paralogs. An association was classed as a duplication when the home locus was intact. Background double coverage in random 100 kb windows was 0.2–0.8% per assembly. Of 40 classifiable association instances (one association in one assembly, scored on its best junction contig in the four nanopore assemblies), 19 of the 28 in which the smaller arm contributes less than 2 Mb of aligned sequence also carried that arm at its home locus, and none of the 12 with larger arms (HSA 4/15, 5/7, 10/16 and 5/11) did.

**Origin of duplicated segments.** For each copy, 10 kb on each side of every insertion junction was aligned (minimap2 -x asm20, up to 20 secondary alignments) to the seven howler assemblies and to *Ateles*, marmoset calJac240, *Saimiri*, *Aotus*, *Pithecia* and macaque. A junction was scored present when both flanks (≥ 2 kb each) aligned to one sequence within the howler junction interval plus 100 kb, and unjoined when both flanks aligned but never together. Base-pair sharing required a 2 kb window across each boundary to align (minimap2 -c -x asm5) ≥ 900 bp past the boundary on both sides at ≥ 95% identity. Copy-to-home identity was 1 − de (gap-compressed), weighted by aligned length (96–99% for copies that arose within *Alouatta*; 94% for the 46 kb HSA 1/5 copy, which is shared with *Ateles*), and relative age was the median copy-to-home distance across howlers divided by the howler–*Ateles* distance at the home locus. To test whether copies derive from existing duplicons, each copied interval was cut into 5 kb windows and mapped to CHM13; a window was paralogous if it had a second hit ≥ 1 kb at ≥ 90% identity. Copy number in marmoset was taken from the classification of each probe in calJac240, and intervals were checked against ape core-duplicon families (NBPF, NPIP, TBC1D3, RGPD, GOLGA, USP17L, SPATA31 and LCR16a).

**Copies in population data and reading frames.** Copy presence was tested with per-sample read depth (FORMAT/DP at variant sites with QUAL ≥ 30) in the population variant calls on the *A. caraya*, *A. discolor* 3273, *A. guariba* and *A. puruensis* 2397 assemblies (14, 18, 40 and 26 samples). For each copy, the median depth inside the copy (2 kb trimmed from each end) was divided by the sample's median depth in 400 random 20 kb windows and compared across samples; home loci were measured the same way. For copies in multi-copy regions, sample-to-sample variation was compared with the same samples' depth at 24–35 unrelated genome-wide windows of high depth. Genes overlapping copied segments (24 human MANE Select proteins, 9 wholly inside a segment) were located in the seven howler assemblies with miniprot 0.18 (-N 20 --outs=0.5), keeping hits ≥ 80% identical to human; a copy was intact when ≥ 90% of the protein aligned with no frameshift or premature stop (Table S4).

**Dating.** Events were dated by Dollo parsimony across 12 primate genomes (the six howler assemblies, *A. hybridus*, *Pithecia*, *Saimiri*, marmoset calJac240, *Aotus* and *M. mulatta*) on the topology (Pitheciidae, (Atelidae, Cebidae)). Blocks were MAPQ ≥ 30 and ≥ 50 kb, merged within 1 Mb, with boundaries clustered at 200 kb, and kept if ≥ 300 kb. An outgroup alone could not place an event at a node, and duplication hubs and subtelomeric blocks were removed. Dates were supplemented by the *A. macconnelli* assembly, outgroup junctions and painting records, assigned to the most recent common ancestor of carriers on the ASTRAL tree. At the platyrrhine root, parsimony recovered 26 linkage groups: six associations (HSA 2/16, 3/21, 5/7, 8/18, 10/16 and 14/15) and splits of HSA 1, 2, 3, 7, 8, 10, 15 and 16 (HSA 1 and 3 each in three pieces).

**Junctions.** Junctions were located in the marmoset frame, or in the human or macaque frame where marmoset carries the fusion. For each, 3 kb of each flank plus any insert was aligned (minimap2 -c -x asm20) to seven howler, two *A. palliata*, two *Ateles* and the marmoset assemblies, with flank ends placed by blastn and distant templates found by megablast (word size 16). Junctions were classified in order of precedence: repeat-mediated (HSP ≥ 200 bp at ≥ 85% identity); templated insertion (≥ 20 bp with a source within ±10 kb or elsewhere in the genome); untemplated insertion (≥ 10 bp); short insertion (1–9 bp); microhomology (≥ 2 bp);

blunt (0–1 bp). As a null, 500 synthetic joins of random *A. macconnelli* locus pairs were classified in the same way; 389 and 339 of them could be classified in the *Ateles* and marmoset frames. Each physical junction was counted once, however many assemblies carry it (58 distinct copy junctions after merging three repeated rows). Repeats were annotated with RepeatMasker 4.2.2 and the Dfam 3.9 primate library (Storer et al. 2021).

**Breakpoints across families.** Breakpoints of the HSA 10/16 inversion were located in each howler assembly, *A. hybridus* and *P. pithecia* from their alignments to calJac240, taking the alignment boundary ($\geq 300$ bp) nearest the expected parental breakpoint within $\pm 12$ kb, and compared at base-pair level. Inserts were traced against calJac240 and annotated with RepeatMasker. Agreement within Atelidae was measured in the uninverted, fused marmoset chromosome of calJac4 (NC_048394.1). Breakpoints of the HSA 5/7 inversion were placed in CHM13 from colinear blocks in every howler and both *Ateles* assemblies, and the shared junction was tested with spanning nanopore reads.

**Validation.** Breakpoints were accepted when $\geq 2$ howler assemblies agreed to the base pair, or when $\geq 3$ Nanopore or HiFi reads spanned the join as single alignments with MAPQ $\geq 20$ and $\geq 3$ kb of unique sequence on each side. Nanopore reads were mapped with minimap2 (-x map-ont -k19 -w19 --secondary=no) to the whole *A. macconnelli* assembly and to the sample's own assembly; HiFi reads with -ax map-hifi.

**Centromeres and fissions.** Fission breakpoints were called centromeric if within 1.5 Mb of the centromere of an unbroken genome (Jensen et al. 2026), with centromeres placed at marmoset satellite arrays and, for human, at hg38 acen bands.

***A. macconnelli* karyotype and join types.** Contigs $\geq 1$ Mb were reduced to colinear segments in the CHM13 and calJac240 frames (alignments MAPQ $\geq 20$, blocks $\geq 10$ kb, merged when target and query gaps were both $< 3$ Mb; runs $< 300$ kb dropped), and the chromosome count was derived as $62 - 2 \times 12$ fusions $+ 2 \times 4$ fissions $= 46$. Each parental end at a join was placed in the marmoset frame, with human used for chromosome ends and *Saimiri* and *Pithecia*, which are unfused at these sites, as further frames. Ends were classed as terminal, pericentromeric or interior from the nearest anchor block $\geq 200$ kb at windows of 1–5 Mb, and a class was reported when it held from 2 to 5 Mb and two frames agreed. Centromeres were placed at *A. macconnelli*'s own satellite arrays (57 arrays called from tandem-repeat period and composition, including alpha-like arrays at 170, 340 and 510 bp periods). Telomere-capped ends were those whose last 5 kb was $\geq 89\%$ TTAGGG/CCCTAA. Joins were labeled end-to-end (terminal–terminal), tandem (pericentromeric–terminal) or centric (pericentromeric–pericentromeric).

#### 4. Southern red howler amplification

In *A. puruensis* 2397, nanopore read depth (MAPQ $\geq 20$) against the *A. macconnelli* assembly was compared in 10 kb bins with that of the five other assembled samples. Runs of 50 kb blocks where 2397 exceeded their median by $\geq 1.5$ copies, with that median at 1.3–2.8, were called amplified; HiFi depth gave the same copy numbers. Junctions were defined from consecutive non-collinear read alignments (MAPQ ≥ 20, ≥ 1 kb) supported by ≥ 3 reads in 2397 and ≤ 1 read in any other sample. They were searched for in 19 other genomes by aligning each genome in 50 kb chunks (asm20) against a junction index. Targeted assemblies were made with hifiasm 0.25.0 (-l0; Cheng et al. 2021) and Flye 2.9.6 (--nano-hq --meta --keep-haplotypes), and assembled junctions were trusted only when spanned by ≥ 2 independent nanopore reads.

Samples were assigned to lineages from sampling locality (ENA sample records, with swapped latitude and longitude corrected for PRJEB104390, and NCBI BioSample records for our samples) and from genetic clustering. Relatedness was measured as pseudo-haploid read mismatch (two reads drawn per site, MAPQ and base quality ≥ 30) at polymorphic sites in 43 single-copy control windows, and samples were grouped by classical multidimensional scaling and average-linkage clustering. The southern cluster (16 samples: 4 *A. sara*, 3 *A. puruensis* and 9 labeled *A. seniculus* sampled in southeastern Peru) was compared with 35 northern seniculus-group samples and 11 *A. macconnelli*, after collapsing samples sequenced in both our and published data (Supplementary Methods 2). Two further *A. macconnelli* samples (ERS12091841, ERS12091845) were captured with an earlier probe set that lacked the amplified windows and were not re-screened. Two Peruvian samples (ERS28308063, ERS28308069) were excluded because most of their reads placed on *Ateles* in a competitive mapping test.

In the population screen, raw reads were mapped with minimap2 (-ax sr) to a capture set of 44 amplified windows, 43 matched control windows and 9 shared-junction contigs. Positions were masked unless every 100 bp tile mapped back to itself at MAPQ ≥ 30. Reads were counted if primary, MAPQ ≥ 20, ≥ 60 bp aligned and ≤ 4% mismatches. Extra copies were estimated as 2 × (median amplified/control depth ratio − 1), with 95% confidence intervals from 2,000 bootstrap resamples of window pairs. Carriers required a lower bound > 1.15 and ≥ 2 reads across the shared junctions; one sample with too little screen depth for junction reads (ERS28308039) was called from depth alone. Counts are after removal of duplicate samples.

#### 5. Phylogenomics and gene flow

**Gene and species trees.** Loci complete and single-copy in ten assemblies (the six howler assemblies, *Alouatta palliata* AloPal_v1_BIUU GCA_004027835.1, *Saguinus oedipus* ASM3183507v1 GCA_031835075.1, Callithrix jacchus calJac240_pri GCF_049354715.1, and *Ateles hybridus* ORGONE_01 GCA_916098195.1) were identified with BUSCO v6.0.0 against primates_odb12 in genome mode, using miniprot v0.18 to map genes and HMMER v3.4 to score candidates (Tegenfeldt et al. 2025; Li 2023; Eddy 2011). For each locus, sequences were collected for 110 samples: consensus sequences of 101 resequenced howlers built from filtered variant calls with bcftools v1.23 (the 103 in the variant calls minus 69_S55 and ERS12091846; Table S10), plus the six howler assemblies and the three outgroup assemblies. Sequences were aligned with MAFFT v7.526 (--auto; Katoh & Standley 2013), trimmed with trimAl v1.5.1 (-automated1; Capella-Gutiérrez et al. 2009) and used to infer a gene tree with IQ-TREE v3.0.1 (Wong et al. 2026), rooted on C. jacchus. Species trees were inferred with ASTRAL-IV in ASTER v1.23 (Zhang, Nielsen & Mirarab 2025), treating individuals as samples of their species, rooted on *C. jacchus*, with quartet support output by -u 3; A polytomy test was performed with ASTRAL-III (ASTRAL v5.7.8, -t 10; Zhang et al. 2018; Sayyari & Mirarab 2018), and trees were drawn with ggtree (Yu et al. 2017). Two gene tree sets were used, intersecting the lists of complete and single-copy genes across all 10 assemblies (n = 7,818), or excluding the lower-quality *A. palliata* assembly (n = 10,374).

**D statistics.** Patterson's D (Green et al. 2010; Durand et al. 2011) was computed from population allele frequencies over 11.9 million biallelic SNPs on 124 scaffolds with > 10,000 records, with the *Ateles* reference allele as outgroup. D is reported as D((P1, P2); P3), with positive values indicating excess allele sharing between P1 and P3; statistics from assembly genotypes, computed as (ABBA − BABA)/(ABBA + BABA) with P1 and P2 exchanged, are reported in the same orientation. Standard errors came from a delete-one jackknife over scaffolds; 5 Mb blocks gave the same result. Populations were *A. caraya* (13), *A. discolor* (13), *A. guariba* (28) and the seniculus group (26). From the assemblies, genotypes were called against marmoset calJac240 with minimap2 (-cx asm20 --cs) and paftools call (-L 10000 -q 20; SNVs only; Li 2018). D and the five-taxon D-FOIL statistics (Pease & Hahn 2015) were computed from these genotypes with a 5 Mb block jackknife.

**Windowed D.** To test whether excess allele sharing is spread across the genome, D was computed in 500 kb windows along the same scaffolds, discarding windows with fewer than 50 informative SNPs (4,901 windows retained) (Fig. 3G). Three configurations were computed: D((*A. caraya*, seniculus group); *A. discolor*), D((*A. caraya*, *A. discolor*); *A. guariba*), and, for comparison, D((*A. caraya*, seniculus group); *A. guariba*). Distributions were compared with Mann–Whitney U and Kolmogorov–Smirnov tests.

**Discordance tests.** Gene trees were rooted with *A. guariba* and pruned to one sample per species. The discordant-count test compared the frequencies of the two discordant topologies with a binomial test; the branch-length test compared the mean length of the two external branches of the sister pair between them with a Mann–Whitney U test (Suvorov et al. 2022), and internal branch lengths were compared in the same way.

**Admixture graphs.** Graphs were fitted with ADMIXTOOLS 2 (Maier et al. 2023) on f-statistics from 500,000 thinned SNPs (5 Mb blocks, no missing data), rooted with *Ateles*, with *A. hybridus* and *A. palliata* roots as checks. Graphs were compared by out-of-sample fit and find_graphs bootstraps.

**Approximate Bayesian computation.** Independent 50 kb loci without recombination were simulated with msprime (Baumdicker et al. 2022), one haploid sample per population, with a mutation rate of $1.25 \times 10^{-8}$. Models were compared over successive rounds, differing in backbone topology and in which lineages exchanged genes and in which direction; each gene-flow event was a single pulse. The split times are those of *A. discolor* and *A. ululata* ($t_{du}$), *A. caraya* and the seniculus group ($t_{cs}$), the *A. belzebul* complex and its sister lineage ($t_{bs}$) and the root ($t_{root}$). Priors (in units of $N_e$ generations) were: $t_{du} \sim U(0.02, 0.6)$; $t_{cs} \sim U(0.2, 3.0)$; $t_{bs} = \max(t_{du}, t_{cs}) + U(0.01, 0.5)$; $t_{root} = t_{bs} + U(0.01, 0.3)$; admixture proportion $\sim U(0.01, 0.95)$, with admixture time uniform within each model's window; and $N_e$ log-uniform on $(2 \times 10^4, 3 \times 10^5)$. Observed summary statistics were computed from the assembly genotypes. The final round compared four models (no gene flow; *A. caraya* into the ancestor of the *A. belzebul* complex; the reverse; and reciprocal) with 16,000 simulations (4,000 per model) of 3,000 loci. It used a full set of 29 statistics and a reduced set of 18, chosen in order of ANOVA F with pairwise $|\rho| \leq 0.9$. Models were chosen by random-forest classification (500 trees; Pudlo et al. 2016) and checked by rejection ABC on null-standardized statistics (tolerance 0.01). Fit was assessed by posterior predictive checks from prior-standardized acceptance (200 draws). Two earlier rounds tested the presence of gene flow and its donor: a five-population round compared 6 models (5,000 simulations each, 3,000 loci, 21 statistics of which 14 were kept after pruning), and a six-population round compared 12 models (1,000 loci, 26 statistics) after adding the second *A. discolor* genome, NG1520 (Supplementary Text, Approximate Bayesian computation). Prior-standardized and LDA-projected rejection were not used for model choice, because D is heteroscedastic under the gene-flow models.

#### 6. RNASE1 and L/M opsin arrays

**RNASE1 architecture.** RNASE1 and RNASE6 were located with miniprot (Li 2023; -N 20 --outs 0.3) using human RNase proteins, in ±60 kb windows of all seven howler assemblies and in *Ateles geoffroyi* (GCA_023783555.1) and *Ateles belzebuth* (GCA_057808415.1) (Fig. S4A). Breakpoints were located with minimap2 (asm20) against the *A. guariba* region, refined with blastn, and scored with 120 bp probes crossing each join (≥ 94% identity). Junctions were tested with each sample's own long reads under the criteria in Supplementary Methods 3. For *A. palliata*, reads were captured with minimap2 (-x sr) against a repeat-masked *A. guariba* and *A. puruensis* bait, aligned with bwa mem to the direct and inverted arrangements, and scored for split reads and read pairs crossing each junction. Copy number of the 4.8 kb segment that the inverted arrangement lacks (two copies in the direct arrangement of *A. guariba*, one in the inverted arrangement) was estimated from depth and paralogous-variant density. Repeat annotations and element divergence from consensus came from RepeatMasker 4.2.2 with Dfam 3.9.

**Conversion and dating.** Paralog p-distance was computed in 500-column windows (step 250) along MAFFT-aligned units, and per-site classes identified positions fixed between paralogs (six substitutions and a one-codon indel, within precursor codons 32–67). Coding sequences were aligned with protein guidance (mafft --localpair --maxiterate 1000) and back-translated, and dS was estimated with yn00 (Yang 2007). Gene trees were built with IQ-TREE (ModelFinder, 1,000 ultrafast bootstraps), rooted on *A. hybridus*. The RNASE1 tree in Fig. S4F was built from the coding sequence of each copy, with *A. geoffroyi*, *A. palliata* (GCA_004027835.1) and marmoset calJac240 RNASE1, aligned with MACSE v2.07 (Ranwez et al. 2018) and inferred with IQ-TREE (GTR+F+G4, 1,000 ultrafast bootstraps), rooted on marmoset. The duplication was dated from non-overlapping 500-column windows in which, in at least six of seven genomes, the two copies differ more from each other than from their counterparts in other species. Because windows were selected on this criterion, windows where the copies happen to be more divergent are favored, so the estimate may be biased toward older ages. Copy divergence in these windows was expressed relative to the howler–*Ateles* distance, with 95% intervals from 1,000 bootstrap resamples of windows, and calibrated with an *Ateles–Alouatta* split of 13–20 Ma (Perelman et al. 2011; dos Reis et al. 2018; Kumar et al. 2022), a range that includes the genome-wide estimate of 17.3 Ma (15.7–19.0; Kuderna et al. 2023).

**Colobine RNASE1.** RNASE1 copies in colobine assemblies (Table S7) were located with miniprot, and ±15 kb around each copy was aligned with MAFFT together with the single *Macaca* locus. Trees were built in windows of 1 kb of *Macaca* sequence with ≥ 60% non-gap columns using IQ-TREE (-m HKY+G -B 1000), rooted on *Macaca*; only windows interior to the duplicated unit were interpreted. For *Colobus angolensis*, HiFi (SRR40728326) and nanopore (SRR40728293) reads from the T2T project (PRJNA1501439) were streamed and mapped with minimap2 (map-hifi or map-ont, --secondary=no) against a bait of the *C. guereza* and *Macaca* loci. Reads with ≥ 5 kb (HiFi) or ≥ 10 kb (nanopore) aligned were assembled with hifiasm (Cheng et al. 2021). The copy sequences were then polished by mapping the captured HiFi reads to the draft contig (minimap2 -x map-hifi) and calling a consensus with samtools consensus (Danecek et al. 2021). In windows interior to the duplicated unit, the four copies of *Colobus guereza* and *C. angolensis* formed a clade with bootstrap support ≥ 70 in 10 of 12 windows and grouped by copy type across the two species, whereas no window grouped African with Asian copies by type. This is the pattern expected if RNASE1 was duplicated independently in African and Asian colobines; a single origin followed by conversion of the whole unit on the African stem cannot be excluded.

**Opsin array structure.** The *A. macconnelli* array (GWHJJGU00000041.1:17,165,001–17,390,000) was compared with *A. geoffroyi* (JAKFHY010000154.1), *A. hybridus* (CAJZLT010000046.1), marmoset calJac240 and CHM13 (Fig. S5). Genes were placed with miniprot using human OPN1LW, OPN1MW, TEX28, TKTL1, MECP2 and FLNA, and the locus control region as the homolog of CHM13 chrX:152,414,196–152,414,796. Units were defined by self-alignment and alignment to *Ateles* (minimap2 asm20), and the human unit length from CHM13 self-alignment. Repeats were annotated with RepeatMasker 4.2.2 using a de novo howler library plus human Dfam consensi, and the CHM13 RepeatMasker track for human.

**Opsin genes in primate assemblies.** Human OPN1LW and OPN1MW were aligned to 48 primate assemblies (Table S7) with miniprot 0.18 (-G 200k -p 0.5 -N 20); for non-T2T ape assemblies only chrX and unplaced scaffolds were searched. A copy was a locus ≥ 75% identical to either protein, and tuning-site residues (116, 180, 230, 233, 277, 285, 309) were read from the alignment. The array span was defined by aligning the CHM13 M unit and the *A. macconnelli* unit within ± 150 kb of each copy, and was scored contiguous with no gap inside the span and ≥ 20 kb gap-free on both sides. Catarrhine and howler assemblies passed when they carried ≥ 2 genes; non-howler platyrrhines, which carry one gene, were excluded. A collapsed gene was scored as mixed when it combined L-type (S180, Y277, T285) and M-type (A180, F277, A285) residues, compared with the pure L and M genes in the same species' T2T assembly. Results are in Fig. S6.

**Opsin conversion.** The *A. palliata* junction was tested by capturing reads on a 1.5 kb unique bait and classifying them against junction and unjoined templates; a read supported the junction if it extended $\geq 30$ bp on each side. In each assembled sample, locus reads (HiFi and nanopore) were mapped to the *A. macconnelli* second unit with 150 kb of flanking sequence. Segments were typed M or L at 113 diagnostic SNVs ($\geq 55\%$ vs $\leq 45\%$), extended iteratively over paralogous sites, and called by $\geq 0.7$ majority consensus. Trees of each segment were built with IQ-TREE (GTR+F+G4, 1,000 ultrafast bootstraps), rooted on marmoset. Homogenization ages were estimated as the M–L distance at flanking sites (excluding coding sequence $\pm 50$ bp), divided by the howler–*A. geoffroyi* distance and multiplied by a split time of 13–20 Ma, with 95% intervals from a 1 kb block bootstrap (2,000 replicates).

**Opsin copy number.** Short reads were mapped (minimap2 -ax sr) to a capture set comprising one collapsed unit in the *A. macconnelli* frame with $\pm 100$ kb of X-linked flanking sequence, eight X-linked and eight autosomal control regions. Positions were masked unless every 100 bp tile mapped back to itself at MAPQ $\geq 30$. Reads were counted if primary, MAPQ $\geq 20$, $\geq 60$ bp aligned and $\leq 4\%$ mismatches. Depth was summarized in 1 kb windows with $\geq 500$ unique bp, excluding the tuning block and windows above three times or below one third of the class median. Unit copy number was the GC-stratified (five bins) ratio of unit to flank depth, with 95% intervals from 2,000 bootstrap resamples of windows, combined across sequencing runs by inverse-variance weighting. Sex was assigned from X:autosome depth (male if $< 0.7$). An expanded array required a lower bound $> 2.5$ units and at least one of three further lines of evidence:

- excess reads across the unit-to-unit junction (one-sided binomial test, $P < 0.05$, with the two-unit expectation calibrated on two-unit samples);
- L-read excess at codons 116, 180, 233, 277 and 285 (binomial test against 1:1, $P < 0.01$, base quality $\geq 20$);
- copy-differentiating variant fractions (mixture log-likelihood difference $\geq 10$).

Of 174 short-read genomes screened (88 ours, 35 from PRJEB59576 and 51 from PRJEB104390), five were excluded: one mixed sample (ERS12091853), two whose reads placed mostly on *Ateles* (ERS28308063, ERS28308069; probably contamination or mislabeling) and two with too little depth. Duplicate samples were identified by a joint pileup (MAPQ and base quality $\geq 20$) over 59 single-copy control windows (311,580 polymorphic sites), scored by pairwise expected read mismatch against replicate runs of one sample (0.042–0.056); all 18 of our *A. seniculus* matched a published genome at replicate level, and the published copy was dropped. This left 151 samples, of which 77 were male; *A. palliata* (SRR9987985) was analyzed in addition.

Frequency intervals are Clopper–Pearson. Counts are after removal of duplicate samples. Per-sample copy-number calls are in Dataset S2.

#### 7. Gene loss, expansion and substitution

**Protocol and calling.** Human MANE Select v1.5 proteins (Morales et al. 2022) were projected onto each assembly with miniprot 0.18 (Li 2023; --gff -N 5), keeping the best hit per gene by coverage × identity. Genes were restricted to the TOGA2 ancestral placental set (15,120 genes; Malovichko et al. 2026) and to those intact in at least one outgroup. A gene was intact at ≥ 60% identity and ≥ 90% query coverage with no frameshift or premature stop, and lost otherwise. Genes with no model were treated as unassembled rather than lost, and a call was counted in a comparison only if every member was assembled. Human genes whose models overlapped by ≥ 50% were counted as one locus.

**Expansions.** Copies were found in a separate miniprot run (-N 30 --outn 30 --outs 0.4) and counted if ≥ 80% identical over ≥ 40% of the query, retaining at least half the parental introns. Copies on gap-free segments < 100 kb were excluded, as were haplotigs (≥ 90% of the shorter window at ≥ 99% identity; minimap2 -x asm5). An expansion was one copy in the outgroup and ≥ 2 in the assembly.

**Substitutions.** A substitution was a residue that differs from both the outgroup and human, at a position aligned in every compared assembly, in genes ≥ 100 amino acids that were intact and 1:1 in all of them.

**Accuracy screen.** We drew 5,000 BUSCO primates_odb10 groups at random (seed 42) and searched them with HMMER 3.4 (Eddy 2011) against macaque T2T proteomes. After filtering, 3,944 proteins were projected onto each assembly with miniprot. Assemblies were scored by private interior frameshifts per 1,000 genes found, as an excess over the best assembly in the clade. Assemblies with an excess of ≥ 96 private frameshifts per 1,000 genes were excluded. The cutoff is the geometric mean of the excess of the worst howler assembly kept (*A. guariba*, 66.3) and of *A. caraya* (139.5); across clades it excluded *A. caraya*, *M. assamensis* and *M. nigra*, the *N. siki* nanopore assembly and the coyote Cla-1 assembly.

**Panels and recurrence.** Panels, outgroups and independent assemblies are listed in Table S7:

- *Alouatta*: *A. puruensis*, *A. macconnelli*, *A. discolor*, *A. ululata* and *A. guariba*; independent assembly *A. discolor* NG1520; outgroups *Ateles belzebuth* GCA_057808415.1 (unpublished) and *A. geoffroyi* GCA_004024785.1 (Zoonomia Consortium 2020).

- *Macaca*: seven assemblies, averaged over all five-assembly subsets: *M. mulatta* T2T-MMU8v2.0 (GCF_049350105.2; Zhang et al. 2026), *M. fascicularis* T2T-MFA8v1.1 (GCF_037993035.2; Zhang et al. 2025), *M. nemestrina* MT5 (GCA_965153045.1; Porsborg et al. 2025), *M. thibetana* (GCF_024542745.1; Zhang et al. 2022), *M. cyclopis* (GCA_026956025.1; Chiu et al. 2023), *M. sylvanus* (GCA_059928145.1; unpublished) and *M. silenus* (GCA_023807365.1; Shao et al. 2023). Independent assembly: *M. nemestrina* VGP haplotype 1 (GCF_043159975.1; unpublished, Vertebrate Genomes Project; Rhie et al. 2021). Outgroups: *Papio papio* (GCA_965153135.1; Porsborg et al. 2025) and *Theropithecus gelada* (GCA_003255815.1; Chiou et al. 2022).

- Hylobatidae: five assemblies: *Symphalangus syndactylus* T2T (GCF_028878055.3; Yoo et al. 2025), *Nomascus leucogenys* (GCA_030221915.1; Mao et al. 2024), *Hoolock leuconedys* (GCA_047372625.1; Hartley et al. 2025), *Hylobates pileatus* (GCA_021498465.1; Shao et al. 2023) and *H. moloch* (GCF_009828535.3; Escalona et al. 2023). Independent assembly: *N. leucogenys* KCB93007 (GCA_040113115.1; Luo et al. 2024). Outgroups: *Pongo* T2T (GCF_028885655.2) and chimpanzee T2T (GCF_028858775.2) (Yoo et al. 2025).

- *Myotis*: five assemblies: *M. evotis* (GCA_056320405.1), *M. californicus* (GCA_056320955.1) and *M. lucifugus* (GCA_048340685.1) (Vazquez et al. 2026), *M. nattereri* (GCF_964212035.1; Ménage et al. 2026) and *M. pilosus* (GCA_036010255.1; Hua et al. 2024). No independent assembly was available. Outgroups: *Eptesicus* (GCF_027574615.1) and *Neoeptesicus* (GCA_054644445.1), both unpublished.

- Canids: four assemblies: dog ROS_Cfam_2.0 (GCA_062019780.1; unpublished), *C. aureus* (GCF_053574225.1, since replaced by version .2; Winter et al. 2026), *Cuon alpinus* (GCA_060956735.1; Wu et al. 2026) and *Lycaon pictus* (GCA_040955705.1; Kliver et al. 2025). Independent assembly: dog LK_Cfam_Beagle_1.1 (GCA_044048985.1; unpublished). Outgroups: *Vulpes* (GCF_048418805.1; unpublished) and *Urocyon* (GCA_032313775.1; Armstrong et al. 2024). The dog assemblies CanFam3.1 (GCF_000002285.3; Lindblad-Toh et al. 2005; Hoeppner et al. 2014) and Dog10K_Boxer_Tasha (GCF_000002285.5; Jagannathan et al. 2021) were used only in the read checks.

Recurrence in k assemblies is the mean number of calls shared by all members of a k-assembly subset, averaged over subsets, divided by the mean number of calls per assembly; for $k = 2$, this pools all pairs.

**Branch-length expectation.** Because a call counts as derived only if it differs from both the outgroup and human, a true fixed difference in assembly *a* lies on the path from the outgroup split to *a* (length $T_{stem}$), and assembly *b* shares it if it arose before their common ancestor. The expected shared fraction is therefore $1 - T_{ab}/T_{stem}$ for a pair and $1 - T_{crown}/T_{stem}$ for all assemblies, using TimeTree 5 ages (Kumar et al. 2022; *A. seniculus* standing in for *A. puruensis*), and the same geometry applies to fixed losses under a constant per-gene rate. We also computed expectations from each pair's observed amino acid sharing and, for *Alouatta*, from synonymous differences read from the assemblies at the same positions, polarized with *Saimiri*. Observed/expected recurrence of losses was 0.31 (*Alouatta*), 0.42 (*Macaca*), 0.52 (Hylobatidae), 0.82 (*Myotis*) and 0.81 (canids) (Table S8), and close to 1 for near-complete assemblies (1.01 for both macaque T2T genomes, 0.94 for dog ROS_Cfam_2.0, 0.85 for the siamang T2T). *Alouatta* has the smallest crown/stem age ratio (0.30), so normalizing for clade age widens its deficit. The model assumes constant rates and ignores incomplete lineage sorting and introgression.

**Verification of shared losses.** A shared loss was verified when every panel assembly had an identical gene-disrupting mutation (lesion; same class and net frame, ± 2 codons) in the middle 80% of the coding sequence; the independent assembly had it or lacked an intact copy; and neither outgroup shared it. Whole-gene deletions required joined syntenic flanks and support from a second caller. Verified losses are listed in Table S9.

**Long-read tests.** Lesions were tested against each sample's own long reads, aligned with minimap2 2.30 (-ax map-hifi or map-ont). Up to 50 single-assembly lesions were sampled per assembly (one per gene). Results are in Table S6A. For *A. puruensis*, every loss shared by the final panel that has a locatable lesion in this assembly was tested (64 lesions after merging those at one locus; the whole-gene deletion of *ASIP* has no lesion to test). A lesion was scored from ≥ 3 reads with MAPQ ≥ 20 spanning the site ± 5 bp, and was supported if ≥ 70% and contradicted if ≤ 30% of those reads carried it. Because many sites have low depth (median 5 for *A. puruensis*), we also tested whether contradicted lesions could be heterozygous: for each, the binomial probability of the observed number of carrying reads at an allele fraction of 0.5, and, across all tested lesions, a three-component binomial mixture (assembly error, heterozygous, true loss) fitted by maximum likelihood with bootstrap intervals (Dataset S3).

**Long-read tests of substitutions.** For each assembly with long reads, 60 substitutions found only in that assembly (ancestral in every other panel member) and 60 genus-wide substitutions (the same derived residue in every member) were sampled, one per gene and ≥ 1 kb apart (100 of each, rather than 60, for the howler assemblies; seed 20261012). Reads were counted if primary or supplementary, MAPQ ≥ 20, not duplicates and spanning the codon ± 5 bp. Each read was scored as carrying the derived residue, the outgroup or human residue, or neither. Sites with < 3 reads were uninformative; otherwise, a site was supported when ≥ 70% of reads carried the derived residue, contradicted when ≤ 30% did, and mixed in between. Because the assemblies are single-haplotype, mixed sites were interpreted as heterozygous. The reads also built or polished the assemblies, so contradicted fractions are lower bounds; this applies most to *A. macconnelli*, whose assembly was built from the same HiFi reads, so its 0% contradicted is not an independent test.

**Benchmark against near-complete genomes.** In each non-howler clade, a near-complete genome of a panel species served as benchmark: *M. mulatta* T2T-MMU8v2.0 (GCF_049350105.2) and *M. fascicularis* T2T-MFA8v1.1 (GCF_037993035.2), scored separately; *Symphalangus syndactylus* T2T (GCF_028878055.3); *Myotis evotis* (GCA_056320405.1; 124 contigs); and dog ROS_Cfam_2.0 (GCA_062019780.1). No comparable howler genome exists. For every subset of k panel assemblies excluding the benchmark, we took the genes called lost in all k members that were in the outgroup-filtered gene set and had a model in every member and in the benchmark, and report the fraction also called lost in the benchmark, averaged over subsets (Fig. S7; Table S6B). Five non-benchmark assemblies were available in macaques, four in gibbons and *Myotis*, and three in canids, so canids reach only k = 3.

**Long-read datasets.** Read validation used each sample's own reads (Table S7), including *M. auriculus* (GCA_056320785.1; Vazquez et al. 2026): HiFi reads of the five howlers with ONT assemblies (SRR38321360, -62, -66, -68, -70) and of *A. macconnelli* (CRR3129063, CRR3129064); HiFi reads of *M. nemestrina* MT5 (ERR14376437), *N. leucogenys* (SRR21642079, SRR21642081; with ONT SRR21803681 as a cross-check), *M. evotis* (SRR26667393), *M. californicus* (SRR26667385), *M. auriculus* (SRR26667384) and *C. aureus* (SRR33459363); and nanopore reads of the dog of ROS_Cfam_2.0 (SRR40904057). The dog assemblies CanFam3.1 and Dog10K were checked with Illumina reads of the same sample (SRR13131602, SRR13131603) and are reported separately. Non-howler reads were streamed (fastq-dump -Z) into minimap2 against repeat-masked windows of ± 20 kb around each tested site (--sam-hit-only), and captured segments were re-mapped to the whole assembly so that the rest of the genome served as a decoy. Howler reads were aligned genome-wide with minimap2 2.30 (-ax map-hifi --secondary=no); only HiFi reads were used for howlers, because nanopore reads share the assemblies' homopolymer errors.

**Other checks.** Derived states in *A. palliata* were scored from reads mapped with minimap2 (-ax sr) to the *A. macconnelli* copy of each lesion, under the same rules. Released TOGA2 calls (Kirilenko et al. 2023; Malovichko et al. 2026) served as an independent caller, with intact = FI/I, strict loss = L and lenient loss = L/UL.

**TOGA2 across mammals.** Released TOGA2 gene-level calls against hg38 (Malovichko et al. 2026; 1,176 mammal assemblies; downloaded 10 Oct 2026) were scored with FI or I as intact, L as a strict loss and L or UL as a lenient loss; other classes were neutral, and a gene counted in a subset only if it was assembled in every member. Assemblies of the same sample (same BioSample, or same species and isolate, individual, strain or breed) were collapsed, keeping the assembly with the fewest TOGA2 inactivated ancestral genes (ties broken by contig N50). Genera with ≥ 4 assemblies from ≥ 2 species were included (n = 57), with one assembly per species, adding assemblies of other conspecific samples in genera with fewer than four species. Genes had to be intact in the best assembly (long-read, with the fewest TOGA2 inactivated ancestral genes) of another genus in the same family (or order). Sharing was the number of genes lost in at least one of four assemblies and intact in none (all four assembled), divided by the mean single-assembly count, averaged over all four-assembly subsets (or 2,000 random subsets). Genus × rule combinations with $< 30$ mean single-assembly calls were dropped, leaving 52 genera for strict and 57 for lenient losses (Table S6C).

### Supplementary Text

#### Karyotype evolution: supporting detail

##### *The catalog of 27 associations*

Twenty-seven associations passed the admission criteria (Table S2, Fig. S1). Thirteen are rearrangements: two ancestral eutherian associations (HSA 3/21 and 14/15), nine fusions (HSA 2/16, 5/7, 8/18 and 10/16, ancestral platyrrhine; 4/15, atelid stem; 1/20, 7/8, 19/22 and 7/14, within *Alouatta*), one reciprocal translocation (HSA 5/11) and the X2 sex-chromosome association (HSA 3/15). Fourteen are duplicated segments. Events were dated by parsimony across 12 primate genomes; Table S2 gives the basis for each. HSA 3/21, joined in four platyrrhine outgroups with the junction at the same position in all seven howler assemblies (resolved to a kilobase-scale interval), and HSA 14/15, carried by macaque, are ancestral eutherian associations split later in catarrhines and hominoids (Froenicke 2005). The HSA 4/15 junction is identical to the base in *Ateles* and six of the seven howler assemblies, dating it to the atelid stem. The five associations joined at arm scale only in *A. macconnelli* (HSA 1/20, 7/8, 19/22, 7/14 and 3/15) are dated from painting and outgroups, because their junction intervals (0.25–13.6 Mb) are unassembled or repetitive and no outgroup joins them (Consigliere et al. 1996; de Oliveira et al. 2002; Steinberg et al. 2014).

HSA 5/11 is the only rearrangement that sequence resolves between two closely related howlers. Both reciprocal products are read in *A. puruensis*, while the parental loci are unjoined in *A. macconnelli*. Painting reports 5/11 in *A. arctoidea* and *A. sara*, so the translocation arose within the red howlers (*A. seniculus* group) after *A. macconnelli* diverged. The 5/11 painted in *A. belzebul* is a different event: long reads from the *A. belzebul*-complex, *A. guariba* and *A. caraya* samples span both parental loci intact.

##### *Reconciliation with chromosome painting*

Recovery of painted associations (Fig. S1, Table S2) tracks assembly contiguity. The *A. macconnelli* assembly (Liu et al. 2026) detected 20 of the 23 associations painted in that species, 11 of them at arm scale (de Oliveira et al. 2002; Steinberg et al. 2014). Of the 11 associations on which two studies of *A. caraya* agree (Steinberg et al. 2014; Fan et al. 2015), the *A. caraya* assembly recovered five (HSA 3/21, 4/15, 5/7, 10/16 and 14/15); HSA 3/15 and 8/18 are joined only in *A. macconnelli*, two are represented only by small duplicated segments on the same chromosome pair, and two were not detected. Most associations that were not detected are restricted to one or a few taxa and lie in pericentromeric intervals that 10–20 Mb nanopore contigs do not cross. One painted label can cover more than one event (5/11 above; 1/5 below), and a painted absence can hide a retained junction: painting places HSA 21 on a different chromosome in the Mesoamerican species (Steinberg et al. 2014), yet both *A. palliata* assemblies carry the ancestral 3/21 junction, joined to a duplicated ~220 kb pericentromeric piece of HSA 21.

##### ***HSA 2/16: an ancestral fusion followed by an Alouatta-stem fission***

In every howler assembly that carries it, the contig bearing 16q begins with about 1.5–1.6 Mb of inverted HSA 2 sequence spanning 2.8 Mb of human chromosome 2, and 16q begins at the same position in *Saimiri*, *Aotus* and *Pithecia*. The remnant is below painting resolution, so painting scored the association as lost in howlers and owl monkeys (de Oliveira et al. 2012). The fission junction on the HSA 2 side (J2a; Table S3) is identical in all seven howler assemblies and absent from every outgroup, placing the fission on the *Alouatta* stem. After the fission, the 16q chromosome ends 0.7 Mb from the position of the marmoset centromere, and this new end has telomeric repeat in both *A. macconnelli* and *A. puruensis* (confirmed with HiFi reads).

##### ***HSA 5/7, HSA 10/16 and the HSA 1/5 block***

The ancestral platyrrhine HSA 5/7 fusion joined the end of the long arm of HSA 5 to the end of the short arm of HSA 7. *Aotus* places the terminal megabase of 5q within 12–17 kb of the first megabase of 7p; *Pithecia* retains the original junction in the chromosome interior; and in marmoset the junction has become the chromosome 2 centromere, 2.6 Mb of duplicated sequence and alpha satellite without a telomeric array (Hebbar et al. 2026). The fused chromosome carries three distinct inversion breakpoints on HSA 5, most simply explained by independent inversions in three lineages: 160.87 Mb in *Ateles* and all howlers, 157.57 Mb in the cebids (marmoset, *Saimiri* and *Aotus*), and 150.6 Mb in *Pithecia*. At each coordinate only the lineage named breaks; every other genome, macaque included, aligns through it. Only the HSA 5 ends can be compared: all lineages break near HSA 7 5.90–6.84 Mb, inside a segmental-duplication zone at 7p22.1 that no platyrrhine aligns through, so the HSA 7 endpoints cannot be compared.

In marmoset, the HSA 10/16 arm boundary is the centromere (Richard et al. 2000). Every HSA 10/16 breakpoint detected in howlers instead derives from a later 36 Mb inversion, whose two junctions are identical in all seven howler assemblies. *Pithecia* carries a similar alternating arrangement (de Oliveira et al. 2012; Dumas & Mazzoleni 2017), but its breakpoints lie about 50 kb from the atelid breakpoint on HSA 10, where the *Pithecia* junction holds a 4.7 kb copy spanning the atelid breakpoint, and 1.2 Mb away on HSA 16. Within Atelidae the same ends agree to 14 bp and 0 bp across 13–20 Myr (Perelman et al. 2011; dos Reis et al. 2018; Kumar et al. 2022), so the offsets may indicate independent events.

One of the two oldest duplicated segments lies on the same HSA 5/7 chromosome: a block at HSA 5 position 157.66 Mb, with a junction identical to the base in all seven howler assemblies and present in both *Ateles* assemblies, that contains a 46 kb copy of an HSA 1 arm end. Its divergence from the home locus is 1.4–1.6 times the howler–*Ateles* divergence, so the copy predates the split of the two genera. Only the *A. puruensis* assembly joins the HSA 1 arm to the block, through a copy whose ends are confirmed by HiFi reads but whose internal structure no read confirms (no nanopore read spans the 50 kb repeat; 0 observed, 0.5 expected), while HSA 5 runs continuously through the block in four other howler assemblies. We report the attachment as a candidate rearrangement and do not count it.

##### *Junction architecture*

Junctions were classified by sequence and compared with 500 synthetic random joins classified by the same pipeline (Table S3). Each distinct junction was counted only once and near-identical junctions of paralogous copies were merged. Of the 58 distinct junctions of the duplicated segments, 19 contain a templated insertion and 4 are blunt, against 6–14% templated and 41–50% blunt among random joins. Of the seven rearrangement junctions resolved to the base, four are simple joins: both products of the HSA 5/11 translocation (breakpoints 6 bp apart on HSA 5 and 2 bp on HSA 11, 0–1 bp inserted), the first HSA 10/16 inversion junction (1 bp) and the atelid HSA 5/7 inversion end (3–12 bp). None has excess microhomology, a repeat shared by the parental loci, or a telomeric array (Mudry et al. 2007). The other three hold kilobase-scale insertions: at HSA 4/15, a 478 bp templated copy of nearby sequence beside a LINE-1 fragment, within a 1.7–2.2 kb mosaic insertion (Table S3), with an L1 present at both parental breakpoints; at the second HSA 10/16 junction, a 13.8 kb insert containing a provirus and other transposable elements; and at HSA 2/16, the pericentromeric unit described above. Templated insertions are consistent with template switching during replication (Lee et al. 2007; Hastings et al. 2009), and blunt joins with end-joining; no junction shows recombination between long homologous segments.

##### *Duplicated segments*

Thirteen of the duplicated copies span 118–274 kb, and the HSA 1/5 copy 46 kb. The twelve copies that arose within *Alouatta* are 96–99% identical to the home locus (gap-compressed identity), 0.22–0.83 times the howler–*Ateles* divergence; the HSA 1/5 copy is 94% identical, and HSA 3/12, which is shared with *Ateles*, has no intact home locus in howlers. Node ages, set from the outgroups and from *A. palliata* and *A. guariba* carriers, are minima: the genus crown for HSA 1/18, 2/3, 3/17, 4/13, 9/10 and 10/15; the crown of the South American howlers for HSA 4/11, 8/10, 9/17 and 16/17; the *A. belzebul* complex with *A. caraya* and the red howlers for HSA 2/8 and 7/18; and the atelid crown for HSA 1/5 and 3/12. Nanopore reads with at least 3 kb of unique anchor span the copy junction in at least one sample for 12 of the 14. The HSA 7/18 junction is crossed only by reads without a unique anchor, and HSA 8/10 cannot be tested, because spanning it would require reads of 68–120 kb. In population data, each copy was present at similar relative depth in every sample of the species carrying it (98 samples from four species). Copies inside regions that hold further unassembled copies varied between samples, but the same samples also varied at unrelated high-depth windows elsewhere in the genome, so this variation is not specific to the copies. One copy segment, HSA 8/10 in *A. caraya*, ranged from absent in one sample to about twice the usual depth, and a 27 kb piece of a HSA 16/17 home locus is deleted in four *A. caraya* samples. Most duplicated genes are disrupted (Table S4): 58 of 86 full-length gene copies carry a frameshift or premature stop, compared to 16 of 129 for the same genes elsewhere. In the other oldest copy (HSA 3/12), also shared with *Ateles*, *ZNF619* and *ZNF620* are disrupted in all seven assemblies, including the HiFi *A. macconnelli* assembly, whereas *ZNF621* is intact in all seven and *RPL14* in five. Expression could not be tested. Their sources are single-copy in marmoset and, except HSA 10/15, in human: unique euchromatin rather than the duplicon families that seed most ape duplications (Jiang et al. 2007).

##### ***Reconstruction of the A. macconnelli karyotype***

Of the *A. macconnelli* chromosomes (Liu et al. 2026; Fig. S2), eight are complete in sequence, from telomere to telomere or from centromere to telomere; twelve are sequence arms joined at centromeric satellite or by painting; and three rest on painting that conflicts with the assembly. A fourth, chromosome 15, also conflicts with painting but is supported in sequence (all four are marked † in Fig. S2). The reconstructed complement, 21 autosome pairs plus X1 and X2 ($2n = 46$), matches the reported $2n = 47–49$ once the one to three microchromosomes are set aside (Steinberg et al. 2014). From the $2n = 62$ atelid ancestor, the count is $62 - 2 \times 12 + 2 \times 4 = 46$. The four fissions are the Alouatta-stem fission adjacent to the ancestral HSA 2/16 junction and three on the *A. macconnelli* branch. The twelve fusions are the South American HSA 3/15 (X2), three on the red howler lineage and eight on the *A. macconnelli* branch, where each of the three fissions is paired with a join of the released arm, amounting to whole-arm translocations. Twelve of the sixteen changes have their junction or new end in sequence. The other four rest on painting alone, and of these, three conflict with the assembly, which joins 22q to 13 through 7.3 Mb of satellite and 9 to 6p through 14.6 Mb of satellite where painting places 19q with 13, 22 with distal 1p, and 6q with 1q. No read crosses satellite of this length; the conflict may reflect assembly paths through satellite or whole-arm polymorphism, which Hi-C or a karyotype of the sequenced individual could resolve. Table S2 lists associations, pairs of human chromosomes joined on an assembled contig with a second line of evidence, so fissions enter it only where they cut an existing association (HSA 2/16). Of the twelve fusions, five are catalog entries (HSA 3/15, 1/20, 7/8, 19/22 and 7/14). Four are known only from painting, with no contig joining the painted arms (HSA 10/11, 1p/22, 13/19q and 1q/6q; HSA 13 and 19 meet only through HSA 22). Two rejoin pieces of chromosomes already associated in the ancestor: the 10p|16p end-to-end join, which has no second line of evidence, and the centric 10q-16p/16q chromosome. The last, HSA 2/4, was not admitted, although painting reports it in *A. guariba*, *A. sara*, *A. arctoidea* and *A. macconnelli* (de Oliveira et al. 2012), which formally meets the admission rule. No other assembly carries the join, and in *A. macconnelli* the two arms meet only through a 1.1–1.3 Mb mosaic block that no read can span and that may be an assembly path through repetitive sequence. Its painting carriers, *A. guariba* and the *A. seniculus* group, but not *A. caraya* or the *A. belzebul* complex, would also make it the only association that needs independent origins or incomplete lineage sorting to fit the species tree.

The species-level joins that can be typed are mostly end-to-end (HSA 8/7, 10p/16p, 19/22) or tandem (HSA 7/14), with one centric pair; HSA 1/20, 3/15 and the older 4/15 join interior positions. All four fissions within *Alouatta* lie within 1.5 Mb of the centromere of an unbroken genome, the criterion for a centromeric fission (Jensen et al. 2026). These are the HSA 2/16 fission on the stem and three on the *A. macconnelli* branch: the split of the 16/10/16/10 chromosome at the HSA 10 centromere (0.87 Mb away), and the splits of HSA 19 (a candidate, seen in one assembly) and HSA 6. For HSA 19 and HSA 6, the breakpoint interval overlaps the centromere of the matching marmoset chromosome (chromosomes 22 and 4). The HSA 6 break lies 29 Mb from the human centromere, which is in a different position. The five fissions inherited from the atelid stem (1p21, 4q24–q26, 4q31, 5q31 and 15q22.31) lie 11–91 Mb from the centromere of the unbroken marmoset chromosome. Because centromeres move during primate evolution (Ventura et al. 2007; Rocchi et al. 2012), the marmoset position cannot show whether these breaks lay at the centromere of the time. Fissions were detected almost only on the *A. macconnelli* path, so their count is a minimum.

#### Southern red howler amplification

##### *Discovery in A. puruensis 2397*

Long-read depth in *A. puruensis* 2397, compared with the five other assembled samples, identified about 16.6 Mb of reference sequence present in extra copies (Supplementary Methods 4). The amplified sequence falls in 47 segments of 0.1–4.65 Mb, homologous to at least 13 human chromosomes and drawn mostly from pericentromeric and subtelomeric regions. The large segments share one level of about 3.5 extra copies per diploid genome, and some sub-segments are nested within them at higher copy number. Nanopore and HiFi libraries gave the same copy numbers, and the DNA did not come from cultured cells.

Short-read depth in the population sample divides this catalog into classes. About 8.4 Mb, from at least eight human chromosomes, is amplified only in a southern red howler lineage; this is the component described in the main text (Fig. 2G, H). About 2.1 Mb is amplified in every seniculus-group sample, carriers or not, and mostly also in *A. macconnelli*, so these are older duplications of the red howler lineage. About 0.35 Mb, in four small pieces, is amplified in southern samples and in all *A. macconnelli* but not in the northern lineage. The remainder is a mixed high-copy segment containing windows of all three classes, a 0.8 Mb block that is a collapsed repeat and cannot be scored by depth, and about 3.4 Mb without a scorable profile. The 8.4 Mb southern-only component accounts for about 30 Mb of additional sequence per diploid genome in 2397.

##### *Population screen*

Short reads from each sample were mapped to a capture set of amplified windows and matched single-copy control windows, and extra copies were estimated from the ratio of amplified to control depth, with bootstrap confidence intervals (Supplementary Methods 4). Samples were assigned to lineages from sampling locality and from genetic clustering on the control windows, and samples sequenced both by us and in published data were counted once (Table S10).

The southern-only component was present in all 16 samples of the southern cluster: four labeled *A. sara*, three southern *A. puruensis* and nine labeled *A. seniculus* from Madre de Dios, Peru. One of the *A. puruensis*, ERS28308039, had too little screen depth for junction reads and was called from depth alone; it was left out of the per-piece analysis below, which therefore used 15 carriers. A mixed sample (ERS12091853) also carries the component but was excluded, as in the opsin screen. The component was absent from all 35 northern seniculus-group samples and all 11 *A. macconnelli* (Fisher's exact test, $P = 1.4 \times 10^{-13}$ for southern against northern samples, and $P = 3.7 \times 10^{-15}$ with *A. macconnelli* included). *A. macconnelli* samples carry the red howler-wide pieces and the four small shared pieces but none of the southern-only pieces. Two Peruvian samples labeled *A. seniculus* (ERS28308063 and ERS28308069) lacked the component, but most of their reads placed on *Ateles* in a competitive mapping test and they lie far from every red howler in the clustering; they were excluded as probably contaminated or mislabeled.

Carriers have 2.0–4.9 extra copies of the southern-only component, which corresponds to 17–41 Mb of additional sequence per diploid genome. The variation between carriers exceeds measurement error, but it does not resolve into integer classes, and no carrier had a single extra copy. Across the 15 carriers, most core pieces rise and fall together with each sample's overall dose, consistent with their being carried together. Two subtelomeric pieces vary independently, ranging from about 0 to 9.5 extra copies among carriers, and two further core pieces track the overall dose only weakly, so a split of the component across more than one structure is not excluded.

##### *Junctions*

Junctions were defined from long reads in *A. puruensis* 2397 as consecutive non-collinear alignments supported by at least three reads and searched for in 19 other genomes. Of 285 read-defined junctions across the whole catalog, 58 involve a southern-only segment. Of these 58, 56 were found in no other genome examined; the other two are older adjacencies, one also present in other *Alouatta* and one in *Ateles*. The older adjacency shared with other *Alouatta* is also present in the *A. macconnelli* assembly; none of the other 57 is. Among assembled junctions with a southern-only side that were confirmed by independent nanopore reads, 8 of 11 without inserted sequence have at least two bases of microhomology, and 15 of 29 have inserts of 20 bp or more. The pieces also differ in divergence from their home loci. Together these features are consistent with stepwise capture and amplification of the component; the junction signatures are compatible with replication-based template switching but do not establish it.

##### *Location in the genome*

Targeted assemblies of reads from the amplified regions (hifiasm from HiFi reads and Flye from nanopore reads) did not place the component. We found no junction joining it to unique sequence in the interior of a standard chromosome, although a boundary inside satellite or other repetitive sequence would not be detected with these reads. The copies also do not assemble into one molecule: contigs carrying junctions are at most about 0.5 Mb long and end in satellite and other repeats, and when only junctions with at least 10 kb of aligned sequence on both sides are used, the pieces link into several separate groups, the largest 2.7 Mb (HiFi) or 7.7 Mb (nanopore). One amplified end in *A. puruensis* 2397 consists of captured subtelomeric sequence ending in telomere repeats, but that end has not been scored in the population and cannot be assigned to the southern-only component.

##### *Gene content*

The 47 amplified segments of *A. puruensis* 2397 overlap 61 human genes (Table S5): 19 in segments found only in the southern lineage, 5 in segments shared with *A. macconnelli*, 21 in segments present in all seniculus-group samples, and 16 not assigned. Against a background matched for segment size and gene number, no Gene Ontology set passed FDR 0.05 (MSigDB). None of the genes found repeatedly on sequenced mammalian B chromosomes (KIT, RET, VRK1; Makunin et al. 2016, 2018; Vujošević et al. 2018) is present; MDM4, reported on raccoon dog B chromosomes (Makunin et al. 2018), lies in a piece shared with *A. macconnelli*. Copies on contigs of the amplified sequence carry read-supported frameshifts or stops more often than other copies of the same genes (9 of 26 in 2397, $P = 0.09$; 8 of 18 in *A. macconnelli*, $P = 1 \times 10^{-5}$, Fisher's exact test), and the *A. macconnelli* excess comes from material shared by all red howlers. Expression could not be tested because suitable howler RNA-seq data are not available.

##### *Interpretation*

The amplified sequence could lie at a chromosome end or within heterochromatin, where boundaries in repetitive sequence would escape detection, or on one or more supernumerary (B) chromosomes. Mammalian B chromosomes that have been sequenced are likewise built from many pieces of standard chromosomes, with internal amplification and decaying gene copies (Makunin et al. 2016; Vujošević et al. 2018). The variable dose among carriers and the independently varying subtelomeric pieces are compatible with both readings: whole extra chromosomes in different numbers would give the first, and so would copy-number change of an attached array. Its presence in every southern sample, rather than in some samples of a population and not others, is more typical of a fixed lineage-specific duplication, but the sample is too small to exclude a B chromosome at high frequency.

Small extra chromosomes have long been reported in red howler karyotypes, varying in number between and within individuals (Yunis et al. 1976; Lima & Seuánez 1991). Because they have been reported in red howlers outside the southern lineage, while the southern-only component is absent from all northern samples and all *A. macconnelli*, the component cannot account for all of them. Southern red howlers karyotyped near Rio Branco carry five to seven small (B) chromosomes (Povill et al. 2023), but those samples were not sequenced, and none of our carriers has been karyotyped. Whether the component lies on such chromosomes can be tested only by cytogenetic localization, for example by fluorescence in situ hybridization with probes from its pieces, in a sequenced carrier.

##### *Relation to lineage delimitation*

The southern cluster appears to correspond to *A. sara* and its sister lineage, which were recently delimited from genome-wide UCE and SNP data (Batista et al. 2026); samples from the east bank of the Rio Madre de Dios fall within *A. sara* in that study. The southern-only component therefore distinguishes this lineage from all other sampled red howlers by a structural character that is independent of those analyses. Whether it also differs between *A. sara* and its sister lineage cannot be judged from our samples, whose assignment to one or the other rests on locality and is an ongoing debate (Batista et al. 2026).

#### Gene flow between *A. caraya* and the *A. belzebul* complex: robustness

Results for the analyses in Fig. 3; methods are in Supplementary Methods 5. No analysis below resolves the direction of the exchange.

##### *D statistics across samples, sites, outgroups and block sizes*

The excess allele sharing between *A. caraya* and *A. discolor*, D((*A. caraya*, seniculus group); *A. discolor*), persisted across sample filters, site classes and outgroups (Fig. S3C). Some short-read samples, mostly in-house samples at 7–16×, carry a per-sample excess of the reference allele (f4(*Ateles*, Y; $X_i$, rest of X)); removing them (leaving *A. caraya* 8, seniculus group 19, *A. discolor* 8, *A. guariba* 23) slightly increased D.

| Data set | D((*A. caraya*, seniculus); *A. discolor*) | Z | Comparison D((*A. caraya*, seniculus); *A. guariba*) |
| --- | --- | --- | --- |
| All samples (11,903,189 SNPs) | 0.151 | 33 | 0.014 (Z 4) |
| Reference-biased samples removed | 0.170 | 36 | 0.031 (Z 9) |
| Public high-coverage samples only | 0.145 | 29 | 0.007 (Z 2) |
| Transversions (thinned SNPs) | 0.189 | 15 | – |
| *A. hybridus* outgroup (278,522 SNPs) | 0.152 | 16 | – |
| Assembly genotypes (*A. puruensis*, marmoset outgroup) | 0.151 | 32 | 0.019 (Z 6) |

With one jackknife block per scaffold (124 blocks) Z = 33; with 5 Mb blocks (551 blocks) Z = 40. Windowed D (Fig. 3G; mean 0.124, 76% of windows positive) gave means of 0.143 and 0.116 in the filtered and public sets. The reference-allele artifact shifts the smaller statistics involving *A. guariba* (below) but does not create the *A. caraya*–*A. discolor* excess.

##### *Assembly genotypes, A. ululata, the second A. discolor genome and D-FOIL*

On assembly genotypes called against marmoset, D((*A. caraya*, *A. puruensis*); *A. discolor*) = 0.151 (Z 32) and D((*A. caraya*, *A. puruensis*); *A. ululata*) = 0.149 (Z 32.5). *A. discolor* and *A. ululata* showed similar excess sharing: D((*A. discolor*, *A. ululata*); *A. caraya*) = −0.013 (Z −2.6). So does the second *A. discolor* assembly, NG1520 (D((NG1520, *A. ululata*); *A. caraya*) = −0.035, Z −2.8). A polished *A. caraya* assembly gave the same D (0.152), and tests of *A. puruensis* or *A. macconnelli* as a partner gave much smaller values ($|D| \leq 0.02$).

The five-taxon D-FOIL test on ((*A. ululata*, *A. discolor*), (*A. caraya*, *A. puruensis*)) gave DFO = 0.095 (Z 30.9), DIL = 0.096 (Z 30.8), DFI = −0.002 (Z −0.7) and DOL = 0.001 (Z 0.9). This pattern places the exchange on the ancestor of *A. ululata* and *A. discolor*; with NG1520 in place of *A. discolor* 3273 it was similar (DFO 0.094, DIL 0.085). D-FOIL cannot polarize exchange with an ancestral lineage (Pease & Hahn 2015).

##### ***Gene-tree tests***

In the 7,818 gene trees that include *A. palliata*, with *A. puruensis* and *A. caraya* as the pair, *A. discolor* grouped with *A. caraya* in 2,883 trees and with *A. puruensis* in 1,507 ($D = 0.31$, jackknife Z 20.8); *A. ululata* gave the same value (0.31, Z 21.0) and *A. guariba* a much smaller one (0.03, Z 2.2). With *A. macconnelli* and *A. puruensis* as the pair, *A. discolor* showed no excess with either ($D = -0.005$). Part of this asymmetry reflects the near-tie in the placement of *A. caraya*, but *A. discolor* with the seniculus group was the least frequent grouping in every comparison. In the full gene-tree set rooted with *A. guariba*, ((*A. caraya*, *A. discolor*), seniculus group) gene trees outnumbered ((*A. discolor*, seniculus group), *A. caraya*) trees 4,036 (38.9%) to 2,217 (21.4%) (discordant-count test, binomial $P < 10^{-10}$), their external branches were shorter (median 0.00325 against 0.00339 substitutions per site; branch-length test, Mann–Whitney $P = 0.005$; Suvorov et al. 2022), and their internal branches were 73% longer (median 0.00081 against 0.00047; Mann–Whitney $P < 10^{-10}$).

In the ASTRAL-IV species tree, the branch uniting *A. caraya* with the seniculus group is 0.10 coalescent units long (0.099 in the 7,818-tree set and 0.104 in the 10,374-tree set), and the branch joining the *A. belzebul* complex to them is 0.09; the ASTRAL polytomy test (Sayyari & Mirarab 2018) nonetheless rejected a polytomy at every internal branch ($P < 10^{-5}$; 10,374 gene trees). Removing the *A. belzebul* complex from the gene trees changes the *A. caraya* node (Fig. S3A). With the complex present, quartets place *A. caraya* with the seniculus group (39.6%) or the complex (38.2%) almost equally; with it removed, 48.3% place *A. caraya* with the seniculus group (49.1% in the 10,374-tree set), and the two minor arrangements are nearly equal (24.9% and 26.8%), as incomplete lineage sorting alone predicts. The asymmetry therefore depends on the presence of the complex.

##### ***f-branch and the smaller A. guariba signal***

On the population data, f-branch statistics (Malinsky et al. 2018) assign the *A. caraya–A. discolor* excess to the *A. caraya* branch itself ($f_b = 0.094$, Z 27), and nothing to the seniculus group. f-branch is not directional, and as a minimum admixture fraction 0.094 is not comparable with the ABC estimates.

The three trios with *A. guariba* as P3 are all positive: D((*A. caraya*, *A. discolor*), *A. guariba*) = 0.042 (Z 12), D((seniculus group, *A. discolor*), *A. guariba*) = 0.028 (Z 10) and D((*A. caraya*, seniculus group), *A. guariba*) = 0.014 (Z 4). f-branch assigns most of this to the ancestral branch of *A. caraya* and the seniculus group ($f = 0.023$, Z 11), with 0.008 (Z 4.5) on the *A. caraya* branch. Gene trees show the same asymmetry (33% against 28% of quartets). This signal is four to ten times smaller than the *A. caraya–A. discolor* excess and less robust: it rises without reference-biased samples (0.057 for the first trio) and falls with public samples only (0.025, Z 7; and 0.007, Z 2, for the *A. caraya*–seniculus trio). All *A. guariba* samples are in-house, so a batch effect specific to *A. guariba* cannot be excluded. We therefore treat it as weak evidence of a small excess.

##### ***Admixture graphs***

qpGraph was fitted across roots (*Ateles*, *A. hybridus*, *A. palliata*), sample sets and site classes. An *A. caraya–A. discolor* edge was required in every configuration (find_graphs score 828–848 without it, 33–55 with it; present in 82–88% of bootstrap searches). Its weight was 9.1–11.2% with *Ateles* or *A. hybridus* roots (bootstrap SE 0.9–3.5%) and 10.0–14.1% with *A. palliata* roots; the four-population graph in Fig. 3E gives 17%. A second edge involving *A. guariba* removed the remaining worst residual, f4(root, *A. guariba*; *A. caraya*, *A. discolor*), in every configuration, but improved out-of-sample fit significantly only in the main sample set ($P = 0.003–0.023$), not with *A. hybridus*, public samples or transversions ($P = 0.06–0.53$).

The direction of the *A. caraya–A. discolor* edge is not identifiable. The reversed edge fits equally well in every configuration (out-of-sample $P = 0.60–0.95$), and bootstrap searches split between the two orientations.

##### ***Approximate Bayesian computation***

The five-population round compared six models: no gene flow; a pulse between *A. caraya* and the stem of the complex in each direction or reciprocally; and pulses into the complex from the seniculus group or from the ancestor of *A. caraya* and the seniculus group. The stem models together received 0.98–1.00 of the posterior; no gene flow received at most 0.013, and both seniculus-group donors 0.000–0.003.

The six-population round added the second *A. discolor* genome (NG1520) and compared 12 models, including both backbones of Fig. 3B (M1, the ASTRAL-IV tree; M2, the complex sister to *A. guariba*). At 1% tolerance, stem models received 0.901 (M1) and 0.066 (M2), gene flow involving *A. guariba* 0.026, and a pulse after the split of the complex, seniculus-group donors and no gene flow 0.000. Between backbones, the ASTRAL-IV backbone received 93.4% and the traditional backbone 6.6% (all models on each backbone; Fig. 3C); random-forest votes for the stem family were 0.83–0.86. The posterior median admixture proportion was 0.24 under M1 and 0.37 under M2 (Fig. 3D). Because the simulations assume a single pulse and non-recombining loci, we treat these as approximate. The window statistics are also miscalibrated once recombination is added (see Direction of gene flow, below), so the ABC supports the inference of gene flow but is not its basis, which rests on D, D-FOIL, f-branch, qpGraph and the gene-tree asymmetry. Dropping the NG1520 statistics changed none of these results. In the six-population round (1,000 loci), reduced-set rejection gave no gene flow 0.116, so its rejection rests on the rounds with 3,000 loci: in the final round no gene flow received 0.000 by rejection and 0.001–0.006 of random-forest votes.

Posterior predictive checks reproduced the observed statistics under the stem models (global $P$ = 0.68–0.87 in the final round). Only DIL ($P = 0.045$, one model) and, in the five-population round, the *A. discolor–A. ululata* split depth were marginal.

##### ***Direction of gene flow***

The final round compared no gene flow, each one-way direction and reciprocal exchange. We do not take its result as evidence for a direction, for three reasons. First, the preferred direction changed with the statistic set and round. Random-forest votes for the complex-to-*A. caraya* model were 0.19 and 0.25 in the final round (reduced and full sets) but 0.50 in the six-population round and 0.46–0.60 in the five-population round, and cross-validated accuracy among the three direction models was 0.41–0.66 (chance 0.33). Second, the signal is one-sided. In simulations, only gene flow into the complex leaves a footprint of its own (lower complex–seniculus divergence in loci where *A. caraya* and the complex are closest); gene flow into *A. caraya* resembles no gene flow on every divergence statistic. Over the full prior even exact local trees classify direction correctly only 65% of the time, limited by pulse timing and stem length, not locus number. Third, the window statistics that provided most of the direction information are miscalibrated. The ABC simulated each 50 kb locus without recombination; with recombination ($10^{-8}$ per bp per generation), the observed values lie 4–10 times beyond the 99th percentile of every model in the plausible parameter range, and the statistics individually point in different directions. With D-FOIL and qpGraph also uninformative, we report gene flow between *A. caraya* and the ancestor of the *A. belzebul* complex without a direction.

##### ***Comparison with Liu et al. (2026)***

Liu et al. (2026) inferred from Dsuite analyses of the PGDP resequencing data that *A. discolor* exchanged genes with *A. seniculus*, *A. puruensis*, *A. nigerrima*, *A. macconnelli* and *A. caraya*. We recover only the *A. caraya* signal, which both studies detect. In our data, the additional signals depended on which sample was used as the sister to *A. discolor*. Without *A. ululata*, Liu et al. used the three PGDP *A. belzebul* samples as the sister in every *A. discolor* trio, and two behave unexpectedly in our analyses. PD_0294 (ERS12091834) is heterozygous at essentially every singleton site, more than 20 times the rate of any other *A. belzebul*. PD_0296 (ERS12091846) groups with *A. macconnelli* (mean genotype distance 0.045, against 0.148 to *A. discolor*). Used as the sister to our 13 *A. discolor* samples, it gives $D = -0.84$ ($Z$ −558) against *A. macconnelli*, −0.51 against *A. seniculus* and −0.50 against *A. puruensis*, but −0.05 against *A. caraya*. Such a trio is asymmetric toward every seniculus-group species, which an f-branch summary then reports as partners of *A. discolor*. The two *A. discolor* samples of Liu et al. are in our data and behave as our own (nearest neighbor an *A. discolor* in 99% of gene trees). With *A. ululata* or an *A. belzebul* sample of confirmed identity as the sister, the seniculus-group signals disappear and the *A. caraya* signal remains.

### Supplementary Figures

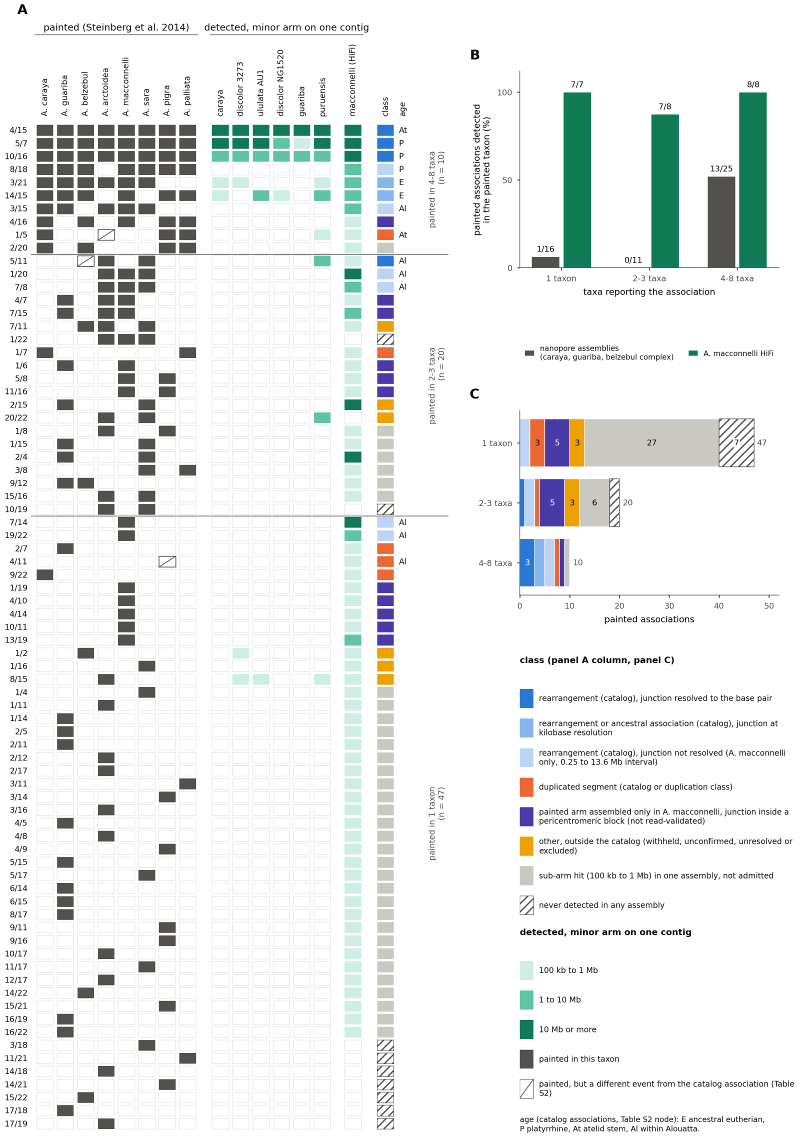


**Fig. S1. Detection in sequence of associations reported by chromosome painting.** (*A*) Each row is one of the 77 associations painted in eight howler taxa (Table 3 of Steinberg et al. 2014, whose *A. macconnelli* column reports de Oliveira et al. 2002, with the corrections in Supplementary Methods 3), grouped by the number of taxa reporting it. Dark gray, painted in that taxon; white with a diagonal line, painted, but a different event from the catalog association of the same chromosome pair (Table S2). Green, the assembly carries the association with its minor arm on one contig, shaded by the size of that arm. Class: catalog associations by junction resolution (Table S3), duplicated segments, painted arms assembled only in *A. macconnelli* through pericentromeric blocks, other associations outside the catalog, hits of 100 kb–1 Mb in one assembly only, and associations never detected. For HSA 5/7 and 10/16 the base-pair junctions are the atelid inversion ends; the original fusion junctions were not assembled. Age, the node in Table S2: E, ancestral eutherian; P, platyrrhine; At, atelid; Al, within *Alouatta*. Catalog entries that painting does not report (HSA 2/16, which painting scores as lost, and most duplicated segments) are not shown. (*B*) Share of painting reports detected in the painted taxon's own assembly (*A. caraya*, *A. guariba*, the *A. belzebul* complex and *A. macconnelli*), by the number of taxa reporting the association; labels give detected/tested.

(*C*) Number of painted associations in each class, by the number of taxa reporting the association. An association was detected when one contig contains ≥100 kb of both human chromosomes, and at arm scale when it contains ≥1 Mb of both. Detection here includes two chromosomes joined through a third on the same contig; in *A. macconnelli* two of the 22 detections are of this kind (7/15 through HSA 14; 13/19 through HSA 22), so the main text, which counts direct joins, gives 20 of 23 (11 at arm scale).

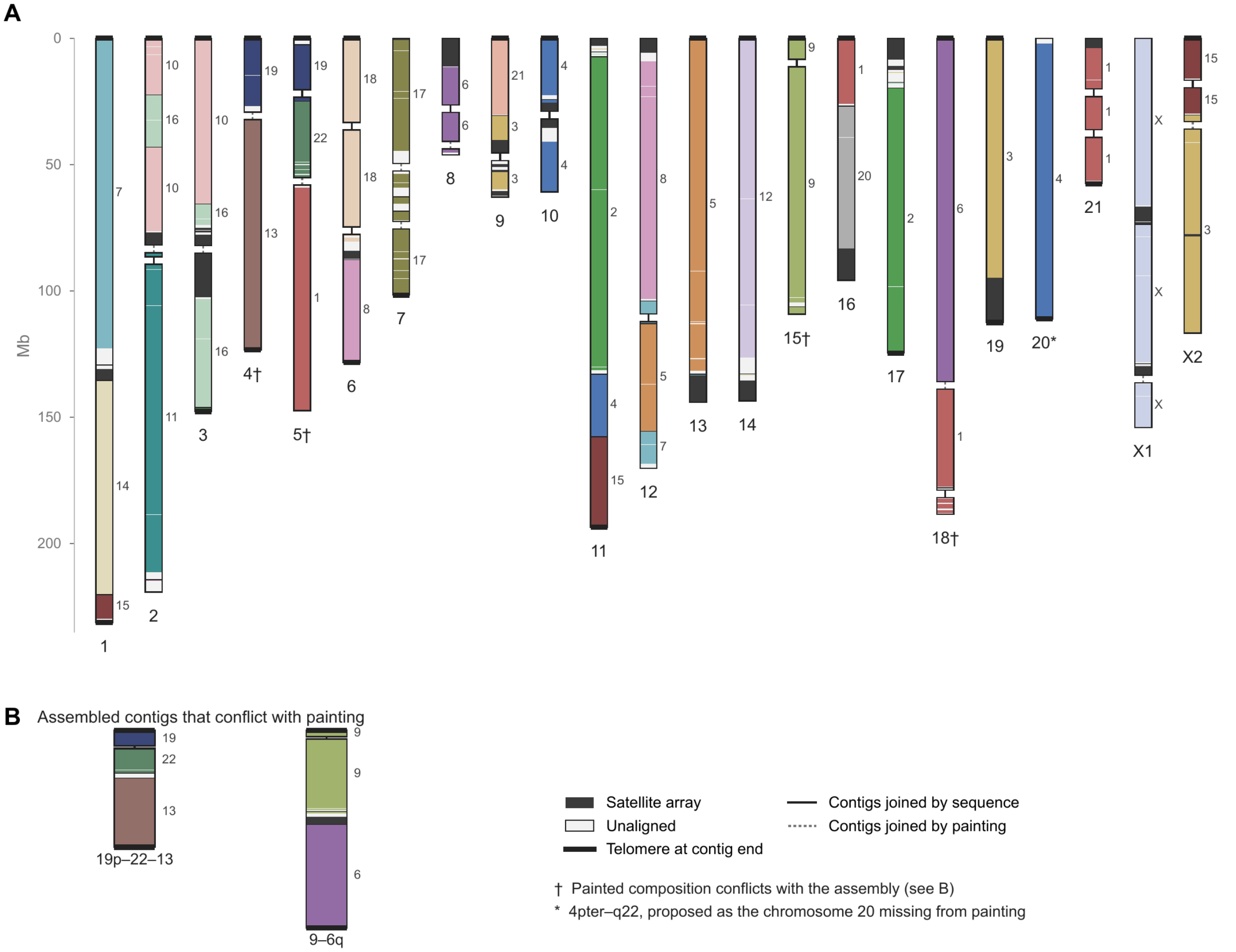


**Fig. S2. Reconstructed karyotype of *A. macconnelli*.** (*A*) Contigs of the Liu et al. (2026) assembly ordered into chromosomes (2n = 46; the one to three microchromosomes and the Y chromosomes are not assembled) and colored by the human chromosome they align to, labeled at right for blocks of 6 Mb or more. Dark gray, satellite arrays; pale gray, unaligned sequence; thick black bars, telomeric repeat at a contig end. Contigs are joined by sequence (solid line) or by painting (dotted line). Eight chromosomes are complete in sequence, twelve are sequence arms or pieces joined with painting, and three (4, 5 and 18) depend on painting. Chromosomes marked † (4, 5, 15 and 18) have a painted composition that conflicts with the assembly. 20*, 4pter–q22, proposed as the chromosome 20 missing from Steinberg et al. (2014), Table 3. (*B*) The two assembled contigs behind these conflicts. Each joins human-chromosome material that painting places on different chromosomes, through a satellite array (13 with 22 across a 7.3 Mb block; 9 with 6 across a 14.6 Mb block). No read spans either array, so these joins may be assembly paths through satellite; alternatively, because painting was done on other individuals, the sequenced individual may carry a whole-arm polymorphism. *A* follows painting for these chromosomes. Scale is compressed in *B*.

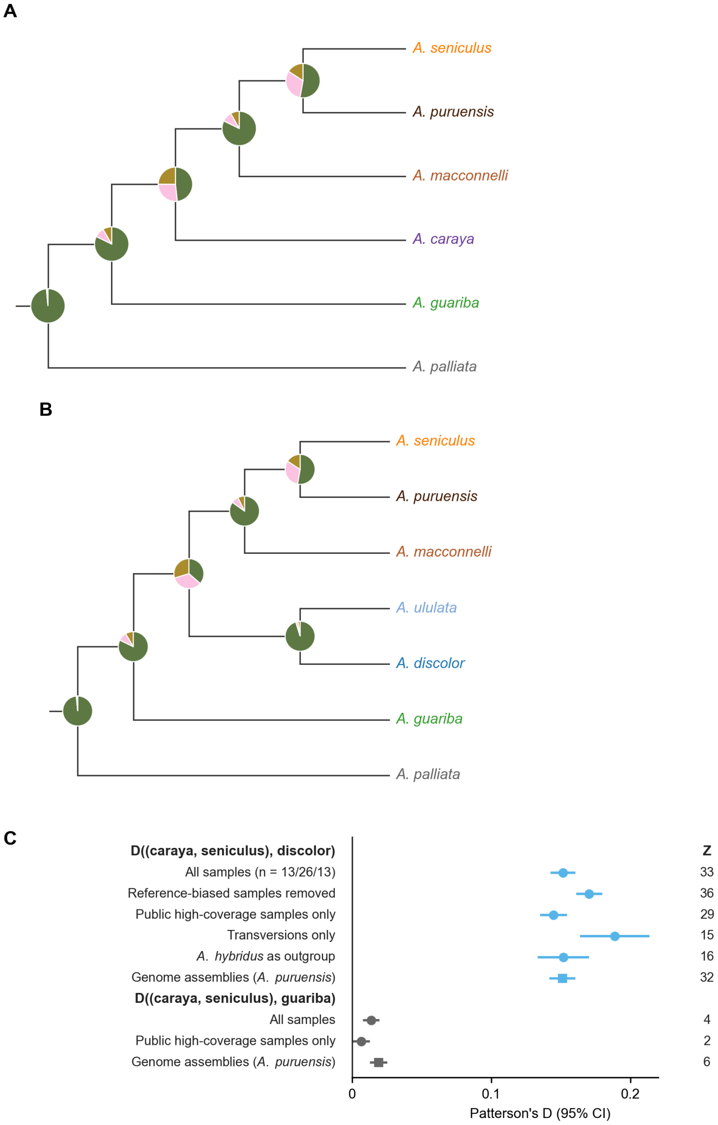



**Fig. S3. Species-tree and D-statistic robustness.** ASTRAL-IV species trees from 7,818 gene trees (outgroups *Ateles*, *Saguinus* and *Callithrix* not drawn; rooted on *Callithrix*) after removing (*A*) the *A. belzebul* complex or (*B*) *A. caraya*. Pie charts show normalized quartet support for the displayed resolution (dark green), the more frequent alternative (pink) and the other alternative (brown), as in Fig. 3A; local posterior probability is 1.0 at every node. Without the complex, *A. caraya* + seniculus group is supported at 0.48 (0.40 with the complex present); without *A. caraya*, the complex joins the seniculus group at 0.36. The 10,374-tree set without *A. palliata* gives the same topologies. (*C*) D((*A. caraya*, seniculus group); *A. discolor*) across sample sets, transversions only, outgroup choice (*Ateles* reference allele, *A. hybridus*) and genome assemblies (squares), with D((*A. caraya*, seniculus group); *A. guariba*) in gray for comparison, as in Fig. 3F; Z scores at right. Error bars, 95% confidence intervals.

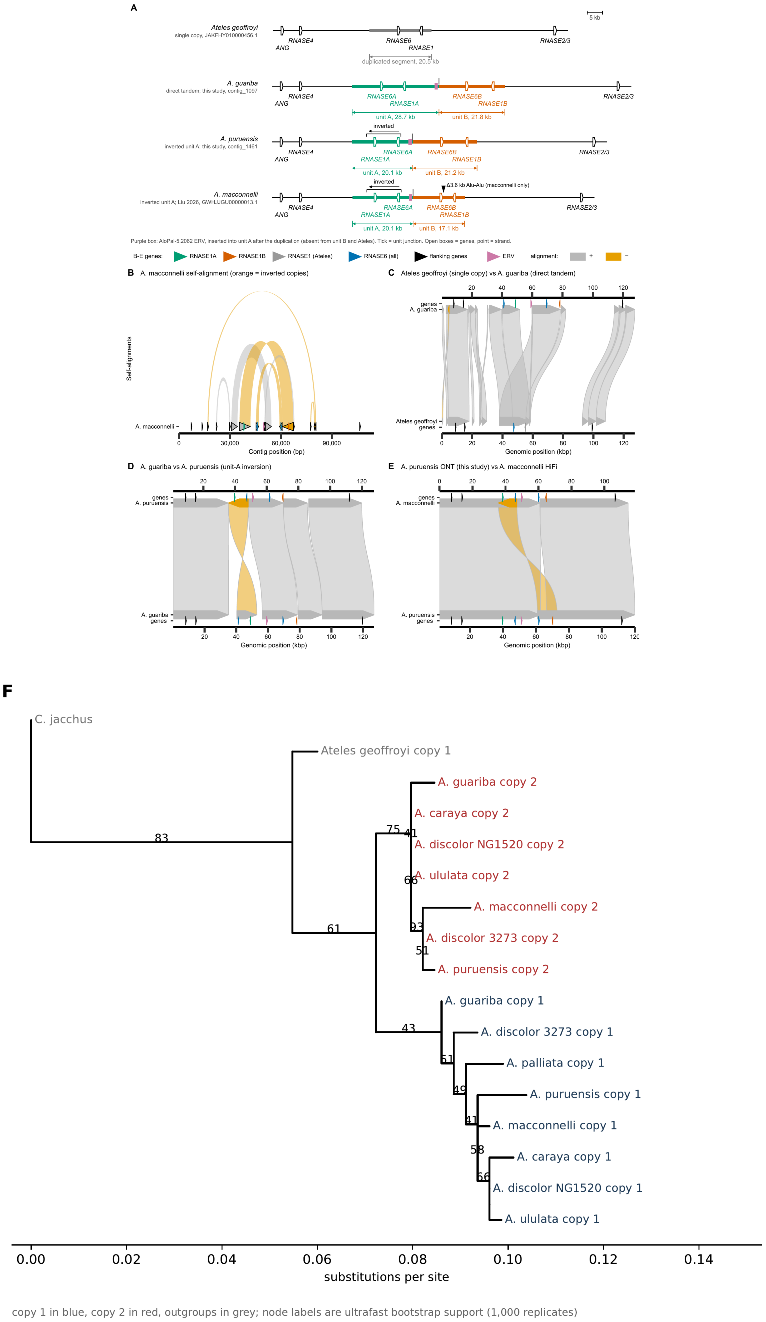


**Fig. S4. The RNASE6–RNASE1 locus.** (*A*) Gene order in *Ateles geoffroyi* (single copy), *A. guariba* (direct tandem duplication), and *A. puruensis* and *A. macconnelli*, in which an inversion of a 12.7 kb block reverses *RNASE6* and *RNASE1* in the proximal unit (unit A). Purple, AloPal-5.2062 ERV, inserted into unit A after the duplication. Δ, a 3.6 kb deletion between two Alu elements, present only in *A. macconnelli*. (B) *A. macconnelli* self-alignment. (*C–E*) Pairwise alignments between assemblies. (*F*) Maximum-likelihood tree of *RNASE1* copies (IQ-TREE, rooted with *Callithrix jacchus*); copy 1 in blue, copy 2 in red; node labels are ultrafast bootstrap support (1,000 replicates). Support for the copy-1 and copy-2 groupings is weak (43 and 61), so the timing of the duplication rests on the window-based dating (Supplementary Methods 6). Only one *A. palliata* copy was recovered from its fragmented assemblies; the second copy is known from amplicon data (Janiak et al. 2019).

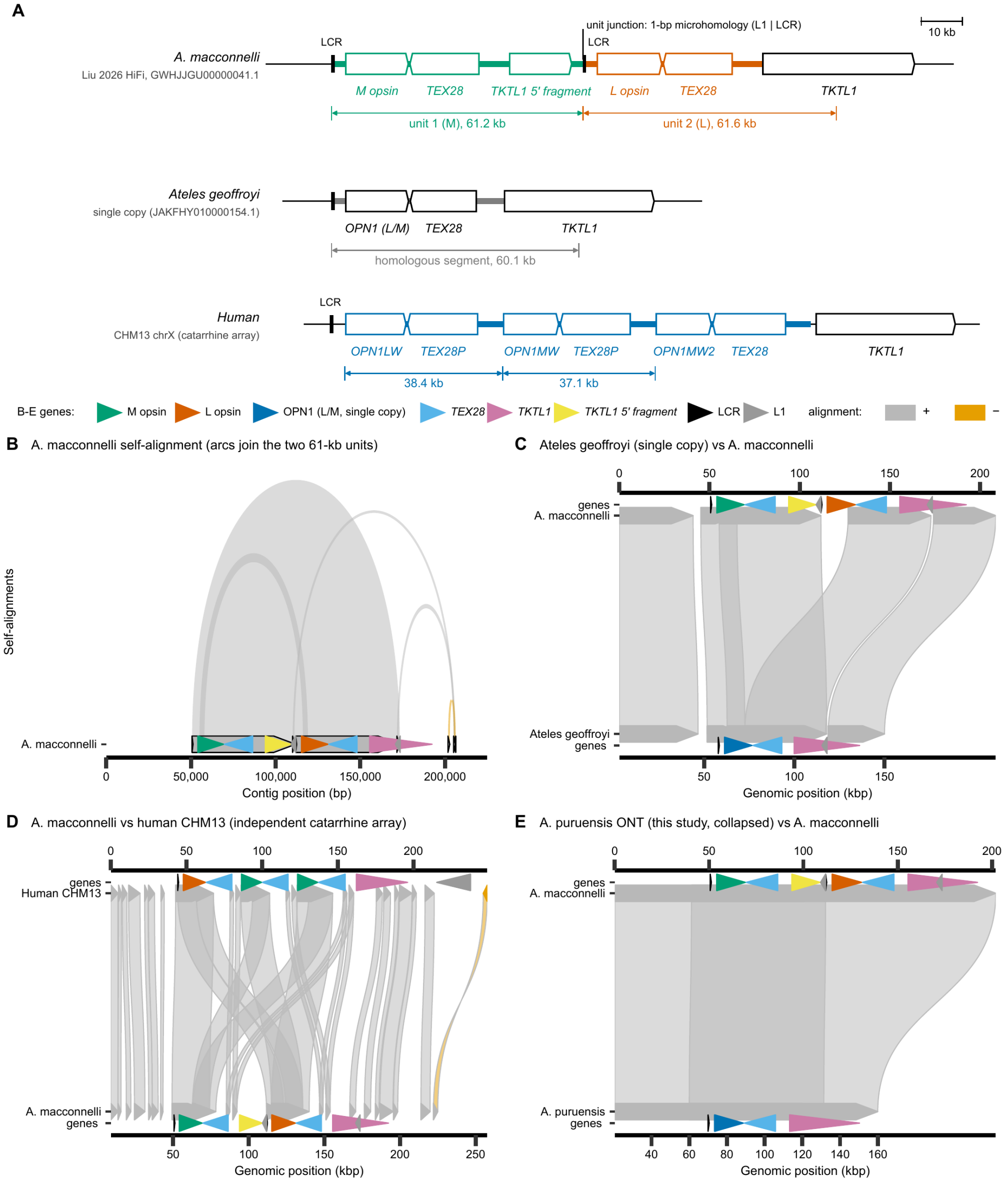


**Fig. S5. The L/M opsin array.** (*A*) The two-unit array of *A. macconnelli* (61.2 and 61.6 kb units, each with a locus control region; Liu et al. 2026), the single-copy locus of *Ateles geoffroyi* and the human CHM13 array (38.4 kb units). (*B*) *A. macconnelli* self-alignment. (*C–E*) Pairwise alignments, including the collapsed *A. puruensis* nanopore assembly.

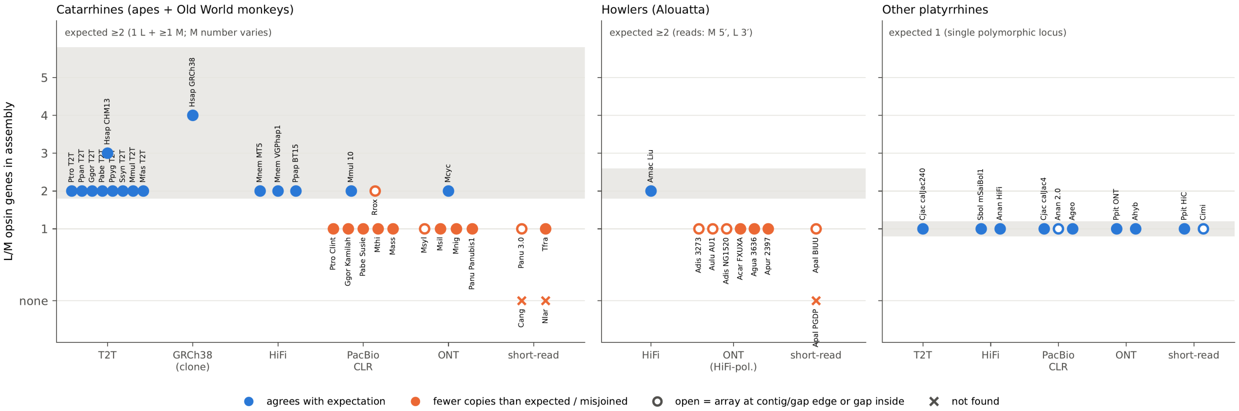


**Fig. S6. Opsin array collapse across primate assemblies.** Number of L/M opsin genes found by miniprot in each of 48 primate assemblies, grouped by sequencing technology. Blue, matches the expected count (≥2 in catarrhines and howlers, 1 in other platyrrhines, shown for reference); orange, fewer copies than expected or misjoined; filled, array contiguous (T2T or gap-free); open, array at a contig or gap edge; ×, none found.

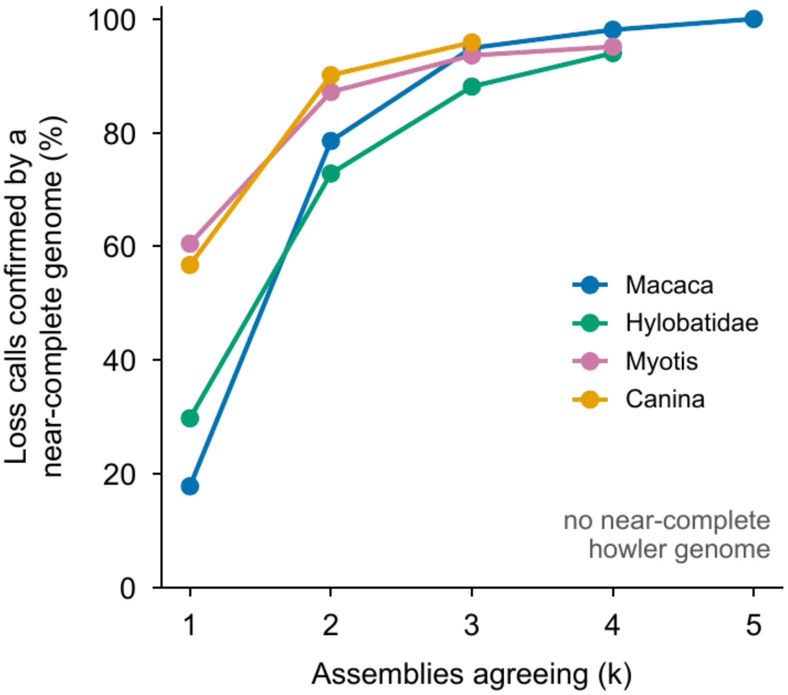


**Fig. S7. Gene-loss calls confirmed by a near-complete genome.** Fraction of losses called by k agreeing panel assemblies that are also called lost by a near-complete genome of the same clade (*M. mulatta* and *M. fascicularis* T2T, *S. syndactylus* T2T, *M. evotis*, dog ROS_Cfam_2.0), averaged over subsets; the *Macaca* curve is the mean of the two T2T benchmarks.

### Supplementary Tables

#### Table S1. Genome assemblies.

Assembly statistics for the six long-read assemblies (BioProject PRJNA1404690) and the published *A. macconnelli* assembly. Merqury QV is limited by HiFi depth (k-mer databases from 3.7–8.7× under-sample true k-mers; with Illumina k-mers added, the *A. caraya* QV rises from 26.7 to 36.1, Supplementary Methods 2) and does not measure base error directly. Inspector structural errors were called from each sample's own HiFi reads; *for *A. caraya* (3.7×), depth is too low for Inspector calls. *A. caraya* failed the base-accuracy screen used for gene-loss inference (Supplementary Methods 7). NCBI lists sample 2397 as *A. seniculus*.

| Species | Sample | Accession | ONT (Gb) | ONT read N50 (kb) | HiFi (Gb) | HiFi depth (×) | Contigs | Length (Gb) | Contig N50 (Mb) | L50 | BUSCO (primates_odb10) | Merqury QV | Inspector structural errors |
| --- | --- | --- | --- | --- | --- | --- | --- | --- | --- | --- | --- | --- | --- |
| *A. discolor* | 3273 | GCA_059577455.1 | 68.6 | 30.8 | 20.3 | 7.3 | 1821 | 2.80 | 19.8 | 44 | C:95.1%[S:91.3%,D:3.8%] | 36.3 | 29 |
| *A. ululata* | AU1 | GCA_059577435.1 | 60.3 | 37.7 | 20.8 | 7.5 | 1564 | 2.79 | 17.2 | 49 | C:95.1%[S:91.3%,D:3.8%] | 36.4 | 222 |
| *A. discolor* | NG1520 | GCA_059577445.1 | 65.7 | 16.4 | 23.7 | 8.7 | 4834 | 2.72 | 10.5 | 71 | C:95.0%[S:91.3%,D:3.7%] | 36.6 | 435 |
| *A. caraya* | F.xuxa | GCA_059577405.1 | 44.9 | 37.5 | 10.4 | 3.7 | 1603 | 2.78 | 14.5 | 55 | C:94.4%[S:90.5%,D:3.9%] | 26.7 | NA |
| *A. guariba* | 3636 | GCA_059577375.1 | 39.0 | 22.9 | 21.4 | 7.8 | 4826 | 2.73 | 9.8 | 74 | C:94.7%[S:90.9%,D:3.8%] | 34.1 | 275 |
| *A. puruensis* | 2397 | GCA_059577395.1 | 58.5 | 24.8 | 21.6 | 8.0 | 1974 | 2.71 | 12.6 | 66 | C:95.2%[S:91.2%,D:4.0%] | 35.9 | 481 |
| *A. macconnelli* | Liu et al. 2026 | GWHJJGU00000000.1 | | | | 18.5 | 194 primary | | 112.6 | | 95.7% (Liu et al.) | 55.9 (Liu et al.) | 235 |

**Table S2. Catalog of 27 chromosomal associations in *Alouatta*.**

Each row is one association between two human (HSA) chromosomes that has a second line of support (a second howler assembly, an outgroup genome or a painting report). Chromosome ends are written pter (end of the short arm) and qter (end of the long arm). Thirteen rearrangements (two ancestral eutherian associations, nine fusions, one reciprocal translocation and the X2 sex-chromosome association) are listed from oldest to youngest, followed by fourteen duplicated segments in the same order; for rearrangements the node is the branch on which the event arose, and for duplications it is the most recent common ancestor of the genomes carrying the copy, a minimum age. The seven howler assemblies are *A. caraya*, two *A. discolor*, *A. ululata*, *A. guariba*, *A. puruensis* and *A. macconnelli*; copy identity is the gap-compressed identity of the copy to its intact home locus (median over howler genomes), and read support means nanopore or HiFi reads spanning the junction with at least 3 kb of unique sequence on both sides (untestable where the junction lies in sequence no read can anchor). Evidence for each association is in Dataset S1.

| Association (HSA) | Class | Node (where it arose) | Dating basis | Howler assemblies carrying it | Outgroups carrying it | Painting reports (taxa) | Copy size (kb) | Copy identity to home (%) | Read support | Notes |
|---|---|---|---|---|---|---|---|---|---|---|
| 3/21 | Ancestral eutherian association | Before the platyrrhine crown (eutherian contiguity) | Joined in all platyrrhine outgroups; split in macaque and human; junction J3a at the same position (kilobase-scale interval) in 7 of 7 howler assemblies and four outgroups | All 7 (also both *A. palliata* assemblies) | *Ateles*, *Saimiri*, *Aotus*, *Pithecia*, marmoset | *A. caraya*, *A. guariba*, *A. arctoidea*, *A. macconnelli*, *A. sara*, *A. belzebul* | | | Yes | Split by fission in catarrhines. Painting reports it absent in *A. pigra* and *A. palliata*, yet both *A. palliata* assemblies carry the junction. |
| 14/15 | Ancestral eutherian association | Before the platyrrhine crown (eutherian contiguity) | *Aotus* co-linear and macaque carries it (MMU7); junction J14b shared by 7 of 7 howler assemblies | All 7 | *Aotus*, macaque, marmoset; *Ateles*, *Saimiri*, *Pithecia* (location) | *A. caraya*, *A. pigra*, *A. palliata*, *A. guariba*, *A. macconnelli*, *A. belzebul* | | | Yes | Split by fission in hominoids. Painting reports 15q/14 absent in *A. arctoidea* and *A. macconnelli*, yet the junction is in all 7 assemblies, *A. macconnelli* included. |
| 2/16 | Fusion | Platyrrhine stem (ancestral platyrrhine) | 16q arm begins at the same position in *Saimiri*, *Aotus* and *Pithecia* | All 7 (~1.5 Mb HSA 2 remnant) | *Ateles*, *Saimiri*, *Aotus*, *Pithecia*, marmoset | None (scored as lost in howlers) | | | Yes (HSA 2 side) | Ancestral fusion cut by an *Alouatta*-stem fission that leaves a ~1.5 Mb HSA 2 remnant on 16q, below painting resolution; the fission junction is identical in all 7 howlers and absent from outgroups. |
| 5/7 | Fusion | Platyrrhine stem (ancestral platyrrhine) | Original 5qter\|7pter join in *Aotus*, *Pithecia* and marmoset; atelid inversion end J5a at the same position in 7 of 7 howlers (3–12 bp inserted) and *Ateles* | All 7 | *Aotus*, *Pithecia*, marmoset, *Saimiri*; *Ateles* (inversion end) | All 8 painted taxa | | | Yes (atelid inversion end) | End-to-end fusion; remodeled by an atelid-stem inversion (HSA 5 endpoint 160.87 Mb). Cebids (157.57 Mb) and *Pithecia* (150.6 Mb) carry distinct inversions. |

| Association (HSA) | Class | Node (where it arose) | Dating basis | Howler assemblies carrying it | Outgroups carrying it | Painting reports (taxa) | Copy size (kb) | Copy identity to home (%) | Read support | Notes |
|---|---|---|---|---|---|---|---|---|---|---|
| 8/18 | Fusion | Platyrrhine stem (ancestral platyrrhine) | Joined in *Saimiri*, *Pithecia* and *Ateles*; marmoset already fused (junction = chr13 centromere); human and macaque unfused | *A. macconnelli* (arm scale); junction at a centromere, not detected in the 6 nanopore assemblies | *Saimiri*, *Pithecia*, *Ateles*, marmoset | *A. caraya*, *A. pigra*, *A. palliata*, *A. guariba*, *A. macconnelli*, *A. sara*, *A. belzebul* | | | Untestable | Painting reports a secondary split in *A. arctoidea*. Junction position rests on the human frame. |
| 10/16 | Fusion | Platyrrhine stem (ancestral platyrrhine) | Fusion junction is the marmoset chr12 centromere; painted in all 8 taxa; inversion junctions J10a/J10b identical in 7 of 7 howlers and shared with *Ateles* | All 7 | *Ateles* (same inversion junctions), marmoset; *Pithecia* (independent breakpoints) | All 8 painted taxa | | | Yes | Howler breakpoints are the two ends of a 36 Mb atelid-stem inversion, not centromere repositioning. |
| 4/15 | Fusion | Atelid stem (before the common ancestor of *Ateles* and *Alouatta*) | Junction identical in *Ateles* and 6 of 7 howler assemblies | All 7 (*A. discolor* 3273 carries 1.8 kb extra at the join) | *Ateles* | All 8 painted taxa | | | Yes | Templated mosaic beside a LINE-1 element at the join (Table S3). |
| 3/15 | X2 sex-chromosome association | South American stem (X2 of the X1X2Y sex system) | Painting/FISH present in five South American taxa and absent in *A. pigra* and *A. palliata*; not joined in any outgroup | *A. macconnelli* (HSA 3 and 15 pieces on separate contigs in the nanopore assemblies) | None | *A. caraya*, *A. guariba*, *A. arctoidea*, *A. macconnelli*, *A. sara* | | | Untestable | Mesoamerican howlers have an independent sex system. Not listed for *A. belzebul* (X1X2Y); dating depends on the species-tree topology. |
| 1/20 | Fusion | Red-howler (*A. seniculus* group) stem, or the stem of the subclade of *A. macconnelli*, *A. arctoidea* and *A. sara* | Painted in three red howler taxa; no outgroup join | *A. macconnelli* | None | *A. arctoidea*, *A. macconnelli*, *A. sara* | | | Untestable | The HSA 1 segment differs among painting reports, so junction identity across taxa is assumed. *A. puruensis* carries a different 22qter|20qter join. |
| 7/8 | Fusion | Red-howler (*A. seniculus* group) stem, or the stem of the subclade of *A. macconnelli*, *A. arctoidea* and *A. sara* | Painted in three red howler taxa; not joined in any outgroup | *A. macconnelli* | None | *A. arctoidea*, *A. macconnelli*, *A. sara* | | | Untestable | End-to-end (7pter|8qter); joins 7pter, the end used by the ancestral 5/7 fusion. |
| 5/11 | Reciprocal translocation | Within the red howlers, after *A. macconnelli* diverged (a maximum) | Both reciprocal products read in *A. puruensis*; parental loci unjoined in *A. macconnelli*; painted in *A. arctoidea* and *A. sara* | *A. puruensis* | None | *A. arctoidea*, *A. sara* | | | Yes | Clean two-break exchange (Table S3). *A. belzebul* painting reports a different 5/11 event. |
| 19/22 | Fusion | *A. macconnelli* terminal branch | Painted only in *A. macconnelli* (a different individual); *A. arctoidea* | *A. macconnelli* | None | *A. macconnelli* | | | Untestable | End-to-end; a ~1.1 kb 19p subtelomeric array is retained at the join. |

| Association (HSA) | Class | Node (where it arose) | Dating basis | Howler assemblies carrying it | Outgroups carrying it | Painting reports (taxa) | Copy size (kb) | Copy identity to home (%) | Read support | Notes |
|---|---|---|---|---|---|---|---|---|---|---|
| | | | and *A. sara* place 22q with HSA 20 and 1; no outgroup join | | | | | | | Polymorphism not excluded. |
| 7/14 | Fusion | *A. macconnelli* terminal branch | Painted only in *A. macconnelli* (chromosome 1 = HSA 4+7+14+15); no outgroup join | *A. macconnelli* | None | *A. macconnelli* | | | Untestable | The painted 7/15 association is this chromosome; a 4.34 Mb alpha-like satellite array lies in the junction. |
| 1/5 | Duplication | Atelid crown (common ancestor of *Ateles* and *Alouatta*) | Block junction identical in 7 of 7 howlers and both *Ateles* assemblies (95.0%); HSA 5 continuous in marmoset, *Saimiri*, *Aotus* and macaque | All 7 | *Ateles* (*A. hybridus*, *A. geoffroyi*) | *A. caraya*, *A. pigra*, *A. palliata*, *A. arctoidea* (a different, arm-scale association) | 46 | 94.0 | Yes | 46 kb HSA 1 copy inside a 131–400 kb block in HSA 5. The *A. puruensis*-only attachment of the HSA 1 arm is a candidate rearrangement, not counted. |
| 3/12 | Duplication | Atelid crown (common ancestor of *Ateles* and *Alouatta*) | Copy present in *Ateles*; both boundaries identical in 7 of 7 howlers; split in marmoset | All 7 | *Ateles* | None | 130 | n.a. (no separate howler home; 94.2 to the *Ateles* home) | Yes | Copy contains RPL14 and ZNF619–ZNF621. |
| 1/18 | Duplication | Genus crown: common ancestor of *A. palliata* and the South American howlers | *A. palliata* carries both boundaries (reads and assembly); split in *Ateles* and marmoset (minimum age) | All 7 (+ *A. palliata*) | None | None | 119 | 97.7 | Yes | Member of a howler-specific chromosome-end duplicon family (HSA 1 92.1 Mb element, 10–12 copies in *A. macconnelli*); divergence is a minimum (homogenization). |
| 2/3 | Duplication | Genus crown: common ancestor of *A. palliata* and the South American howlers | One *A. palliata* assembly spans the boundaries; split in all outgroups (minimum age) | All 7 (+ *A. palliata*, assembly only) | None | None | 140 | 98.0 | Yes | Junction gap is a 22.7 kb GC-rich tandem array. Falls to the South American crown if the single *A. palliata* source is discounted. |
| 3/17 | Duplication | Genus crown: common ancestor of *A. palliata* and the South American howlers | *A. palliata* carries both boundaries (reads and assembly); split in *Ateles* (minimum age) | All 7 (+ *A. palliata*) | None | None | 244 | 99.0 | Yes | Most similar copy: copy–home divergence equals the crown divergence on the same copy. |
| 4/13 | Duplication | Genus crown: common ancestor of *A. palliata* and the South American howlers | One *A. palliata* assembly spans one boundary; split in all outgroups (minimum age) | All 7 (+ *A. palliata*, assembly only) | None | None | 124 | 97.8 | Yes | Member of the howler-specific chromosome-end duplicon family (as 1/18); 13qter is the end the copy landed on. |
| 9/10 | Duplication | Genus crown: common ancestor | *A. palliata* carries 2 of 3 informative boundaries | All 7 (+ *A. palliata*) | None | None | 274 | 96.6 | Yes | *A. guariba* carries a later re-join of the same copy. |

| Association (HSA) | Class | Node (where it arose) | Dating basis | Howler assemblies carrying it | Outgroups carrying it | Painting reports (taxa) | Copy size (kb) | Copy identity to home (%) | Read support | Notes |
|---|---|---|---|---|---|---|---|---|---|---|
| | | of *A. palliata* and the South American howlers | (reads and assembly); split in *Ateles* (minimum age) | | | | | | | |
| 10/15 | Duplication | Genus crown: common ancestor of *A. palliata* and the South American howlers | *A. palliata* carries one boundary (reads and assembly); split in all outgroups (minimum age) | All 7 (+ *A. palliata*) | None | None | 130 | 97.0 | Yes | Young LINE-1 (AloPal-5.34) at both HSA 10 edges. |
| 4/11 | Duplication | South American crown: common ancestor of *A. guariba* and the other South American howlers | Both boundaries identical in all 7 assemblies, *A. guariba* included; *A. palliata* not testable (minimum age) | All 7 | None | *A. pigra* (a Mb-scale association, not this copy) | 215 | 98.2 | Yes | Copy unit present twice in *A. macconnelli*, inside Mb-scale mosaic clusters. |
| 8/10 | Duplication | South American crown: common ancestor of *A. guariba* and the other South American howlers | HSA 10 junction identical in *A. discolor* 3273, *A. ululata*, *A. guariba*, *A. puruensis* and *A. macconnelli*; *A. caraya* carries the copy (Table S4) but its junction is not assembled; split in all outgroups (minimum age) | *A. discolor*, *A. ululata*, *A. guariba*, *A. puruensis*, *A. macconnelli* (HSA 8 side: *A. discolor*, *A. ululata*) | None | None | 215 | 97.5 | Untestable | A howler-specific chromosome-end duplicon element carrying an HSA 10 passenger; attached to HSA 8 only in the *A. belzebul* complex. Reads would need 68–120 kb anchors. |
| 9/17 | Duplication | South American crown: common ancestor of *A. guariba* and the other South American howlers | 278 bp junction insertion identical in all 7 assemblies, *A. guariba* included; split in *Ateles* and marmoset (minimum age) | All 7 | None | None | 142 | 97.4 | Yes | HSA 9 segment (ZNF782, CTSV) inserted at HSA 17 46.5 Mb; copy divergence places the copied sequence on the *Alouatta* stem. |
| 16/17 | Duplication | South American crown: common ancestor of *A. guariba* and the other South American howlers | HSA 17-side insertion junction read in all six South American samples; HSA 17 unbroken in *Ateles*, marmoset, *Saimiri* and *Pithecia* (minimum age) | *A. caraya* (HSA 17 side; read in all six South American samples) | None | None | 171 | 97.0 | Yes | HSA 16 mosaic inserted inside HSA 17; its mosaic-side boundary is an atelid adjacency shared with *Ateles*. |
| 2/8 | Duplication | Common ancestor of the *A. belzebul* complex, *A. caraya* and the seniculus group | Copy junction read in *A. caraya*, both *A. discolor*, *A. ululata* and *A. puruensis*; not detected in *A. palliata* (minimum age) | *A. caraya*, *A. discolor* 3273 (assembled); read in 5 of 6 South American samples | None | None | 118 | 96.7 | Yes | The copy is older than its current junction. A young LINE-1 lies at the HSA 2\|8 joint. |

| Association (HSA) | Class | Node (where it arose) | Dating basis | Howler assemblies carrying it | Outgroups carrying it | Painting reports (taxa) | Copy size (kb) | Copy identity to home (%) | Read support | Notes |
| --- | --- | --- | --- | --- | --- | --- | --- | --- | --- | --- |
| 7/18 | Duplication | Common ancestor of the *A. belzebul* complex, *A. caraya* and the seniculus group | Copy junction in both *A. discolor*, *A. ululata* and *A. macconnelli*; split in all outgroups (minimum age) | both *A. discolor*, *A. ululata*, *A. macconnelli* | None | None | 254 | 96.5 | Untestable | No unique anchor for the strict read test (reads support it at the relaxed tier). *A. macconnelli* matches fall at two paralogous loci. |

#### Table S3. Architecture of rearrangement and duplication junctions.

One row per junction of the 13 rearrangements in Table S2, in the same order (pter and qter, ends of the short and long arms); within Atelidae the two HSA 10/16 inversion ends agree to within 14 bp (HSA 16) and 0 bp (HSA 10) in the calJac4 frame (Supplementary Text); the ancestral 5/7 and 10/16 fusion junctions were not assembled in any howler and are described from outgroups. Junctions were read in the marmoset calJac240 frame unless marmoset already has the join, and all were classified with the same scheme. Ten rearrangement junctions could be read at the sequence level (excluding the unresolved *A. macconnelli*-only intervals), and seven of these resolve to the base pair. Four are simple joins (both 5/11 products, 10/16 J10a and 5/7 J5a), and three contain kilobase-scale insertions (4/15, 10/16 J10b and 2/16 J2a). The last three lines summarize the junctions of the duplicated segments, each distinct junction counted once, against synthetic random joins classified the same way.

| Association (HSA) | Junction | Frame | Resolution | Join class | Inserted / microhomology (bp) | Repeat at join | Shared to the base pair across howlers | Read support |
| --- | --- | --- | --- | --- | --- | --- | --- | --- |
| 3/21 | J3a (ancestral junction) | Human T2T (marmoset already joined) | Kilobase interval | Uncharacterized insert; ancestral state, no howler join event | 3,813 bp unaligned between flanks; microhomology n.a. | Not annotated | 7/7 (flanks base-identical); *Ateles*, *Saimiri*, *Aotus*, *Pithecia* 92.7–95.5% identical | Yes: *A. macconnelli* 8 HiFi reads; *A. caraya*, *A. discolor* HiFi |
| 14/15 | J14b (ancestral junction) | Human T2T (marmoset carries 14/15) | Kilobase interval | Subtelomeric-duplicon mosaic; ancestral state, no howler join event | 34 kb mosaic; microhomology n.a. | Subtelomeric duplicons | 7/7 (whole 34 kb window 98.6–98.9% identical); *Aotus* co-linear | Yes: nanopore end to end in *A. caraya*, *A. discolor*, *A. ululata*, *A. puruensis*; untestable in *A. guariba*, *A. discolor* NG1520, *A. macconnelli* |
| 2/16 | J2a (HSA 2 side) | Human T2T | Base pair | Kilobase-scale insertion: join into a pericentromeric duplicated unit | 1 bp joint, then ~36 kb HSA 16 pericentromeric unit (+5 kb HSA 12); 3 bp overlap | Pericentromeric segmental-duplication unit (16q11.2) | 7/7; no outgroup (*Alouatta*-stem fission) | Yes: *A. ululata* 2 HiFi reads |
| 2/16 | J2b (HSA 16 side) | Human T2T | Kilobase interval | Unresolved (pericentromeric) | 8 kb gap | Pericentromeric segmental-duplication unit | 4/7 whole gap; edges 6/7 | Partial: nanopore reads cross the unit–gap–16q join (*A. discolor*); whole 81–151 kb attachment not spannable |
| 5/7 | J5-anc (original fusion, 5qter\|7pter) | Human/macaque (unfused); *Aotus*, *Pithecia*, marmoset | Not readable (not assembled in any howler) | End-to-end | *Aotus* 12–17 kb; *Pithecia* 733 kb; marmoset 2.6 Mb duplication mosaic holding the chr2 centromere | Subtelomeric duplicons; alpha satellite (marmoset); no telomeric array | n.a. | n.a. |
| 5/7 | J5a (atelid inversion end) | Marmoset calJac240 | Base pair | Simple join | 3–12 bp inserted (3–4 bp in four howlers, 12 bp in *A. guariba*); no microhomology beyond a 2 bp overlap | None annotated; no telomeric array | 7/7; *Ateles* 95.8% identical | Yes: HiFi in *A. caraya*, both *A. discolor*, *A. ululata* |

| Association (HSA) | Junction | Frame | Resolution | Join class | Inserted / microhomology (bp) | Repeat at join | Shared to the base pair across howlers | Read support |
| --- | --- | --- | --- | --- | --- | --- | --- | --- |
| 8/18 | *A. macconnelli* junction | Marmoset calJac240 + human T2T | Not resolved (7.1 Mb interval) | Pericentromeric–pericentromeric; marmoset junction is the chr13 centromere | n.a. | 3.2 Mb 46 bp satellite array | *A. macconnelli* only (not spanned in the other 6 assemblies); joined in *Saimiri*, *Pithecia*, *Ateles* | Untestable (0 spanning reads) |
| 10/16 | J10-anc (original fusion) | Marmoset T2T (fused) vs human (unfused) | Not readable (not assembled in any howler) | Junction occupied by the marmoset chr12 centromere | 4.19 Mb centromeric domain | Alpha satellite | n.a. | n.a. |
| 10/16 | J10a (atelid inversion end) | Marmoset calJac240 | Base pair | Simple join | 1 bp inserted; no microhomology beyond a 2 bp overlap | None shared: HSA 16 side ends a howler tandem array (11 kb unit); HSA 10 side inside an ERV1 LTR | 7/7; *Ateles* at the same base | Yes: *A. ululata* 8, *A. discolor* NG1520 4, *A. macconnelli* 1 HiFi reads |
| 10/16 | J10b (atelid inversion end) | Marmoset calJac240 | Base pair (both flanks) | Kilobase-scale insertion of transposable elements | 13,848–13,859 bp insert (complete provirus); 1 bp microhomology | LTR, AloPal-1.227/HERV-Fc2 provirus, Alu, SVA | 7/7; *Ateles* has the same breakpoints with a different ~20 kb insert | Yes: nanopore spans the whole insert in all six South American samples |
| 4/15 | J4 | Marmoset calJac240 | Base pair at one flank; mosaic pieces at alignment resolution | Kilobase-scale insertion: templated breakpoint-neighborhood copies beside a LINE-1 | ~1.7–2.2 kb mosaic (*A. discolor* +1.8 kb); 0 bp microhomology | LINE-1 5′ truncation point (AloPal-5.34); AluSx3 | 6/7 (*A. discolor* same breakpoints, longer insert); *Ateles* 95.6% identical | Yes: HiFi and nanopore in *A. discolor*, *A. caraya*, *A. puruensis* |
| 3/15 (X2) | *A. macconnelli* junction | Marmoset calJac240 + human T2T | Not resolved (582 kb interval) | Interior–interior | n.a. | 892/1,784 bp tandem arrays | *A. macconnelli* only (not spanned in the other 6 assemblies) | Untestable (0 spanning reads) |
| 1/20 | *A. macconnelli* junction | Marmoset calJac240 + human T2T | Not resolved (280 kb interval) | 1p end–interior 20p (frames disagree on the HSA 1 side) | n.a. | No satellite | *A. macconnelli* only (not spanned in the other 6 assemblies) | Untestable (0 spanning reads) |
| 7/8 | *A. macconnelli* junction | Marmoset calJac240 + human T2T | Not resolved (0.33 Mb interval) | End-to-end (7pter\|8qter) | n.a. | 0.53 Mb segmental-duplication mosaic; no satellite | *A. macconnelli* only (not spanned in the other 6 assemblies) | Untestable (0 spanning reads) |
| 5/11 | J11a (reciprocal product 1) | Marmoset calJac240 | Base pair | Simple join (clean two-break exchange) | 1 bp inserted; 0 bp microhomology | None annotated; no telomeric array | *A. puruensis* only (breakpoints 6 bp apart on HSA 5, 2 bp on HSA 11) | Yes: *A. puruensis* 6 HiFi, 16 nanopore reads |
| 5/11 | J11b (reciprocal product 2) | Marmoset calJac240 | Base pair | Simple join (clean two-break exchange) | 0 bp inserted; 0 bp microhomology | None annotated; no telomeric array | *A. puruensis* only | Yes: *A. puruensis* 10 HiFi, 14 nanopore reads |
| 19/22 | *A. macconnelli* junction | Marmoset calJac240 + human T2T | Not resolved (251 kb interval) | End-to-end | n.a. | ~1.1 kb 19p subtelomeric array; no alpha satellite | *A. macconnelli* only (not spanned in the other 6 assemblies) | Untestable (0 spanning reads) |
| 7/14 | *A. macconnelli* junction | Marmoset calJac240 + human T2T | Not resolved (13.6 Mb interval) | Pericentromeric (7p11)–terminal (14qter) | n.a. | 4.34 Mb alpha-like satellite array | *A. macconnelli* only (not spanned in the other 6 assemblies) | Untestable (0 spanning reads) |
| Duplicated segments (summary) | 58 distinct *Alouatta*-derived, base-resolved copy junctions, each counted once | One reference assembly per junction; parents in *Ateles* > marmoset | Base pair | 19 templated insertion (33%); 4 blunt (7%); 35 other (microhomology, short or untemplated inserts) | — | — | Sharing recorded per junction (Supplementary Methods 3) | Copy junctions of 12 of 14 duplications spanned by nanopore reads |

| Association (HSA) | Junction | Frame | Resolution | Join class | Inserted / microhomology (bp) | Repeat at join | Shared to the base pair across howlers | Read support |
|---|---|---|---|---|---|---|---|---|
| Random joins (*Ateles* frame) | 389 synthetic joins of random *A. macconnelli* loci | *Ateles* | Base pair | 6% templated insertion; 50% blunt | — | — | — | — |
| Random joins (marmoset frame) | 339 synthetic joins of random *A. macconnelli* loci | Marmoset calJac240 | Base pair | 14% templated insertion; 41% blunt | — | — | — | — |

### Table S4. Reading frames of genes in duplicated segments.

Genes overlapping the 14 duplicated segments (human MANE Select proteins aligned with miniprot; hits $\geq$ 80% identical to human). Each cell gives the status of the best hit on a catalog copy in that assembly: intact ($\geq$ 90% of the protein aligned, no frameshift or premature stop), partial ($<$ 90% aligned, no lesion) or disrupted (frameshift or stop); several statuses mean several copies (number in parentheses), as for the multi-copy 1/18 and 8/10 families. – , no hit on a copy. Lesions were not checked against reads; the same genes at home or other loci are disrupted in 16 of 129 full-length hits, the error floor of the drafts, and *A. macconnelli* (HiFi) is the most reliable assembly. Genes only partly inside a segment are expected to be truncated on the copy.

| Gene | Association (HSA) | Gene wholly in copied segment | *A. macconnelli* copy | *A. caraya* copy | *A. discolor* 3273 copy | *A. discolor* NG1520 copy | *A. ululata* copy | *A. guariba* copy | *A. puruensis* copy |
| --- | --- | --- | --- | --- | --- | --- | --- | --- | --- |
| *TEKT5* | 16/17 | yes | – | – | – | partial | – | intact | – |
| *RPL14* | 3/12 | yes | intact | intact | intact | intact | intact | disrupted | disrupted |
| *ZNF619* | 3/12 | yes | disrupted | disrupted | disrupted | disrupted | disrupted | disrupted | disrupted |
| *ZNF620* | 3/12 | yes | disrupted | disrupted | disrupted | disrupted | disrupted | disrupted | disrupted |
| *ZNF621* | 3/12 | yes | intact | intact | intact | intact | intact | intact | intact |
| *PDCD7* | 8/10 | yes | intact/disrupted (2) | disrupted | intact | – | disrupted | – | – |
| *UBAP1L* | 8/10 | yes | intact/disrupted (3) | disrupted (3) | disrupted (3) | disrupted (2) | disrupted (2) | disrupted (2) | intact/disrupted (3) |
| *CTSV* | 9/17 | yes | – | disrupted | disrupted (2) | partial | disrupted (2) | disrupted | partial |
| *ZNF782* | 9/17 | yes | – | disrupted | disrupted | disrupted | disrupted | disrupted | intact |
| *GLMN* | 1/18 | no | intact/disrupted (7) | disrupted (2) | intact/disrupted (2) | disrupted | partial/disrupted (2) | disrupted | partial/disrupted (4) |
| *RPAP2* | 1/18 | no | intact | disrupted | intact | partial/disrupted (3) | intact | disrupted | partial/disrupted (3) |
| *PTPN9* | 10/15 | no | – | – | – | – | – | – | – |
| *CACNG3* | 16/17 | no | – | – | – | – | – | – | – |
| *SYT17* | 16/17 | no | – | – | disrupted | – | – | – | partial/disrupted (2) |
| *MBNL1* | 2/3 | no | – | disrupted | – | – | – | – | – |
| *HK2* | 2/8 | no | – | – | – | disrupted | – | – | – |
| *ALDH3A2* | 3/17 | no | – | – | – | – | – | – | – |
| *CACNA1C* | 3/17 | no | – | – | – | – | – | – | – |
| *HELZ* | 3/17 | no | – | – | – | – | – | – | – |
| *NMD3* | 3/17 | no | intact | intact | intact | – | intact | partial/disrupted (2) | – |
| *KIRREL3* | 4/11 | no | – | – | – | – | – | – | – |
| *CLPX* | 8/10 | no | disrupted (5) | disrupted | disrupted | disrupted | disrupted | – | disrupted |
| *NRG3* | 8/10 | no | – | – | – | – | – | – | – |
| *RASL12* | 8/10 | no | – | – | – | – | – | – | – |

#### Table S5. Genes in the southern red howler amplified sequence.

Human genes (MANE Select) overlapping the 47 amplified segments of *A. puruensis* 2397, by segment class: present only in the southern lineage, shared with *A. macconnelli*, present in all seniculus-group samples, or not assigned. Copies were located with miniprot in the 2397 and *A. macconnelli* HiFi assemblies and split into copies on contigs of the amplified sequence and other copies (home or unresolved). Each frameshift and stop was checked in the same sample's HiFi reads; intact = full-length with no read-supported lesion; unresolved = lesion without decisive read support. – , no copy of that class.

| Gene | Segment class | *A. puruensis* 2397: copies in amplified sequence | *A. puruensis* 2397: other copies | *A. macconnelli*: copies in amplified sequence | *A. macconnelli*: other copies |
| --- | --- | --- | --- | --- | --- |
| *ATP5PF* | southern lineage only | intact:2 | unresolved:1 | – | intact:2 |
| *BASP1* | southern lineage only | – | intact:2 | – | intact:2 |
| *CDH12* | southern lineage only | – | – | – | intact:2 |
| *CDH18* | southern lineage only | – | – | – | intact:2 |
| *CHGA* | southern lineage only | – | intact:2 | – | intact:2 |
| *COL16A1* | southern lineage only | – | intact:1 | – | intact:1 |
| *DPYSL3* | southern lineage only | – | – | – | intact:1 |
| *GABPA* | southern lineage only | intact:2 | – | – | intact:2 |
| *GOLGA5* | southern lineage only | – | intact:2 | – | intact:2 |
| *H3Y2* | southern lineage only | – | intact:3 | – | intact:2 |
| *HCRTR1* | southern lineage only | – | disrupted:1 | – | intact:1 |
| *ITPK1* | southern lineage only | – | – | – | intact:2 |
| *JAM2* | southern lineage only | – | – | – | intact:2 |
| *LGMN* | southern lineage only | – | intact:2 | – | intact:2 |
| *NOBOX* | southern lineage only | intact:1 | intact:2 | – | intact:2 |
| *PEF1* | southern lineage only | – | intact:2 | – | intact:1 |
| *PPP2R2B* | southern lineage only | – | – | – | intact:1 |
| *STK32A* | southern lineage only | – | intact:1 | – | intact:1 |
| *TUBGCP5* | southern lineage only | disrupted:1 | intact:1 | – | intact:2 |
| *ARSD* | A. macconnelli and southern lineage | intact:1 | intact:1 | – | intact:1 |
| *ARSL* | A. macconnelli and southern lineage | intact:1 | intact:1 | intact:6 | intact:4; disrupted:1 |
| *GYG2* | A. macconnelli and southern lineage | – | – | – | intact:1 |
| *MDM4* | A. macconnelli and southern lineage | intact:1 | unresolved:2 | intact:1 | intact:2 |
| *PIK3C2B* | A. macconnelli and southern lineage | – | – | – | intact:1 |
| *ALKAL1* | all seniculus-group samples | intact:1 | intact:4 | – | intact:2 |
| *CADM2* | all seniculus-group samples | – | – | disrupted:1 | intact:2 |
| *COL6A1* | all seniculus-group samples | – | intact:1 | disrupted:1 | intact:1 |
| *COL6A2* | all seniculus-group samples | disrupted:1 | intact:1; disrupted:1 | – | intact:1 |
| *DIP2A* | all seniculus-group samples | intact:1 | unresolved:1 | disrupted:1 | intact:1 |
| *DNAAF19* | all seniculus-group samples | – | intact:1 | – | intact:1 |
| *EFTUD2* | all seniculus-group samples | – | intact:1 | – | intact:1 |
| *FAM187A* | all seniculus-group samples | – | intact:1 | – | intact:1 |
| *FRG1* | all seniculus-group samples | intact:2 | intact:2 | disrupted:1 | intact:2 |
| *FTCD* | all seniculus-group samples | disrupted:1 | intact:1; disrupted:1 | – | intact:1 |

| Gene | Segment class | *A. puruensis* 2397: copies in amplified sequence | *A. puruensis* 2397: other copies | *A. macconnelli*: copies in amplified sequence | *A. macconnelli*: other copies |
|---|---|---|---|---|---|
| *GFAP* | all seniculus-group samples | – | intact:1 | – | intact:1 |
| *HIGD1B* | all seniculus-group samples | – | intact:2 | – | intact:1 |
| *LSS* | all seniculus-group samples | intact:2 | – | intact:1 | intact:1 |
| *MCM3AP* | all seniculus-group samples | – | – | – | intact:1 |
| *PRMT2* | all seniculus-group samples | disrupted:2 | intact:1 | disrupted:1 | intact:2 |
| *RB1CC1* | all seniculus-group samples | – | – | – | intact:2 |
| *S100B* | all seniculus-group samples | – | intact:1 | – | intact:1 |
| *SPATC1L* | all seniculus-group samples | disrupted:1 | disrupted:1 | intact:1 | intact:1 |
| *UMODL1* | all seniculus-group samples | – | disrupted:1 | – | intact:2 |
| *USP18* | all seniculus-group samples | disrupted:2 | intact:1 | – | intact:1; disrupted:1 |
| *ZBTB21* | all seniculus-group samples | – | intact:1; disrupted:1 | disrupted:1 | intact:1 |
| *ARMC7* | unassigned | intact:1 | intact:1 | – | intact:1 |
| *NT5C* | unassigned | intact:1 | intact:1 | – | intact:1 |
| *SLC16A5* | unassigned | disrupted:1 | disrupted:1 | – | disrupted:1 |
| *BEST4* | unassigned | – | intact:1; disrupted:1 | – | intact:2 |
| *BTBD19* | unassigned | – | intact:2 | – | intact:2 |
| *CTTN* | unassigned | – | – | – | intact:2 |
| *DYNLT4* | unassigned | – | intact:2 | – | intact:2 |
| *EIF2B3* | unassigned | – | – | – | intact:2 |
| *KIF2C* | unassigned | – | intact:1 | – | intact:2 |
| *NSF* | unassigned | – | – | – | intact:1 |
| *PLK3* | unassigned | – | intact:1; disrupted:1 | – | intact:2 |
| *PPFIA1* | unassigned | – | intact:1; disrupted:1 | disrupted:2 | intact:1 |
| *PPP2R3B* | unassigned | – | – | intact:1 | – |
| *PTCH2* | unassigned | – | intact:1 | – | intact:2 |
| *RPRML* | unassigned | intact:1 | – | – | intact:3 |
| *RPS8* | unassigned | – | intact:2 | – | intact:2 |

### Table S6. Validation of single-genome gene-loss calls.

(A) Long-read tests of randomly sampled gene-loss lesions found in a single assembly or shared by all panel assemblies, scored from each sample's own reads (≥3 spanning reads, MAPQ ≥20; contradicted ≤30% and supported ≥70% of reads carrying the lesion). Dog Tasha assemblies were tested with Illumina reads. (B) Fraction of losses called by k agreeing panel assemblies that are also called lost by a near-complete genome of the clade, averaged over subsets. (C) Single-genome losses that survive comparison of four assemblies (lost in at least one and intact in none, relative to the mean single-assembly count) in released TOGA2 calls (Malovichko et al. 2026) for the 57 mammal genera with ≥4 assemblies from ≥2 species, using genes intact in an outgroup genus; strict = L, lenient = L or UL; blank where fewer than 30 calls per genome. Because the numerator counts genes lost in any of the four assemblies (and intact in none) whereas the denominator is the mean count per assembly, values can exceed 100% when the other assemblies score most of these genes as uncertain (e.g., *Cacajao*, *Cheracebus*).

| Clade | Assembly | Technology | Single-assembly: tested | Single-assembly: contradicted | Single-assembly: supported | Single-assembly: mixed | Shared: tested | Shared: contradicted | Shared: supported | Shared: mixed |
|---|---|---|---|---|---|---|---|---|---|---|
| Alouatta | *A. puruensis 2397* | ONT, HiFi-polished | 34 | 19 (56%) | 10 | 5 | 59 | 1 (2%) | 58 | 0 |
| Macaca | *M. nemestrina MT5* | HiFi | 42 | 27 (64%) | 9 | 6 | 35 | 0 (0%) | 34 | 1 |
| Hylobatidae | *N. leucogenys HiFi* | HiFi | 47 | 20 (43%) | 14 | 13 | 48 | 0 (0%) | 45 | 3 |
| Hylobatidae | *N. leucogenys CLR* | CLR | 47 | 22 (47%) | 18 | 7 | 50 | 0 (0%) | 50 | 0 |
| Hylobatidae | *N. leucogenys Sanger* | Sanger | 50 | 35 (70%) | 15 | 0 | 48 | 2 (4%) | 44 | 2 |
| Myotis | *M. evotis* | HiFi | 49 | 6 (12%) | 26 | 17 | 49 | 0 (0%) | 47 | 2 |
| Myotis | *M. californicus* | HiFi | 35 | 7 (20%) | 22 | 6 | 49 | 0 (0%) | 49 | 0 |
| Myotis | *M. auriculus* | HiFi | 36 | 5 (14%) | 24 | 7 | 50 | 1 (2%) | 49 | 0 |
| Canina | *C. aureus* | HiFi | 23 | 10 (43%) | 9 | 4 | 46 | 0 (0%) | 46 | 0 |
| Canina | *Dog ROS_Cfam_2.0* | Verkko (HiFi+ONT) | 19 | 3 (16%) | 11 | 5 | 49 | 0 (0%) | 44 | 5 |
| Canina | *Dog ROS_Cfam_2.0 alt* | Verkko alt haplotype | 49 | 4 (8%) | 34 | 11 | 49 | 0 (0%) | 41 | 8 |
| Canina | *Dog Tasha CanFam3.1* | Sanger (CanFam3.1) | 32 | 16 (50%) | 16 | 0 | 42 | 1 (2%) | 39 | 2 |
| Canina | *Dog Tasha Dog10K* | CLR (Dog10K) | 31 | 15 (48%) | 15 | 1 | 39 | 1 (3%) | 36 | 2 |
| Alouatta | *A. guariba* | ONT, HiFi-polished | 29 | 19 (66%) | 5 | 5 | | | | |
| Alouatta | *A. discolor* | ONT, HiFi-polished | 41 | 32 (78%) | 5 | 4 | | | | |
| Alouatta | *A. ululata* | ONT, HiFi-polished | 28 | 19 (68%) | 5 | 4 | | | | |
| Alouatta | *A. macconnelli* | HiFi (Liu et al. 2026) | 28 | 0 (0%) | 19 | 9 | | | | |

(B)

| Clade | Benchmark genome | Assemblies agreeing (k) | Subsets | Mean calls | Confirmed by benchmark |
| --- | --- | --- | --- | --- | --- |
| Macaca | M. mulatta T2T | 1 | 5 | 219.4 | 17.4% |
| Macaca | M. mulatta T2T | 2 | 10 | 39.7 | 77.0% |
| Macaca | M. mulatta T2T | 3 | 10 | 28.6 | 93.9% |
| Macaca | M. mulatta T2T | 4 | 5 | 25.8 | 97.7% |
| Macaca | M. mulatta T2T | 5 | 1 | 24.0 | 100.0% |
| Macaca | M. fascicularis T2T | 1 | 5 | 219.4 | 18.2% |
| Macaca | M. fascicularis T2T | 2 | 10 | 39.7 | 80.1% |
| Macaca | M. fascicularis T2T | 3 | 10 | 28.6 | 95.9% |
| Macaca | M. fascicularis T2T | 4 | 5 | 25.8 | 98.5% |
| Macaca | M. fascicularis T2T | 5 | 1 | 24.0 | 100.0% |
| Hylobatidae | S. syndactylus T2T | 1 | 4 | 463.5 | 29.8% |
| Hylobatidae | S. syndactylus T2T | 2 | 6 | 146.7 | 72.8% |
| Hylobatidae | S. syndactylus T2T | 3 | 4 | 110.5 | 88.1% |
| Hylobatidae | S. syndactylus T2T | 4 | 1 | 100.0 | 94.0% |
| Myotis | M. evotis | 1 | 4 | 224.0 | 60.5% |
| Myotis | M. evotis | 2 | 6 | 119.2 | 87.2% |
| Myotis | M. evotis | 3 | 4 | 93.8 | 93.6% |
| Myotis | M. evotis | 4 | 1 | 82.0 | 95.1% |
| Canina | Dog ROS_Cfam_2.0 | 1 | 3 | 158.7 | 56.7% |
| Canina | Dog ROS_Cfam_2.0 | 2 | 3 | 87.3 | 90.1% |
| Canina | Dog ROS_Cfam_2.0 | 3 | 1 | 73.0 | 95.9% |

(C)

| Order | Family | Genus | Species | Assemblies | Conspecific fill | Shared by four (strict) | Shared by four (lenient) |
| --- | --- | --- | --- | --- | --- | --- | --- |
| Artiodactyla | Balaenopteridae | *Balaenoptera* | 7 | 13 | False | 4% | 2% |
| Artiodactyla | Bovidae | *Bos* | 7 | 11 | False | 9% | 3% |
| Artiodactyla | Bovidae | *Capra* | 5 | 7 | False | | 14% |
| Artiodactyla | Bovidae | *Ovis* | 6 | 9 | False | 3% | 1% |
| Artiodactyla | Bovidae | *Tragelaphus* | 4 | 4 | False | 5% | 4% |
| Artiodactyla | Camelidae | *Camelus* | 3 | 5 | True | 5% | 1% |
| Artiodactyla | Cervidae | *Cervus* | 5 | 7 | False | 1% | 2% |
| Artiodactyla | Cervidae | *Muntiacus* | 5 | 7 | False | 2% | 2% |
| Artiodactyla | Delphinidae | *Stenella* | 5 | 5 | False | 22% | 12% |
| Artiodactyla | Giraffidae | *Giraffa* | 2 | 6 | True | | 3% |
| Artiodactyla | Moschidae | *Moschus* | 3 | 5 | True | 17% | 7% |
| Artiodactyla | Ziphiidae | *Mesoplodon* | 5 | 8 | False | 22% | 10% |
| Carnivora | Canidae | *Canis* | 3 | 10 | True | 2% | 2% |
| Carnivora | Canidae | *Vulpes* | 5 | 6 | False | 5% | 4% |
| Carnivora | Felidae | *Felis* | 3 | 4 | True | 14% | 3% |
| Carnivora | Felidae | *Panthera* | 5 | 10 | False | | 4% |
| Carnivora | Mustelidae | *Martes* | 5 | 8 | False | | 8% |
| Carnivora | Mustelidae | *Mustela* | 8 | 11 | False | 14% | 6% |
| Carnivora | Mustelidae | *Neogale* | 3 | 4 | True | 9% | 2% |
| Carnivora | Phocidae | *Pusa* | 4 | 4 | False | 9% | 4% |
| Carnivora | Ursidae | *Ursus* | 4 | 5 | False | | 2% |
| Chiroptera | Hipposideridae | *Hipposideros* | 8 | 11 | False | 22% | 9% |
| Chiroptera | Miniopteridae | *Miniopterus* | 4 | 9 | False | 67% | 40% |

| Order | Family | Genus | Species | Assemblies | Conspecific fill | Shared by four (strict) | Shared by four (lenient) |
|---|---|---|---|---|---|---|---|
| Chiroptera | Molossidae | *Molossus* | 3 | 7 | True | 67% | 37% |
| Chiroptera | Mormoopidae | *Pteronotus* | 3 | 5 | True | 26% | 7% |
| Chiroptera | Phyllostomidae | *Artibeus* | 3 | 8 | True | 59% | 36% |
| Chiroptera | Phyllostomidae | *Phyllostomus* | 2 | 4 | True | 17% | 8% |
| Chiroptera | Pteropodidae | *Pteropus* | 6 | 8 | False | 27% | 7% |
| Chiroptera | Pteropodidae | *Rousettus* | 3 | 5 | True | 94% | 59% |
| Chiroptera | Rhinolophidae | *Rhinolophus* | 15 | 22 | False | 37% | 17% |
| Chiroptera | Vespertilionidae | *Myotis* | 27 | 39 | False | 9% | 4% |
| Chiroptera | Vespertilionidae | *Pipistrellus* | 7 | 12 | False | 25% | 12% |
| Eulipotyphla | Soricidae | *Sorex* | 7 | 8 | False | 19% | 12% |
| Lagomorpha | Leporidae | *Lepus* | 9 | 11 | False | 6% | 7% |
| Perissodactyla | Equidae | *Equus* | 7 | 15 | False | 31% | 22% |
| Primates | Atelidae | *Ateles* | 7 | 9 | False | 8% | 6% |
| Primates | Cebidae | *Callithrix* | 2 | 4 | True | 23% | 14% |
| Primates | Cebidae | *Saguinus* | 4 | 4 | False | 20% | 8% |
| Primates | Cercopithecidae | *Cercopithecus* | 4 | 5 | False | 15% | 4% |
| Primates | Cercopithecidae | *Macaca* | 10 | 13 | False | 7% | 2% |
| Primates | Cercopithecidae | *Rhinopithecus* | 3 | 4 | True | 7% | 2% |
| Primates | Cercopithecidae | *Trachypithecus* | 4 | 4 | False | 4% | 2% |
| Primates | Cheirogaleidae | *Microcebus* | 6 | 7 | False | 25% | 23% |
| Primates | Hominidae | *Pongo* | 2 | 4 | True | 15% | 6% |
| Primates | Lemuridae | *Eulemur* | 6 | 7 | False | 8% | 4% |
| Primates | Pitheciidae | *Cacajao* | 4 | 4 | False | 108% | 62% |
| Primates | Pitheciidae | *Cheracebus* | 4 | 4 | False | 105% | 66% |
| Primates | Pitheciidae | *Pithecia* | 3 | 4 | True | 12% | 9% |
| Primates | Pitheciidae | *Plecturocebus* | 11 | 11 | False | 86% | 51% |
| Rodentia | Cricetidae | *Microtus* | 9 | 11 | False | 6% | 4% |
| Rodentia | Cricetidae | *Onychomys* | 3 | 4 | True | 9% | 9% |
| Rodentia | Cricetidae | *Peromyscus* | 9 | 13 | False | 11% | 5% |
| Rodentia | Heteromyidae | *Dipodomys* | 4 | 4 | False | 41% | 11% |
| Rodentia | Muridae | *Acomys* | 6 | 8 | False | 22% | 12% |
| Rodentia | Muridae | *Mus* | 6 | 9 | False | 21% | 9% |
| Rodentia | Sciuridae | *Marmota* | 5 | 9 | False | 15% | 8% |
| Rodentia | Sciuridae | *Sciurus* | 3 | 4 | True | 9% | 3% |

#### Table S7. Published and outgroup genome assemblies and sequencing reads used in this study.

Every genome assembly and sequencing-read dataset analyzed, grouped by primary use. Each dataset is listed once; the Use column gives all of its uses. Howler assemblies and reads generated here are under BioProject PRJNA1404690 (BioSamples SAMN54722294–SAMN54722299); HiFi and nanopore runs are given as HiFi / ONT. Gene-loss panels follow Supplementary Methods 7: panel members, one independent assembly and two outgroups per clade; benchmark genomes are panel members scored separately. The *Canis aureus* assembly was analyzed as GCF_053574225.1 (VMU_Caureus_v.1.0), since replaced by version .2. The opsin survey comprised 48 assemblies; the 15 not listed elsewhere are in the last section. Citations are to the publication describing each dataset; 'unpublished' gives the submitting group. ONT, Oxford Nanopore; CLR, PacBio continuous long reads.

| Taxon | Assembly / dataset | Accession(s) | Type | Use in this study | Citation |
| --- | --- | --- | --- | --- | --- |
| **Howler genomes sequenced for this study** | | | | | |
| *Alouatta guariba* | 3636 (A_guariba_3636_HM) | GCA_059577375.1; SRR38321360 / SRR38321361 | Contig; ONT PromethION (Flye), polished with HiFi; reads PacBio HiFi (Sequel II) and ONT | Karyotype; phylogenomics and D statistics; gene-loss panel; read validation; RNASE1; opsin survey | This study |
| *Alouatta puruensis* | 2397 (A_seniculus_2397_HM) | GCA_059577395.1; SRR38321368 / SRR38321369 | Contig; ONT PromethION (Flye), polished with HiFi; reads PacBio HiFi (Sequel II) and ONT | Karyotype; amplification; phylogenomics and D statistics; gene-loss panel; read validation; RNASE1; opsin survey | This study |
| *Alouatta caraya* | F.xuxa (A_caraya_F.xuxa_HM) | GCA_059577405.1; SRR38321362 / SRR38321363 | Contig; ONT PromethION (Flye), polished with HiFi; reads PacBio HiFi (Sequel II) and ONT | Karyotype; phylogenomics and D statistics; read validation; RNASE1; opsin survey (excluded from gene-loss panel by accuracy screen) | This study |
| *Alouatta ululata* | AU1 (A_belzebul_AU1_HM) | GCA_059577435.1; SRR38321366 / SRR38321367 | Contig; ONT PromethION (Flye), polished with HiFi; reads PacBio HiFi (Sequel II) and ONT | Karyotype; phylogenomics and D statistics; gene-loss panel; read validation; RNASE1; opsin survey | This study |
| *Alouatta discolor* | NG1520 (A_belzebul_NG1520_HM) | GCA_059577445.1; SRR38321364 / SRR38321365 | Contig; ONT PromethION (Flye), polished with HiFi; reads PacBio HiFi (Sequel II) and ONT | Karyotype; phylogenomics and D statistics; gene-loss independent assembly; RNASE1; opsin survey | This study |
| *Alouatta discolor* | 3273 (A_belzebul_3273_HM) | GCA_059577455.1; SRR38321370 / SRR38321371 | Contig; ONT PromethION (Flye), polished with HiFi; reads PacBio HiFi (Sequel II) and ONT | Karyotype; phylogenomics and D statistics; gene-loss panel; read validation; RNASE1; opsin survey | This study |
| *Alouatta* spp. (88 samples) | Whole-genome resequencing | PRJNA1459536 | Illumina NovaSeq 6000, 2 × 150 bp | Population (variant calling, D statistics, qpGraph, ABC; amplification and opsin copy-number screens) | This study |
| **Published howler genomes and reads** | | | | | |
| *Alouatta macconnelli* | Liu et al. primary contigs | GWHJJGU00000000.1 | Contig; PacBio HiFi | Karyotype frame (base-level alignment, read mapping); gene-loss panel; RNASE1; opsin array reference and survey | Liu et al. 2026 |
| *Alouatta macconnelli* | HiFi reads of the assembled sample | CRA043578 (CRR3129063, CRR3129064) | PacBio HiFi | Read validation (gene loss, junctions) | Liu et al. 2026 |
| *Alouatta palliata* | AloPal_v1_BIUU | GCA_004027835.1 | Scaffold; Illumina | Junction anatomy; opsin survey | Zoonomia Consortium 2020 |
| *Alouatta palliata* | PGDP_AloPal | GCA_963573975.1 | Scaffold; Illumina | Junction anatomy; opsin survey | Kuderna et al. 2023 |

| Taxon | Assembly / dataset | Accession(s) | Type | Use in this study | Citation |
|---|---|---|---|---|---|
| *Alouatta palliata* | Short reads (AloPal_1_DISCOVAR) | SRR9987985 | Illumina HiSeq 2500, 2 × 250 bp (about 31×) | Targeted genotyping (gene-loss derived states, RNASE1 and opsin junctions); gene trees (7,818-tree set); qpGraph root check | Zoonomia Consortium 2020 |
| *Alouatta* spp. (35 genomes) | Primate Genome Diversity Project | PRJEB59576 | Illumina short reads (about 40×) | Population (variant calling, D statistics; amplification and opsin copy-number screens) | Kuderna et al. 2023 |
| *Alouatta* spp. (51 genomes) | Amazonian howler resequencing | PRJEB104390 | Illumina short reads | Population (opsin copy-number and southern amplification screens only) | Batista et al. 2026 |
| **Reference frames and platyrrhine outgroups** | | | | | |
| *Homo sapiens* | T2T-CHM13v2.0 | GCA_009914755.4 | Complete (T2T); PacBio HiFi + ONT | Karyotype frame; opsin survey | Nurk et al. 2022 |
| *Callithrix jacchus* | calJac240_pri | GCF_049354715.1 | Chromosome (T2T); ONT + PacBio | Karyotype frame (junctions, breakpoints, dating); assembly genotyping for D and D-FOIL; opsin survey; gene-tree and species-tree outgroup | Hebbar et al. 2026 |
| *Saguinus oedipus* | ASM3183507v1 | GCA_031835075.1 | Assembly | Outgroup for selecting single-copy BUSCO loci and in gene trees | unpublished |
| *Callithrix jacchus* | calJac4 (Callithrix_jacchus_cj1700_1.1) | GCF_009663435.1 | Chromosome; PacBio CLR | Outgroup (karyotype; HSA 10/16 inversion frame); opsin survey | Yang et al. 2021 |
| *Callithrix jacchus* | mCalJa1.2.pat.X | GCF_011100555.1 | Chromosome; PacBio CLR + Hi-C | Annotation source (Liftoff transfer of RefSeq genes) | Yang et al. 2021 |
| *Saimiri boliviensis* | mSaiBol1.pri | GCF_048565385.1 | Chromosome; PacBio HiFi + Hi-C | Outgroup (karyotype, dating; polarizing synonymous differences); opsin survey | Unpublished (Vertebrate Genomes Project) |
| *Aotus nancymaae* | Anan_2.0 | GCF_000952055.2 | Scaffold; PacBio + Illumina | Outgroup (karyotype, dating); opsin survey | Unpublished (Baylor College of Medicine) |
| *Ateles hybridus* | ORGONE_01 | GCA_916098195.1 | Scaffold; ONT | Outgroup (karyotype, dating, junctions, gene trees, qpGraph root check, RNASE1 tree root); opsin array comparison and survey | Unpublished (ORG.one) |
| *Ateles geoffroyi* | ASM2378355v1 | GCA_023783555.1 | Contig; PacBio CLR | Population reference (read mapping, variant calling); outgroup (junctions, RNASE1, opsin dating); opsin array comparison and survey | Shao et al. 2023 |
| *Ateles geoffroyi* | AteGeo_v1_BIUU | GCA_004024785.1 | Scaffold; Illumina | Outgroup (gene loss, *Alouatta* panel) | Zoonomia Consortium 2020 |
| *Ateles belzebuth* | USFQ_Abelze_01 | GCA_057808415.1 | Contig; ONT | Outgroup (gene loss, *Alouatta* panel; RNASE1) | Unpublished (ORG.one, Universidad San Francisco de Quito) |
| *Pithecia pithecia* | Pithecia_pithecia_HiC | GCA_028551515.1 | Chromosome; Illumina + Hi-C | Outgroup (karyotype, dating, HSA 10/16 inversion breakpoints); opsin survey | DNA Zoo; Dudchenko et al. 2017 |
| **Gene-loss panel: *Macaca*** | | | | | |
| *Macaca mulatta* | T2T-MMU8v2.0 | GCF_049350105.2 | Complete (T2T); ONT + PacBio HiFi | Gene-loss panel and benchmark; accuracy-screen proteome; outgroup (karyotype, dating); opsin survey | Zhang et al. 2026 |
| *Macaca fascicularis* | T2T-MFA8v1.1 | GCF_037993035.2 | Complete (T2T); PacBio + ONT | Gene-loss panel and benchmark; opsin survey | Zhang et al. 2025 |
| *Macaca nemestrina* | MT5 | GCA_965153045.1 | Contig; PacBio HiFi | Gene-loss panel; read validation; opsin survey | Porsborg et al. 2025 |
| *Macaca thibetana* | ASM2454274v1 | GCF_024542745.1 | Chromosome; PacBio CLR | Gene-loss panel; opsin survey | Zhang et al. 2022 |
| *Macaca cyclopis* | MCyc01 | GCA_026956025.1 | Chromosome; ONT + Illumina | Gene-loss panel; opsin survey | Chiu et al. 2023 |
| *Macaca sylvanus* | RU_MAGOT_1.0 | GCA_059928145.1 | Contig; ONT + Illumina | Gene-loss panel; opsin survey | Unpublished (Kurchatov Institute) |
| *Macaca silenus* | ASM2380736v1 | GCA_023807365.1 | Contig; ONT | Gene-loss panel; opsin survey | Shao et al. 2023 |

| Taxon | Assembly / dataset | Accession(s) | Type | Use in this study | Citation |
| --- | --- | --- | --- | --- | --- |
| *Macaca nemestrina* | mMacNem.hap1 | GCF_043159975.1 | Chromosome; PacBio HiFi + Hi-C | Gene-loss independent assembly; opsin survey | Unpublished (Vertebrate Genomes Project; Rhie et al. 2021) |
| *Papio papio* | BT15 | GCA_965153135.1 | Contig; PacBio HiFi | Outgroup (gene loss); opsin survey | Porsborg et al. 2025 |
| *Theropithecus gelada* | Tgel_1.0 | GCA_003255815.1 | Chromosome; Illumina | Outgroup (gene loss) | Chiou et al. 2022 |
| **Gene-loss panel: Hylobatidae** | | | | | |
| *Symphalangus syndactylus* | NHGRI_mSymSyn1-v2.1_pri | GCF_028878055.3 | Chromosome (T2T); PacBio + ONT | Gene-loss panel and benchmark; opsin survey | Yoo et al. 2025 |
| *Nomascus leucogenys* | ASM3022191v1 | GCA_030221915.1 | Contig; PacBio HiFi | Gene-loss panel; read validation | Mao et al. 2024 |
| *Hoolock leuconedys* | UCONN_HLeu1 | GCA_047372625.1 | Chromosome; ONT + PacBio + Illumina | Gene-loss panel | Hartley et al. 2025 |
| *Hylobates pileatus* | ASM2149846v1 | GCA_021498465.1 | Chromosome; ONT | Gene-loss panel | Shao et al. 2023 |
| *Hylobates moloch* | HMol_V3 | GCF_009828535.3 | Scaffold; Illumina, ONT, PacBio, Hi-C | Gene-loss panel | Escalona et al. 2023 |
| *Nomascus leucogenys* | KCB93007 (ASM4011311v1) | GCA_040113115.1 | Chromosome; PacBio | Gene-loss independent assembly | Luo et al. 2024 |
| *Pongo abelii* | NHGRI_mPonAbe1-v2.1_pri | GCF_028885655.2 | Chromosome (T2T); PacBio + ONT | Outgroup (gene loss); opsin survey | Yoo et al. 2025 |
| *Pan troglodytes* | NHGRI_mPanTro3-v2.1_pri | GCF_028858775.2 | Chromosome (T2T); PacBio + ONT | Outgroup (gene loss); opsin survey | Yoo et al. 2025 |
| **Gene-loss panel: *Myotis*** | | | | | |
| *Myotis evotis* | mMyoEvo1.0 | GCA_056320405.1 | Chromosome; PacBio HiFi + Illumina | Gene-loss panel and benchmark; read validation | Vazquez et al. 2026 |
| *Myotis californicus* | mMyoCai1.0 | GCA_056320955.1 | Chromosome; PacBio HiFi + Illumina | Gene-loss panel; read validation | Vazquez et al. 2026 |
| *Myotis lucifugus* | mMyoLuc1.0 | GCA_048340685.1 | Chromosome; PacBio HiFi + Illumina | Gene-loss panel | Vazquez et al. 2026 |
| *Myotis nattereri* | mMyoNat1.hap1.2 | GCF_964212035.1 | Chromosome; PacBio HiFi + Hi-C | Gene-loss panel | Ménage et al. 2026 |
| *Myotis pilosus* | ASM3601025v1 | GCA_036010255.1 | Contig; ONT | Gene-loss panel | Hua et al. 2024 |
| *Myotis auriculus* | mMyoAui1.0 | GCA_056320785.1 | Chromosome; PacBio HiFi + Illumina | Read validation | Vazquez et al. 2026 |
| *Eptesicus fuscus* | DD_ASM_mEF_20220401 | GCF_027574615.1 | Chromosome; PacBio CLR + Hi-C | Outgroup (gene loss) | Unpublished (Bat1K) |
| *Neoeptesicus furinalis* | mEptFur1.hap2 | GCA_054644445.1 | Chromosome; PacBio HiFi + Omni-C | Outgroup (gene loss) | Unpublished (Bat1K) |
| **Gene-loss panel: canids** | | | | | |
| *Canis lupus familiaris* | ROS_Cfam_2.0_pri | GCA_062019780.1 | Chromosome; PacBio + ONT | Gene-loss panel and benchmark; read validation | Unpublished (National Human Genome Research Institute) |
| *Canis aureus* | VMU_Caureus_v.1.1 | GCF_053574225.2 (analyzed as GCF_053574225.1) | Chromosome; PacBio HiFi | Gene-loss panel; read validation | Winter et al. 2026 |
| *Cuon alpinus* | ASM6095673v1 | GCA_060956735.1 | Chromosome; ONT | Gene-loss panel | Wu et al. 2026 |
| *Lycaon pictus* | LycPic1.final.hap2 | GCA_040955705.1 | Chromosome; PacBio HiFi + Hi-C | Gene-loss panel | Kliver et al. 2025 |
| *Canis lupus familiaris* | LK_Cfam_Beagle_1.1 | GCA_044048985.1 | Chromosome; PacBio | Gene-loss independent assembly | Unpublished (LyuKang) |

| Taxon | Assembly / dataset | Accession(s) | Type | Use in this study | Citation |
| --- | --- | --- | --- | --- | --- |
| *Vulpes vulpes* | VulVul3 | GCF_048418805.1 | Chromosome; PacBio | Outgroup (gene loss) | Unpublished (Texas A&M University) |
| *Urocyon cinereoargenteus* | UCinereo1.0 | GCA_032313775.1 | Chromosome; PacBio + Illumina | Outgroup (gene loss) | Armstrong et al. 2024 |
| *Canis lupus familiaris* | CanFam3.1 | GCF_000002285.3 | Chromosome; Sanger | Read validation only (reported separately) | Lindblad-Toh et al. 2005; Hoeppner et al. 2014 |
| *Canis lupus familiaris* | Dog10K_Boxer_Tasha | GCF_000002285.5 | Chromosome; PacBio | Read validation only (reported separately) | Jagannathan et al. 2021 |
| **Non-howler reads used for validation** | | | | | |
| *Macaca nemestrina* | HiFi reads of MT5 | ERR14376437 | PacBio HiFi (Revio) | Read validation (gene loss, substitutions) | Porsborg et al. 2025 |
| *Nomascus leucogenys* | HiFi and ONT reads (PRJNA877605) | SRR21642079, SRR21642081 / SRR21803681 | PacBio HiFi (Sequel II); ONT (cross-check) | Read validation (gene loss, substitutions) | Mao et al. 2024 |
| *Myotis evotis* | HiFi reads of mMyoEvo1 | SRR26667393 | PacBio HiFi (Sequel II) | Read validation (gene loss, substitutions) | Vazquez et al. 2026 |
| *Myotis californicus* | HiFi reads of mMyoCai1 | SRR26667385 | PacBio HiFi (Sequel II) | Read validation (gene loss, substitutions) | Vazquez et al. 2026 |
| *Myotis auriculus* | HiFi reads of mMyoAui1 | SRR26667384 | PacBio HiFi (Sequel II) | Read validation (gene loss, substitutions) | Vazquez et al. 2026 |
| *Canis aureus* | HiFi reads (PRJNA1259920) | SRR33459363 | PacBio HiFi (Revio) | Read validation (gene loss, substitutions) | Winter et al. 2026 |
| *Canis lupus familiaris* | Nanopore reads of the ROS_Cfam_2.0 dog | SRR40904057 | ONT PromethION | Read validation (gene loss, substitutions) | Unpublished (National Human Genome Research Institute) |
| *Canis lupus familiaris* | Illumina reads of Tasha (CanFam3.1 and Dog10K individual) | SRR13131602, SRR13131603 | Illumina HiSeq X Ten, paired-end | Read validation of CanFam3.1 and Dog10K_Boxer_Tasha | Jagannathan et al. 2021 |
| **Colobine RNASE1** | | | | | |
| *Colobus guereza* | ASM3024704v1 | GCA_030247045.1 | Chromosome; ONT | RNASE1 (colobine copies) | Zhou et al. 2023 |
| *Colobus angolensis palliatus* | Cang.pa_1.0 | GCF_000951035.1 | Scaffold; Illumina | RNASE1 (colobine copies); opsin survey | Unpublished (Baylor College of Medicine) |
| *Piliocolobus tephrosceles* | ASM277652v5 | GCA_002776525.5 | Chromosome; Illumina | RNASE1 (colobine copies) | Simons et al. 2019 |
| *Nasalis larvatus* | ASM4783464v1 | GCA_047834645.1 | Chromosome; PacBio CLR + Illumina | RNASE1 (colobine copies) | Qi et al. 2023 |
| *Rhinopithecus roxellana* | ASM756505v1 | GCF_007565055.1 | Chromosome; PacBio CLR | RNASE1 (colobine copies); opsin survey | Wang et al. 2019 |
| *Rhinopithecus strykeri* | ASM2376470v1 | GCA_023764705.1 | Contig; ONT | RNASE1 (colobine copies) | Shao et al. 2023 |
| *Pygathrix nigripes* | ASM4765524v1 | GCA_047655245.1 | Chromosome; PacBio + Illumina | RNASE1 (colobine copies) | Qi et al. 2023 |
| *Pygathrix nigripes* | ASM2376469v1 (alternative assembly) | GCA_023764695.1 | Contig; PacBio CLR | RNASE1 (colobine copies) | Shao et al. 2023 |
| *Semnopithecus entellus* | SemEnt | GCA_047655295.1 | Contig; ONT | RNASE1 (colobine copies) | Qi et al. 2023 |
| *Trachypithecus francoisi* | Tfra_2.0 | GCF_009764315.1 | Scaffold; Illumina | RNASE1 (colobine copies); opsin survey | Liu et al. 2020 |
| *Trachypithecus germaini* | ASM4704797v1 | GCA_047047975.1 | Contig; ONT | RNASE1 (colobine copies) | Wu et al. 2022 |
| *Trachypithecus phayrei crepuscula* | ASM2376224v1 | GCA_023762245.1 | Contig; PacBio CLR | RNASE1 (colobine copies) | Shao et al. 2023 |
| *Trachypithecus shortridgei* | ASM5434569v1 | GCA_054345695.1 | Scaffold; ONT | RNASE1 (colobine copies) | Unpublished (Northwest University) |
| *Macaca mulatta* | Mmul_10 | GCF_003339765.1 | Chromosome; PacBio CLR | RNASE1 (single-copy *Macaca* locus, tree root); opsin survey | Warren et al. 2020 |

| Taxon | Assembly / dataset | Accession(s) | Type | Use in this study | Citation |
|---|---|---|---|---|---|
| *Colobus angolensis* | T2T project reads (PRJNA1501439) | SRR40728326 / SRR40728293 | PacBio HiFi (Revio) / ONT PromethION | RNASE1 (targeted assembly of the copies) | Unpublished (Pan-Primate T2T Reference Genome Project) |
| **Opsin assembly survey: assemblies not listed above** | | | | | |
| *Homo sapiens* | GRCh38.p14 | GCF_000001405.40 | Chromosome; reference (BAC/clone) | Opsin survey | Schneider et al. 2017 |
| *Pan troglodytes* | Clint_PTRv2 | GCF_002880755.1 | Chromosome; PacBio CLR | Opsin survey | Kronenberg et al. 2018 |
| *Pan paniscus* | NHGRI_mPanPan1-v2.1_pri | GCF_029289425.2 | Chromosome (T2T); PacBio + ONT | Opsin survey | Yoo et al. 2025 |
| *Gorilla gorilla gorilla* | NHGRI_mGorGor1-v2.1_pri | GCF_029281585.2 | Chromosome (T2T); PacBio + ONT | Opsin survey | Yoo et al. 2025 |
| *Gorilla gorilla gorilla* | Kamilah_GGO_v0 | GCF_008122165.1 | Chromosome; PacBio CLR | Opsin survey | Kronenberg et al. 2018 |
| *Pongo abelii* | Susie_PABv2 | GCF_002880775.1 | Chromosome; PacBio CLR | Opsin survey | Kronenberg et al. 2018 |
| *Pongo pygmaeus* | NHGRI_mPonPyg2-v2.1_pri | GCF_028885625.2 | Chromosome (T2T); PacBio + ONT | Opsin survey | Yoo et al. 2025 |
| *Macaca assamensis* | ASM2378309v1 | GCA_023783095.1 | Contig; PacBio CLR | Opsin survey | Shao et al. 2023 |
| *Macaca nigra* | mMacNir1.1 | GCA_928851695.1 | Scaffold; ONT | Opsin survey | Unpublished (Institut de Biologia Evolutiva) |
| *Papio anubis* | Panubis1.0 | GCF_008728515.1 | Chromosome; ONT + 10X + Hi-C | Opsin survey | Batra et al. 2020 |
| *Papio anubis* | Panu_3.0 | GCF_000264685.3 | Chromosome; short-read | Opsin survey | Rogers et al. 2019 |
| *Nasalis larvatus* | Charlie1.0 | GCA_000772465.1 | Chromosome; 454 + Illumina | Opsin survey | Unpublished (Proboscis Monkey Functional Genome Consortium) |
| *Aotus nancymaae* | 86718_ANA_hifiasm-v0.15.2.pri | GCF_030222135.1 | Contig; PacBio HiFi | Opsin survey | Mao et al. 2024 |
| *Pithecia pithecia* | ASM2377967v1 | GCA_023779675.1 | Contig; ONT | Opsin survey | Shao et al. 2023 |
| *Cebus imitator* | Cebus_imitator-1.0 | GCF_001604975.1 | Scaffold; Illumina | Opsin survey | Orkin et al. 2021 |

**Table S8. Branch-length expectation for recurrence.**

Recurrence between two assemblies (rule A) relative to the expectation if all calls were true fixed differences: $1 - T_{ab}/T_{stem}$ from TimeTree ages, or for losses the pairwise substitution sharing. For *Alouatta*, synonymous differences are shared at 83%, which gives an expected loss sharing of 82% (81% from amino acid sharing, as in the table; observed 25%). Near-complete assemblies give observed/expected close to 1 (macaque T2Ts 1.01, dog ROS_Cfam_2.0 0.94, siamang T2T 0.85; per-assembly values in Dataset S3). For *Macaca*, observed sharing pools all pairs of the seven assemblies (21%), whereas the main text and Fig. 5C average over five-assembly subsets (22%).

| Clade | Crown/stem age | Substitutions shared (obs) | Substitutions expected (TimeTree) | Losses shared (obs) | Losses expected | Losses obs/exp | Losses obs/exp (TimeTree) |
| --- | --- | --- | --- | --- | --- | --- | --- |
| *Alouatta* | 0.3 | 81% | 75% | 25% | 81% | 0.31 | 0.33 |
| *Macaca* | 0.56 | 54% | 55% | 21% | 51% | 0.42 | 0.41 |
| *Hylobatidae* | 0.44 | 68% | 59% | 35% | 67% | 0.52 | 0.58 |
| *Myotis* | 0.45 | 69% | 62% | 56% | 69% | 0.82 | 0.91 |
| *Canina* | 0.42 | 75% | 62% | 60% | 75% | 0.81 | 0.99 |

#### Table S9. Verified gene losses on the *Alouatta* stem.

Of 77 losses shared by all five panel assemblies, 25 have the same gene-disrupting mutation in the middle of the coding sequence. That mutation is also present in the second *A. discolor* assembly (NG1520), or that assembly lacks an intact copy, and it is absent from both *Ateles* outgroups. Of these 25, 19 are also derived in *A. palliata* reads. The 11 listed are also called lost or uncertain by TOGA2 in *A. macconnelli* (L, lost; UL, uncertain loss) and are not contradicted by *A. puruensis* reads. The full list with tiers is in Dataset S3.

| Gene | Shared inactivating mutation (codon, of protein length in codons) | Whole-gene deletion | A. palliata | A. puruensis reads | TOGA2 (A. macconnelli) |
| --- | --- | --- | --- | --- | --- |
| ASIP | whole-gene deletion | yes | derived | n/a (deletion) | L |
| B4GALNT2 | Premature stop at codon 89; frameshift at codon 184 (of 506) | no | derived | supported | UL |
| C16orf86 | Frameshift at codon 208 (of 317) | no | derived | supported | UL |
| CASP10 | Frameshift at codon 205 (of 522) | no | derived | supported | L |
| CES5A | Frameshift at codon 153; premature stop at codon 423; premature stop at codon 435 (of 575) | no | derived | supported | UL |
| CFAP107 | Frameshift at codon 160 (of 194) | no | derived | supported | L |
| PAPLN | Premature stop at codon 872 (of 1278) | no | derived | supported | UL |
| RFX8 | Premature stop at codon 148; premature stop at codon 327 (of 473) | no | derived | supported | L |
| SMIM27 | Frameshift at codon 46 (of 55) | no | derived | supported | UL |
| SPINT4 | Frameshift at codon 50 (of 99) | no | derived | supported | UL |
| XAF1 | Premature stop at codon 84 (of 301) | no | derived | supported | UL |

#### Table S10. Samples used in this study

Summary by species, lineage and data source of every sample analyzed (183 rows: one row per sequenced sample). Sources: six in-house long-read assemblies (ONT + PacBio HiFi; BioProject PRJNA1404690), 88 in-house short-read genomes (Illumina; PRJNA1459536), 36 *Alouatta* genomes from the Primate Genome Diversity Project (Kuderna et al. 2023; PRJEB59576; 35 analyzed, ERS12091834 excluded (probable human-DNA contamination)), 51 genomes from Batista et al. 2026 (PRJEB104390; opsin and amplification screens only), *A. palliata* SRR9987985 (Zoonomia) and the *A. macconnelli* assembly of Liu et al. 2026 (GWHJJGU00000000.1). Lineage is the genetic cluster from the amplification screen or the population label in the joint VCF. Sex counts use reported sex where recorded, otherwise sex inferred from X:autosome read depth. Samples per analysis. Variant calls: 127 genotyped jointly (88 in-house, 36 from PRJEB59576 and three *A. pigra* not analyzed further); 103 retained after removing relatives, duplicate samples, one probably contaminated sample, the *A. palliata* outgroup and the *A. pigra* genomes. Gene trees: 101 of these, plus the six in-house assemblies and three outgroup assemblies. Population D statistics: 80 (*A. caraya* 13, *A. discolor* 13, *A. guariba* 28, seniculus group 26). Depth of duplicated segments: 98. Amplification screen: 166 screened, of which 62 red howlers (16 southern, 35 northern and 11 *A. macconnelli*) were compared. Opsin screen: 174 screened, 151 analyzed. Where an animal was sequenced twice, the higher-depth copy was kept in the variant calls and the in-house copy in the opsin screen. Eighteen in-house *A. seniculus* samples duplicate public genomes of the same individuals (nine in PRJEB59576, nine in PRJEB104390) and are counted in both sources here. **The full per-sample table (sample IDs, sex, locality, source institution, permits, accessions, depth, analyses used in, and flags) is Dataset S4.** Sample 2397 (*A. puruensis*) is registered at NCBI as *A. seniculus*.

| Species | Lineage / cluster | Source | n | Male | Female |
|---|---|---|---|---|---|
| *A. belzebul* | A. belzebul complex | PGDP (PRJEB59576) | 2 | 0 | 2 |
| *A. belzebul* | A. belzebul complex | Batista et al. 2026 (PRJEB104390) | 4 | 2 | 2 |
| *A. belzebul* | not assigned | PGDP (PRJEB59576) | 1 | 0 | 1 |
| *A. caraya* | A. caraya | In-house long-read | 1 | 1 | 0 |
| *A. caraya* | A. caraya | In-house short-read | 12 | 7 | 5 |
| *A. caraya* | A. caraya | PGDP (PRJEB59576) | 2 | 2 | 0 |
| *A. caraya* | A. caraya | Batista et al. 2026 (PRJEB104390) | 1 | 0 | 1 |
| *A. discolor* | A. belzebul complex | In-house long-read | 2 | 1 | 1 |
| *A. discolor* | A. belzebul complex | In-house short-read | 15 | 6 | 9 |
| *A. discolor* | A. belzebul complex | PGDP (PRJEB59576) | 2 | 1 | 1 |
| *A. discolor* | A. belzebul complex | Batista et al. 2026 (PRJEB104390) | 4 | 2 | 2 |
| *A. guariba* | guariba C (A. g. clamitans cluster) | In-house short-read | 16 | 10 | 6 |
| *A. guariba* | guariba C_PEFI (São Paulo PEFI cluster) | In-house short-read | 12 | 8 | 4 |
| *A. guariba* | guariba N (northern cluster) | In-house short-read | 12 | 9 | 3 |
| *A. guariba* | not assigned | In-house long-read | 1 | 1 | 0 |
| *A. guariba* | not assigned | In-house short-read | 3 | 2 | 1 |
| *A. guariba* | not assigned | Batista et al. 2026 (PRJEB104390) | 1 | 0 | 1 |
| *A. juara* | Northern seniculus group | PGDP (PRJEB59576) | 2 | 1 | 1 |
| *A. juara* | Northern seniculus group | Batista et al. 2026 (PRJEB104390) | 2 | 2 | 0 |
| *A. macconnelli* | A. macconnelli | Liu et al. 2026 | 1 | 1 | 0 |
| *A. macconnelli* | A. macconnelli | PGDP (PRJEB59576) | 5 | 2 | 3 |
| *A. macconnelli* | A. macconnelli | Batista et al. 2026 (PRJEB104390) | 8 | 1 | 7 |
| *A. palliata* | A. palliata (Central America) | PGDP (PRJEB59576) | 1 | 0 | 1 |

| Species | Lineage / cluster | Source | n | Male | Female |
|---|---|---|---|---|---|
| *A. palliata* | A. palliata (Central America) | Zoonomia | 1 | 0 | 1 |
| *A. puruensis* | Northern seniculus group | PGDP (PRJEB59576) | 2 | 2 | 0 |
| *A. puruensis* | Northern seniculus group | Batista et al. 2026 (PRJEB104390) | 4 | 3 | 1 |
| *A. puruensis* | Southern red howler | PGDP (PRJEB59576) | 2 | 1 | 1 |
| *A. puruensis* | Southern red howler | Batista et al. 2026 (PRJEB104390) | 1 | 0 | 1 |
| *A. puruensis* | Southern red howler (amplification reference) | In-house long-read | 1 | 1 | 0 |
| *A. puruensis* | not assigned | PGDP (PRJEB59576) | 2 | 1 | 1 |
| *A. sara* | Southern red howler | Batista et al. 2026 (PRJEB104390) | 4 | 1 | 3 |
| *A. seniculus* | Northern seniculus group | In-house short-read | 18 | 12 | 6 |
| *A. seniculus* | Northern seniculus group | PGDP (PRJEB59576) | 15 | 8 | 7 |
| *A. seniculus* | Northern seniculus group | Batista et al. 2026 (PRJEB104390) | 10 | 6 | 4 |
| *A. seniculus* | Southern red howler | Batista et al. 2026 (PRJEB104390) | 9 | 6 | 3 |
| *A. seniculus* | not assigned | Batista et al. 2026 (PRJEB104390) | 3 | 1 | 2 |
| *A. ululata* | A. belzebul complex | In-house long-read | 1 | 1 | 0 |
| Total | | | 183 | 102 | 81 |

### Dataset Legends

**Dataset S1.** Evidence for each interchromosomal association in each assembly (alignment blocks, junction intervals, read support, painting).

**Dataset S2.** Opsin array copy-number calls for each sample (sex, units with 95% CI, junction reads, L:M reads, copy-specific variants).

**Dataset S3.** Single-genome gene-loss, expansion and substitution recurrence for the five clades (k2_survival averages the per-pair fractions, so it is higher than the ratio of means shown in Fig. 5C), and the losses shared by all five howler assemblies with their verification tiers.

**Dataset S4. Per-sample table for Table S10: sample ID, sex, locality, source institution, permits, accessions, sequencing depth, analyses in which each sample was used, and flags.**

### SI References


Armstrong EE, Bissell KL, Fatima HS, Heikkinen MA, Jessup A, Junaid MO, Lee DH, Lieb EC, Liem JT, Martin EM et al. (2024) Chromosome-level assembly of the gray fox (Urocyon cinereoargenteus) confirms the basal loss of PRDM9 in Canidae. G3: Genes, Genomes, Genetics 14:jkae034. doi:10.1093/g3journal/jkae034

Astashyn A, Tvedte ES, Sweeney D, Sapojnikov V, Bouk N, Joukov V, Mozes E, Strope PK, Sylla PM, Wagner L et al. (2024) Rapid and sensitive detection of genome contamination at scale with FCS-GX. Genome Biology 25:60. doi:10.1186/s13059-024-03198-7

Batra SS, Levy-Sakin M, Robinson J, Guillory J, Durinck S, Vilgalys TP, Kwok PY, Cox LA, Seshagiri S, Song YS et al. (2020) Accurate assembly of the olive baboon (Papio anubis) genome using long-read and Hi-C data. GigaScience 9:giaa134. doi:10.1093/gigascience/giaa134

Capella-Gutiérrez S, Silla-Martínez JM, Gabaldón T (2009) trimAl: a tool for automated alignment trimming in large-scale phylogenetic analyses. Bioinformatics 25:1972-1973. doi:10.1093/bioinformatics/btp348

Chen Y, Zhang Y, Wang AY, Gao M, Chong Z (2021) Accurate long-read de novo assembly evaluation with Inspector. Genome Biology 22:312. doi:10.1186/s13059-021-02527-4

Cheng H, Concepcion GT, Feng X, Zhang H, Li H (2021) Haplotype-resolved de novo assembly using phased assembly graphs with hifiasm. Nature Methods 18:170-175. doi:10.1038/s41592-020-01056-5

Chiou KL, Janiak MC, Schneider-Crease IA, Sen S, Ayele F, Chuma IS, Knauf S, Lemma A, Signore AV, D’Ippolito AM et al. (2022) Genomic signatures of high-altitude adaptation and chromosomal polymorphism in geladas. Nature Ecology & Evolution 6:630-643. doi:10.1038/s41559-022-01703-4

Chiu KP, Stuart L, Ooi HS, Yu J, Smith DG, Pei KJC (2023) Genome sequencing and application of Taiwanese macaque Macaca cyclopis. Scientific Reports 13:11545. doi:10.1038/s41598-023-38402-4

Danecek P, Bonfield JK, Liddle J, Marshall J, Ohan V, Pollard MO, Whitwham A, Keane T, McCarthy SA, Davies RM et al. (2021) Twelve years of SAMtools and BCFtools. GigaScience 10:giab008. doi:10.1093/gigascience/giab008

Dudchenko O, Batra SS, Omer AD, Nyquist SK, Hoeger M, Durand NC, Shamim MS, Machol I, Lander ES, Aiden AP et al. (2017) De novo assembly of the Aedes aegypti genome using Hi-C yields chromosome-length scaffolds. Science 356:92-95. doi:10.1126/science.aal3327

Eddy SR (2011) Accelerated profile HMM searches. PLoS Computational Biology 7:e1002195. doi:10.1371/journal.pcbi.1002195

Escalona M, VanCampen J, Maurer NW, Haukness M, Okhovat M, Harris RS, Watwood A, Hartley GA, O’Neill RJ, Medvedev P et al. (2023) Whole-genome sequence and assembly of the Javan gibbon (Hylobates moloch). Journal of Heredity 114:35-43. doi:10.1093/jhered/esac043

Guan D, McCarthy SA, Wood J, Howe K, Wang Y, Durbin R (2020) Identifying and removing haplotypic duplication in primary genome assemblies. Bioinformatics 36:2896-2898. doi:10.1093/bioinformatics/btaa025

Hartley GA, Okhovat M, Hoyt SJ, Fuller E, Pauloski N, Alexandre N, Alexandrov I, Drennan R, Dubocanin D, Gilbert DM et al. (2025) Centromeric transposable elements and epigenetic status drive karyotypic variation in the eastern hoolock gibbon. Cell Genomics 5:100808. doi:10.1016/j.xgen.2025.100808

Hoeppner MP, Lundquist A, Pirun M, Meadows JRS, Zamani N, Johnson J, Sundström G, Cook A, FitzGerald MG, Swofford R et al. (2014) An improved canine genome and a comprehensive catalogue of coding genes and non-coding transcripts. PLoS ONE 9:e91172. doi:10.1371/journal.pone.0091172

Hua R, Ma YS, Yang L, Hao JJ, Hua QY, Shi LY, Yao XQ, Zhi HY, Liu Z (2024) Experimental evidence for cancer resistance in a bat species. Nature Communications 15:1401. doi:10.1038/s41467-024-45767-1

Jagannathan V, Hitte C, Kidd JM, Masterson P, Murphy TD, Emery S, Davis B, Buckley RM, Liu YH, Zhang XQ et al. (2021) Dog10K_Boxer_Tasha_1.0: a long-read assembly of the dog reference genome. Genes 12:847. doi:10.3390/genes12060847

Katoh K, Standley DM (2013) MAFFT multiple sequence alignment software version 7: improvements in performance and usability. Molecular Biology and Evolution 30:772-780. doi:10.1093/molbev/mst010

Kliver S, Kovacic I, Mak S, Sinding MHS, Stagegaard J, Petersen B, Nesme J, Gilbert MTP (2025) A chromosome phased diploid genome assembly of African hunting dog (Lycaon pictus). Journal of Heredity 116:78-87. doi:10.1093/jhered/esae052

Kronenberg ZN, Fiddes IT, Gordon D, Murali S, Cantsilieris S, Meyerson OS, Underwood JG, Nelson BJ, Chaisson MJP, Dougherty ML et al. (2018) High-resolution comparative analysis of great ape genomes. Science 360:eaar6343. doi:10.1126/science.aar6343

Li H (2013) Aligning sequence reads, clone sequences and assembly contigs with BWA-MEM. arXiv:1303.3997

Lindblad-Toh K, Wade CM, Mikkelsen TS, Karlsson EK, Jaffe DB, Kamal M, Clamp M, Chang JL, Kulbokas EJ, Zody MC et al. (2005) Genome sequence, comparative analysis and haplotype structure of the domestic dog. Nature 438:803-819. doi:10.1038/nature04338

Liu Z, Zhang L, Yan Z, Ren Z, Han F, Tan X, Xiang Z, Dong F, Yang Z, Liu G et al. (2020) Genomic mechanisms of physiological and morphological adaptations of limestone langurs to karst habitats. Molecular Biology and Evolution 37:952-968. doi:10.1093/molbev/msz301

Luo Z, Jiang L, Xu J, Wang J, Nie W, Ning Z, Yang F (2024) Haplotype-phased genome assemblies and annotation of the northern white-cheeked gibbon (Nomascus leucogenys). Scientific Data 11:1279. doi:10.1038/s41597-024-04073-7

Makunin AI, Romanenko SA, Beklemisheva VR, Perelman PL, Druzhkova AS, Petrova KO, Prokopov DY, Chernyaeva EN, Johnson JL, Kukekova AV et al. (2018) Sequencing of supernumerary chromosomes of red fox and raccoon dog confirms a non-random gene acquisition by B chromosomes. Genes 9:405. doi:10.3390/genes9080405

Manichaikul A, Mychaleckyj JC, Rich SS, Daly K, Sale M, Chen WM (2010) Robust relationship inference in genome-wide association studies. Bioinformatics 26:2867-2873. doi:10.1093/bioinformatics/btq559

Manni M, Berkeley MR, Seppey M, Simão FA, Zdobnov EM (2021) BUSCO update: novel and streamlined workflows along with broader and deeper phylogenetic coverage for scoring of eukaryotic, prokaryotic, and viral genomes. Molecular Biology and Evolution 38:4647-4654. doi:10.1093/molbev/msab199

Ménage M, Duménil G, Pieri M, Vernes SC, Teeling EC, Mai M (2026) The genome sequence of Natterer’s bat, Myotis nattereri (Kuhl, 1817) (Chiroptera: Vespertilionidae). Wellcome Open Research 11:466. doi:10.12688/wellcomeopenres.27171.1

Nursyifa C, Brüniche-Olsen A, Garcia-Erill G, Heller R, Albrechtsen A (2022) Joint identification of sex and sex-linked scaffolds in non-model organisms using low depth sequencing data. Molecular Ecology Resources 22:458-467. doi:10.1111/1755-0998.13491

Orkin JD, Montague MJ, Tejada-Martinez D, de Manuel M, del Campo J, Cheves Hernandez S, Di Fiore A, Fontsere C, Hodgson JA, Janiak MC et al. (2021) The genomics of ecological flexibility, large brains, and long lives in capuchin monkeys revealed with fecalFACS. Proceedings of the National Academy of Sciences 118:e2010632118. doi:10.1073/pnas.2010632118

Poplin R, Chang PC, Alexander D, Schwartz S, Colthurst T, Ku A, Newburger D, Dijamco J, Nguyen N, Afshar PT et al. (2018) A universal SNP and small-indel variant caller using deep neural networks. Nature Biotechnology 36:983-987. doi:10.1038/nbt.4235

Porsborg PS, Charmouh AP, Singh VK, Winge SB, Hvilsom C, Oroperv C, Hansen LT, Berner JA, Pelizzola M, Laurentino S et al. (2025) Long-read sequencing of primate testis and human sperm allows identification of recombination events in individuals. Nature Communications 16:10337. doi:10.1038/s41467-025-65248-3

Qi XG, Wu J, Zhao L, Wang L, Guang X, Garber PA, Opie C, Yuan Y, Diao R, Li G et al. (2023) Adaptations to a cold climate promoted social evolution in Asian colobine primates. Science 380:eabl8621. doi:10.1126/science.abl8621

Ranwez V, Douzery EJP, Cambon C, Chantret N, Delsuc F (2018) MACSE v2: toolkit for the alignment of coding sequences accounting for frameshifts and stop codons. Molecular Biology and Evolution 35:2582-2584. doi:10.1093/molbev/msy159

Rhie A, Walenz BP, Koren S, Phillippy AM (2020) Merqury: reference-free quality, completeness, and phasing assessment for genome assemblies. Genome Biology 21:245. doi:10.1186/s13059-020-02134-9

Rogers J, Raveendran M, Harris RA, Mailund T, Leppälä K, Athanasiadis G, Schierup MH, Cheng J, Munch K, Walker JA et al. (2019) The comparative genomics and complex population history of Papio baboons. Science Advances 5:eaau6947. doi:10.1126/sciadv.aau6947

Sayyari E, Mirarab S (2018) Testing for polytomies in phylogenetic species trees using quartet frequencies. Genes 9:132. doi:10.3390/genes9030132

Schneider VA, Graves-Lindsay T, Howe K, Bouk N, Chen HC, Kitts PA, Murphy TD, Pruitt KD, Thibaud-Nissen F, Albracht D et al. (2017) Evaluation of GRCh38 and de novo haploid genome assemblies demonstrates the enduring quality of the reference assembly. Genome Research 27:849-864. doi:10.1101/gr.213611.116

Simons ND, Eick GN, Ruiz-Lopez MJ, Hyeroba D, Omeja PA, Weny G, Zheng H, Shankar A, Frost SDW, Jones JH et al. (2019) Genome-wide patterns of gene expression in a wild primate indicate species-specific mechanisms associated with tolerance to natural simian immunodeficiency virus infection. Genome Biology and Evolution 11:1630-1643. doi:10.1093/gbe/evz099

Tegenfeldt F, Kuznetsov D, Manni M, Berkeley M, Zdobnov EM, Kriventseva EV (2025) OrthoDB and BUSCO update: annotation of orthologs with wider sampling of genomes. Nucleic Acids Research 53:D516-D522. doi:10.1093/nar/gkae987

Vazquez JM, Lauterbur ME, Mottaghinia S, Gaucherand L, Maesen S, Singer M, Villa S, Bucci M, Fraser D, Gray-Sandoval G et al. (2026) Insights into longevity and virus-driven adaptation from Myotis bat genomes. Nature 658:153-162. doi:10.1038/s41586-026-10932-7

Wang L, Wu J, Liu X, Di D, Liang Y, Feng Y, Zhang S, Li B, Qi XG (2019) A high-quality genome assembly for the endangered golden snub-nosed monkey (Rhinopithecus roxellana). GigaScience 8:giz098. doi:10.1093/gigascience/giz098

Warren WC, Harris RA, Haukness M, Fiddes IT, Murali SC, Fernandes J, Dishuck PC, Storer JM, Raveendran M, Hillier LW et al. (2020) Sequence diversity analyses of an improved rhesus macaque genome enhance its biomedical utility. Science 370:eabc6617. doi:10.1126/science.abc6617

Winter S, Meißner R, Prost S, Greve C, Gerheim C, Arakelyan M, Aghayan SA, Ghazaryan A, Hatlauf J, Burger PA (2026) A pseudochromosomal reference genome of the golden jackal, Canis aureus. Journal of Heredity 117:901-907. doi:10.1093/jhered/esag021

Wu JW, Zhang R, Qin YL, Wang L, Han MB, Zhao ZF, Jing P, Sun HL, Wang S, Huang N et al. (2022) First reference genome assembly of the Indochinese silvered langur (Trachypithecus germaini). Zoological Research 43:604-607. doi:10.24272/j.issn.2095-8137.2022.4.dwxyj202204012

Wu X, Liu G, Wang X, Shang Y, Xia T, Wei Q, Sha W, Gao Y, Li Y, Zhang H (2026) A chromosome-level genome assembly and annotation of dhole (Cuon alpinus). Scientific Data. doi:10.1038/s41597-026-08486-4

Yang C, Zhou Y, Marcus S, Formenti G, Bergeron LA, Song Z, Bi X, Bergman J, Rousselle MMC, Zhou C et al. (2021) Evolutionary and biomedical insights from a marmoset diploid genome assembly. Nature 594:227-233. doi:10.1038/s41586-021-03535-x

Yang Z (2007) PAML 4: phylogenetic analysis by maximum likelihood. Molecular Biology and Evolution 24:1586-1591. doi:10.1093/molbev/msm088

Yu G, Smith DK, Zhu H, Guan Y, Lam TT (2017) ggtree: an R package for visualization and annotation of phylogenetic trees with their covariates and other associated data. Methods in Ecology and Evolution 8:28-36. doi:10.1111/2041-210x.12628

Zhang C, Rabiee M, Sayyari E, Mirarab S (2018) ASTRAL-III: polynomial time species tree reconstruction from partially resolved gene trees. BMC Bioinformatics 19:153. doi:10.1186/s12859-018-2129-y

Zhang RS, Zhou C, Jin XL, Liu KH, Fan ZX, Xing JC, Li J (2022) Chromosome-level genome assembly of Tibetan macaque (Macaca thibetana) and species-specific structural variations. Zoological Research 43:880-885. doi:10.24272/j.issn.2095-8137.2022.149

Zhang S, Xu N, Fu L, Yang X, Ma K, Li Y, Yang Z, Li Z, Feng Y, Jiang X et al. (2025) Integrated analysis of the complete sequence of a macaque genome. Nature 640:714-721. doi:10.1038/s41586-025-08596-w

Zhang S, Xu N, Lu Y, Nie Y, Li Z, de Gennaro L, La Torraca A, Fu L, Zhang Z, Chen J et al. (2026) Complex subtelomeric architectures in a complete rhesus macaque reference genome. Cell 189:4909-4921.e15. doi:10.1016/j.cell.2026.02.018

Zhou Y, Zhan X, Jin J, Zhou L, Bergman J, Li X, Rousselle MMC, Belles MR, Zhao L, Fang M et al. (2023) Eighty million years of rapid evolution of the primate Y chromosome. Nature Ecology & Evolution 7:1114-1130. doi:10.1038/s41559-022-01974-x
